# Hidden receptor family OLFX redefines our understanding of olfaction in sharks, rays and chimaeras

**DOI:** 10.64898/2026.12.24.776591

**Authors:** Louk W.G. Seton, Elio Escamilla-Vega, Andrea P. Murillo-Rincón, Markéta Kaucká

## Abstract

Vertebrate olfaction relies primarily on four ancient families of G protein-coupled receptors. Cartilaginous fishes possess exceptionally small repertoires of these receptors despite their elaborate olfactory organs. Here, we identify a previously overlooked olfactory receptor family, OLFX, that underwent an extraordinary radiation following the divergence of cartilaginous and bony vertebrates. Phylogenetic and syntenic analyses trace its origin to the co-option of an ancestral GPR210D-like receptor, followed by extensive tandem duplication and diversification of the ligand-binding pocket. Across 66 reference genomes, we identified 115,078 intact OLFX genes, distributed across 35 phylogenetically defined subfamilies. OLFX dominates olfactory receptor expression in sharks. Single-cell transcriptomics of the developing catshark localised OLFX expression to microvillous olfactory sensory neurons, revealing a pattern of receptor choice mirroring that of mammalian odorant receptors. The discovery of OLFX resolves the apparent olfactory paradox of cartilaginous fishes and reveals how independent evolutionary trajectories have given rise to remarkably similar principles of olfactory organisation.

## Introduction

Sharks are described as having an almost mythical sense of smell in popular culture, and early comparative studies famously characterized them as “swimming noses” (Yopak et al., 2015). Cartilaginous fishes (sharks, rays and chimaeras) are noted for their large olfactory organs (Yopak et al., 2015; Aicardi et al., 2026), and amino-acid sensing comparable to that of bony fishes (Tricas et al., 2009; Meredith & Kajiura, 2010). Yet their genomes present an apparent olfactory paradox. Despite their elaborate olfactory anatomy, cartilaginous fish genomes contain some of the smallest known repertoires of the four canonical vertebrate olfactory receptor families among jawed vertebrates (Sharma et al., 2019; Syed et al., 2023; Policarpo et al., 2024). This was exemplified in a recent study which found that the small-spotted catshark (*Scyliorhinus canicula*) possesses ∼400 olfactory glomeruli per bulb, despite possessing only 49 known canonical olfactory receptors (Discepoli et al., 2026).

Across jawed vertebrates olfactory sensing relies primarily on four multigene families of G protein-coupled receptors (GPCRs): odorant receptors (ORs), trace amine-associated receptors (TAARs), vomeronasal type 1 (V1R/ORA) and type 2 (V2R/OlfC) receptors (Buck & Axel, 1991; Mombaerts, 2004; Policarpo et al., 2024). These receptor families have undergone repeated lineage-specific expansions, often through extensive tandem duplication (Nei et al., 2008; Policarpo et al., 2024). Their expression is generally restricted to olfactory sensory neurons (Mombaerts, 2004; Monahan & Lomvardas, 2015) and they have a highly conserved transmembrane scaffold combined with hypervariable ligand-recognition domains (Pilpel & Lancet, 1999; Billesbølle et al., 2023). ORs and V1R/ORA were present as olfactory receptors in the common ancestor of vertebrates (Grus & Zhang, 2009; Niimura, 2009). Novel olfactory receptor families have been shown to arise through co-option of non-olfactory GPCRs, exemplified by the HTR4 brain aminergic receptor, which was independently co-opted into olfactory TARL in lampreys and TAARs in gnathostomes, where in bony vertebrates they subsequently underwent massive tandem duplication, expanding into a major canonical olfactory receptor family (Liberles & Buck, 2006; Hussain et al., 2009; Guo et al., 2022).

Here we identify a similar co-option and radiation in cartilaginous fish, which we term OLFX (**olf**actory parado**x**), a massive pan-chondrichthyan olfactory receptor family hiding in plain sight. We describe intact OLFX genes as comprising up to 20% of the protein-coding genome in some species of cartilaginous fish. Its relevance had thus far been missed due to many of its copies not being recovered by standard genomic annotation pipelines, which often rely on homology to mammalian/teleost reference proteomes and tend to struggle with large active tandem arrays (Vizueta et al., 2020). The minority of the copies which were annotated were mislabeled as “probable GPR139” instead. The much larger number of copies we recover instead shows a pattern strikingly similar to that of the expansion of canonical olfactory receptor families in bony vertebrates.

We propose that a newly identified locus, GPR210D, a member of an overlooked GPCR family, underwent massive expansion in cartilaginous fish. GPR210 is the non-mammalian sister lineage to GPR139 and GPR142, two previously described non-olfactory L-Trp and L-Phe sensors (Ísberg et al., 2014; Liu et al., 2015; Lin et al., 2016). GPR210 comprises four ancient single-copy loci, GPR210A and GPR210B which were previously described by Rinne et al. (2019), and two unnamed loci (proposed GPR210C and GPR210D) identified here. While this manuscript was in preparation, and following our independent identification of this receptor family and its putative olfactory function, a parallel automated investigation reported similar observations based on publicly available genomic and transcriptomic data (Yoon et al., 2026).

Across 98 chondrichthyan assemblies, we identify the full genomic scope of the OLFX expansion in cartilaginous fish, trace its stepwise co-option from GPR210D and dispersal into pan-vertebrate tandem repeat hotspots, and propose a cohesive and phylogenetically supported nomenclature framework. We performed single-cell RNA-seq across the embryonic development of the *Scyliorhinus canicula* head and combined its results with public multi-organ bulk RNA-seq across five shark species to demonstrate that OLFX expression is restricted to the olfactory organ, specifically in the *gng8*+/*trpc2b*+ microvillous sensory neurons. Finally, we map receptor sequence variability onto predicted 3D structures to show that sequence divergence concentrates in the ligand-binding pocket. We organize the receptors into ten physicochemical binding pocket profiles that are under different selection regimes and use multi-engine ligand co-folding to support hypotheses for polar marine metabolite recognition.

## Results

### A hidden pan-chondrichthyan two-exon GPCR expansion

Despite chondrichthyan fish having complex olfactory organs, previous targeted surveys of the four canonical vertebrate olfactory receptor families (OR, TAAR, V1R and V2R) recovered comparatively small repertoires in cartilaginous fish (Fig. 1a), presenting an apparent paradox. However, in a genome-wide catshark orthology screen, we identified a large, uncharacterized expansion of a two-exon class A GPCR (rhodopsin-like) annotated as “probable GPR139”, which we term here as OLFX. Class A GPCRs represent the majority of olfactory receptors in vertebrates (ref), making this a very likely candidate chondrichthyan receptor. OLFX proteins are characterized by a canonical class A receptor structure, comprising seven transmembrane helices (TM1–TM7) and an intracellular amphipathic helix 8 (H8). Unlike canonical vertebrate olfactory receptors, which are generally single-exon, OLFX receptors share a two-exon architecture: a short exon 1 (median 70 nt) encoding the N-terminus and the start of TM1, a median 1.96 kb intron splitting TM1 at a conserved phase-1 splice site, and a median 905 nt exon 2, encoding the latter half of TM1 through TM7 and H8 (Fig. 1b). An expanded survey of other cartilaginous fish genome annotations showed a consistent expansion of OLFX genes across all 28 annotated genomes (median = 171) (Fig. 1c). Because automated annotation pipelines struggle to recover duplicated multigene families (ref), we systematically scanned all 99 available chondrichthyan assemblies at the DNA level through a combination of tblastn and miniprot, identifying many more OLFX genes (Fig. S1a–c; Table S1). In the 66 non-fragmented chondrichthyan reference assemblies this scan identified a massive annotation gap, finding a median of 1,326 intact genes encoding OLFX and comprising 20% of all protein-coding genes in some species (Fig. S1d), many more than existing annotations indicated (Fig. 1c; Fig. S1a, b). Alongside intact copies of the OLFX receptor our scan found substantial pseudogenization (Fig. S1a, b, d), indicating high birth-and-death turnover of this receptor family (ref). This stands in stark contrast to the canonical vertebrate olfactory receptor families that show very few pseudogenes (ref).

**Figure 1.**
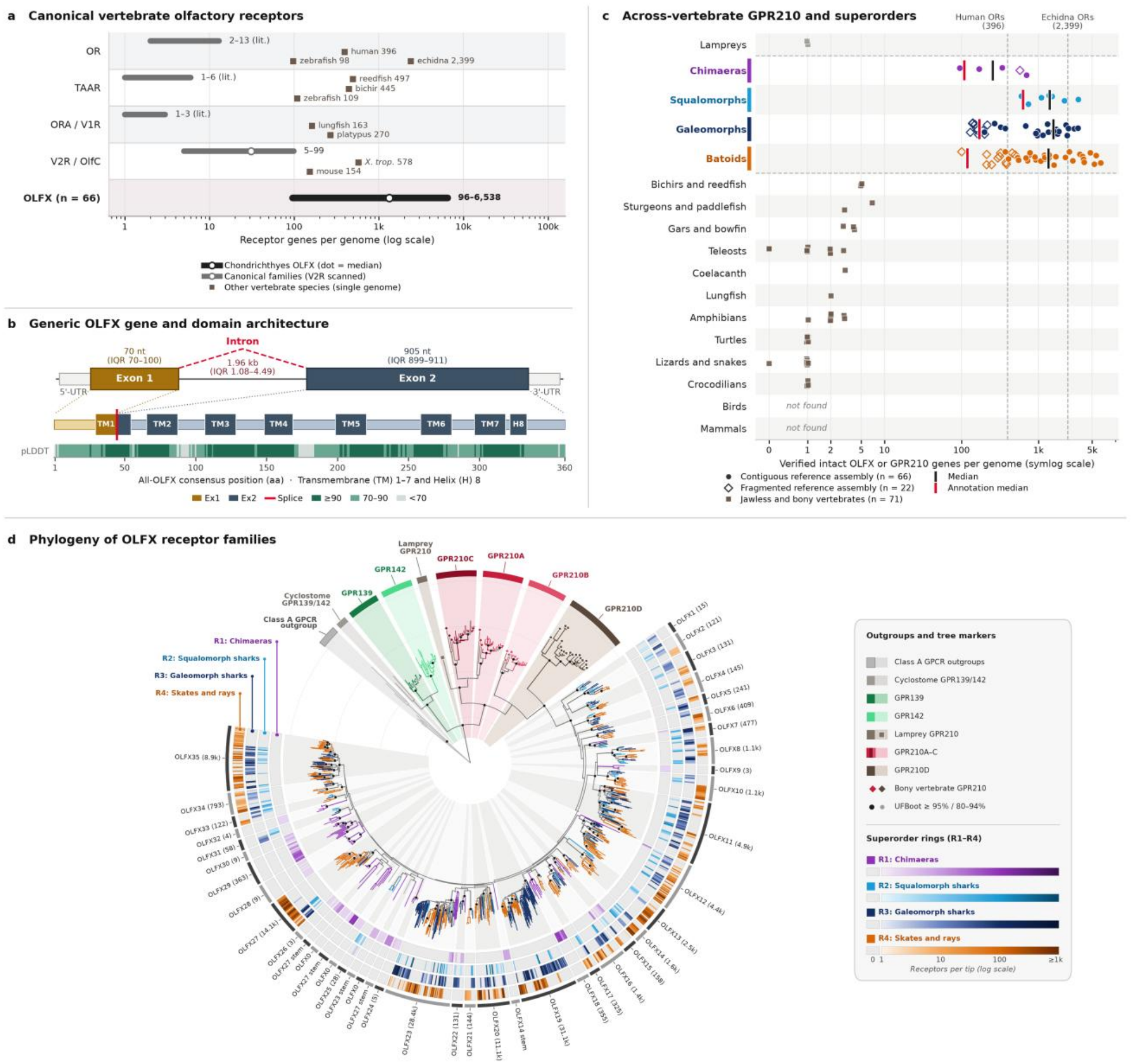
| Expansion, gene architecture and phylogeny of chondrichthyan OLFX receptors. a, Receptor gene counts per genome for the four canonical vertebrate olfactory receptor families (OR, TAAR, ORA/V1R and V2R/OlfC) compared with OLFX in cartilaginous fishes (log scale). Grey bars show chondrichthyan ranges from previous surveys (OR, TAAR and ORA/V1R) or our genome scan (V2R), the black bar shows intact OLFX counts across 66 non-fragmented chondrichthyan reference genomes (white dots indicate medians), and brown squares mark representative bony vertebrates. **b,** Consensus two-exon OLFX architecture showing median exon and intron lengths (with interquartile ranges, IQR), the phase-1 splice site within transmembrane helix 1 (TM1, red line), transmembrane topology (TM1–TM7 and helix H8), and per-residue ESMFold structural confidence (pLDDT). **c,** Intact OLFX counts across the four chondrichthyan superorders compared with GPR210 copy numbers across 71 jawless and bony vertebrates (brown squares, symlog scale). Filled circles denote contiguous reference assemblies (*n* = 66; black bars, medians), open diamonds denote fragmented assemblies (*n* = 22), and red bars indicate median counts in existing public annotations; dashed lines show human and echidna OR repertoire sizes. **d,** Maximum-likelihood phylogeny (745 representative tips, LG+C60+F+G4 PMSF) placing OLFX (OLFX1–OLFX35, with intact gene counts across the 66 reference genomes in parentheses; OLFX0, unassigned lineages) as the sister clade to GPR210D. Chondrichthyan branches and outer rings (R1–R4, intact receptors represented per tip) are coloured by superorder; black and grey node circles indicate UFBoot support of ≥95% and 80–94%.

Automated annotations label OLFX receptors as “probable GPR139”; GPR139 and its sister receptor GPR142 are single-copy aromatic amino-acid receptors (refs). Rinne et al. (2019) previously identified a non-mammalian group of receptors branching with GPR139/142, and named two subtypes GPR210A and GPR210B, which appeared to be closely related to OLFX. Using tblastn we scanned 71 jawless and bony vertebrate and the 98 chondrichthyan assemblies (Table S1), resolving two additional paralogs, GPR210C and GPR210D, conserved across gnathostomes. Cyclostomes were found to have a single pro-ortholog of GPR139/142 and lampreys a single copy of a GPR210 ortholog (Fig. 1d, 2a). To resolve how the chondrichthyan OLFX expansion relates to other GPCRs, we inferred a site-heterogeneous LG+C60+F+G4 PMSF maximum-likelihood phylogeny (Fig. 1d). Cartilaginous fishes retain single copies of GPR139, GPR142 and GPR210A–C, placed correctly with bony fishes, but lack GPR210D (Fig. 1c, d, 2a). Instead, OLFX forms a monophyletic radiation positioned as the direct sister clade to GPR210D (SH-aLRT = 99.5%, UFBoot = 100%), comprising 35 monophyletic subfamilies (OLFX1–OLFX35) ranging from 3 intact genes in chimaera-restricted clades (OLFX9), to 31,088 intact genes in OLFX19 across the 66 non-fragmented reference genomes (Fig. 1d; Fig. S2a). (I think this needs a little bit about how these families are spread, how many are in SLs, what that looks like and a supp figure to point to etc.) [Fig. S2a–c]

**Figure 2.**
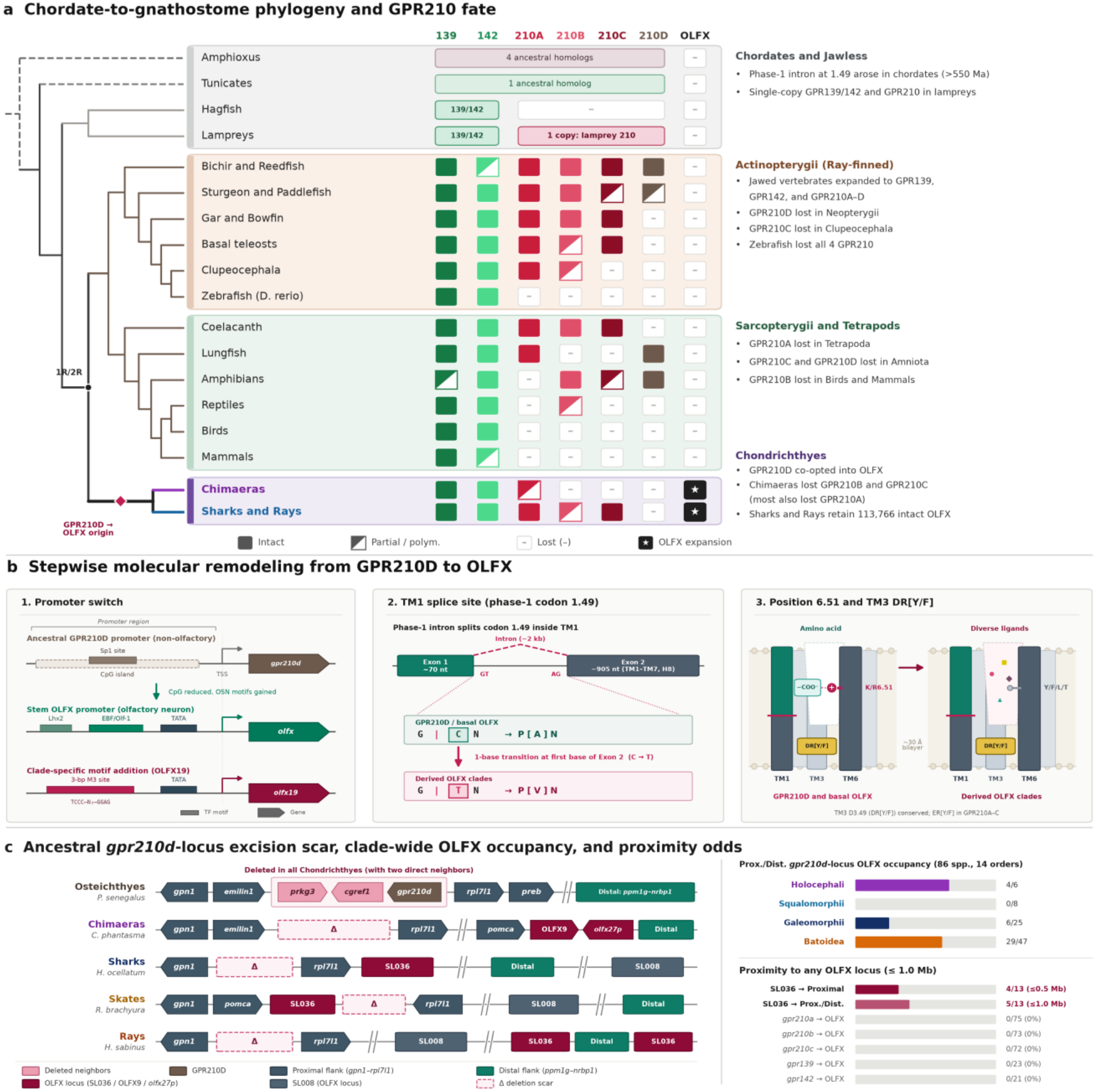
| Stepwise molecular co-option of ancestral GPR210D and syntenic origin of OLFX. a, Chordate-to- gnathostome cladogram showing retention and loss of GPR139, GPR142, GPR210A–D and OLFX. Filled squares indicate intact genes, half-filled squares indicate partial retention or polymorphism within a clade, dashes denote gene loss, and black stars mark the chondrichthyan OLFX expansion (1R/2R, early vertebrate whole-genome duplications; red diamond, GPR210D-to-OLFX transition). **b,** Stepwise molecular remodelling from GPR210D to OLFX: (1) switch from a CpG-island/Sp1 promoter in bony-fish *gpr210d* to a TATA-box promoter enriched for olfactory transcription factor motifs (Lhx2 and EBF/Olf-1), with clade-specific motif additions (M3, shown for OLFX19); (2) a single-base transition at the start of exon 2 shifting the phase-1 TM1 codon 1.49 splice site from P[A]N in GPR210D and basal OLFX to P[V]N in derived OLFX clades; and (3) replacement of the ancestral basic residue K/R6.51 above the conserved TM3 DR[Y/F] motif with diverse uncharged or aromatic side chains in derived clades. **c,** Left, comparative synteny of the *gpr210d* locus in *Polypterus senegalus* and representative cartilaginous fishes showing the pan-chondrichthyan micro-deletion (Δ) of *prkg3*, *cgref1* and *gpr210d* between *gpn1* and *rpl7l1*, alongside retained flanking OLFX loci (SL036, SL008, OLFX9 and *olfx27p*) and the distal *ppm1g*–*nrbp1* block. Right, proportion of species (86 species across 14 orders) carrying OLFX genes adjacent to the *gpr210d* deletion flanks by superorder (top), and chromosomal proximity (≤1.0 Mb) of SL036 to the *gpr210d* flanks across chromosome-level assemblies (*n* = 13) compared with *gpr210a–c*, *gpr13S* and *gpr142* control regions (bottom).

### OLFX arose through stepwise co-option and tandem duplication of ancestral GPR210D

In our phylogenetic reconstruction of OLFX evolution we identified three closely related receptor families: GPR142, GPR139 and orphan receptors GPR210A–D, with GPR210D being the direct sister group to OLFX (Fig. 1d, 2a), even after stripping all 70 ligand-pocket and activation-motif columns (Fig. S3a, b). Tracing these GPCRs to stem chordates identifies a single ancestral homolog; early gnathostome duplication produced single-copy GPR139, GPR142 and GPR210A–D paralogs (Fig. 2a). Bony fish gradually lost GPR210 copies independently in different lineages (lost entirely in amniotes). Cartilaginous fish retained single-copy GPR210A–C and appear to have co-opted GPR210D as their primary olfactory receptor in a stepwise fashion. Promoter switching likely came first: bony fish *gpr210d* genes carry a CpG-island/Sp1 promoter, whereas even basal OLFX genes switched to TATA-box promoters enriched with olfactory transcription factor motifs (Lhx2 and EBF), with major derived clades adding clade-specific promoter motifs (Fig. 2b; Fig. S4a–c). Basal OLFX clades contain a mosaic of ancestral GPR210D features: they retain its P[A]N phase-1 splice site and frequently retain K/R6.51 forming a rigid amino-acid clamp (Fig. 2b; Fig. S4d). Conversely, derived OLFX clades almost universally replace K/R6.51 with uncharged or aromatic amino acid residues and the largest expanded clades share a change in splice site to P[V]N (Fig. 2b; Fig. S4d).

No cartilaginous fish carries a copy of *gpr210d*. Assessing its syntenic region, we identified a pan-chondrichthyan micro-deletion of 3 genes: *gpr210d* and its immediate neighbors *prkg3* and *cgref1*. However, we find clear OLFX proximity to this syntenic block, something not found near any of the other GPR210 paralogs. Syntenic locus 36 (SL036) can be found directly adjacent to this micro-deletion in some species, and many sharks carry other small loci and OLFX families in this region (Fig. 2c; Fig. S5a– d), indicating that this likely represents the ancestral OLFX locus, after which the largest OLFX clades migrated to pan-gnathostome tandem array hotspots on the genome (Fig. S6a, b).

### A nomenclature framework based on phylogenetically anchored subfamilies

Rapid turnover in massive tandem arrays, such as observed here in OLFX, poses a very practical nomenclature challenge (ref). While across cartilaginous fishes our 35 receptor families (OLFX1–OLFX35) are broadly conserved, their active local duplication and gene conversion prevent the assignment of one-to-one orthologs and the amino-acid identity thresholds used for mammalian ORs (ref) fail to separate clades (Fig. S7a). To test whether our identified phylogenetic clades provide a stable naming foundation we compared the full (322-column) and ligand-pocket-masked (252-column) 745-tip trees alongside 139 perturbation trees which tested the stability by holding out on individual families, large tandem arrays and entire superorders (Fig. S3a–c). Across this analysis 596 of 627 reference tips retained identical clade placement (95.1%), all 35 families recovered their type-anchored core, and no subfamily was split when clades or arrays were added and removed. We froze these 35 clades and named them OLFX1 through OLFX35, starting with the most basal clade (Fig. 1d, 3a), using them as permanent subfamily identifiers.

Consequently, based on these clades we developed a reliable and future-proof nomenclature framework (OLFX v1.0; Fig. 3a). Within this framework individual genes follow existing chemoreceptor and multi-species conventions (refs). Genes carry a four-letter species-specific prefix (for example, scan for *Scyliorhinus canicula*), the OLFX*n* family root, and a receptor number assigned sequentially by genomic coordinates within each assembly: e.g. *scanOlfx23r10*, shortened within a single species to *olfx23r10* (with proteins formatted in non-italic type as scanOlfx23r10 or Olfx23r10). Pseudogenes carry a p suffix (*olfx23r11p*) and incomplete fragments an f suffix (*olfx23r12f*). Receptors which cannot be confidently assigned to a numbered subfamily are designated OLFX0. Every catalogued locus (367,279 across 98 genomes) receives a permanent accession (OLFXL00000001–OLFXL00367279; see methods).

**Figure 3.**
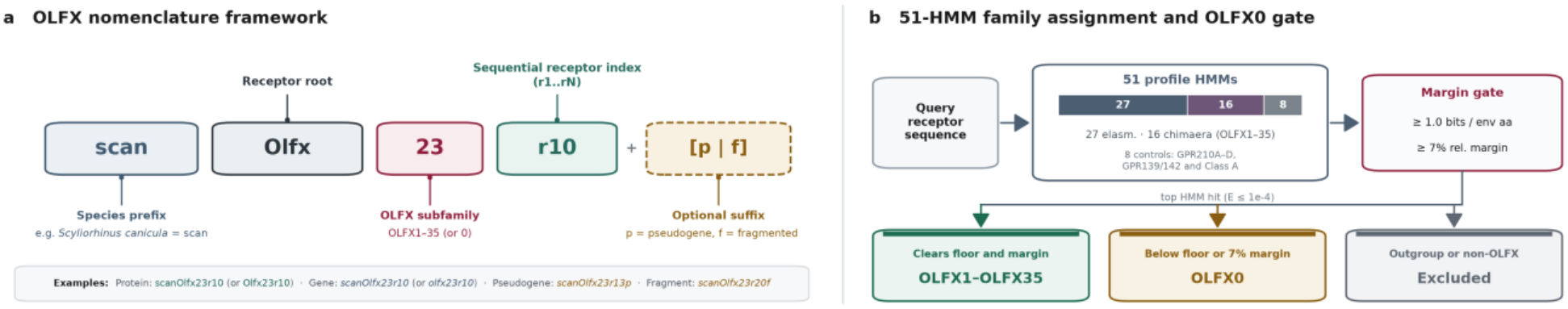
| The OLFX v1.0 nomenclature framework and 51-profile HMM assignment pipeline. a, Structure of OLFX gene and protein symbols, combining a four-letter lowercase species prefix (scan for *Scyliorhinus canicula*), the Olfx receptor root, the frozen subfamily number (OLFX1–OLFX35, or 0 for unassigned receptors), a sequential receptor index ordered by genomic coordinates (r1..rN), and an optional p (pseudogene) or f (incomplete fragment) suffix. Cross- species and single-species formatting examples are shown below for proteins (roman) and genes (italic). **b,** Classification workflow scoring query sequences against 51 profile hidden Markov models (27 elasmobranch and 16 chimaera OLFX1–OLFX35 profiles plus 8 GPR210A–D, GPR139/142 and class A GPCR outgroup controls). Queries whose top OLFX hit (*E* ≤ 10^−4^) passes both the bit-score density floor (≥1.0 bits per envelope residue) and a ≥7% relative bit-score margin over the runner-up subfamily are assigned to OLFX1–OLFX35; ambiguous OLFX sequences are assigned to OLFX0, and outgroup or non-OLFX hits are excluded.

Finally, to aid in the annotation of OLFX genes in newly sequenced genomes without the need for phylogenetic inference, we built a 51-profile hidden Markov model classifier, accounting for lineage-specific elasmobranch and chimaera profiles (99.9% label agreement across 121,362 assigned intact receptors and no false-positive OLFX calls across 69,102 tested vertebrate non-OLFX proteins; Fig. 3b; Fig. S7b, c). To avoid dilution by future assembly releases, we propose to freeze the initial subfamilies (OLFX1–OLFX35) and current locus symbols as permanent identifiers. Loci recovered in future assembly releases retain their existing name, while newly resolved copies should continue sequentially from the highest catalogued number in that species, rather than renaming and reordering existing names. Retired locus symbols should never be reused. Any newly discovered subfamilies should be assigned sequentially from OLFX36 onward, regardless of their phylogenetic position.

### Single-cell RNA-seq and multi-organ transcriptomics confirm OLFX expression is restricted to microvillous olfactory sensory neurons in chondrichthyans

Although the OLFX promoters contain a TATA box and olfactory sensory neuron (OSN) transcription factor motifs, these genomic features alone cannot establish whether OLFX genes are actively expressed in the chondrichthyan olfactory organ. Therefore, we quantified the expression of intact OLFX genes across 124 public organ transcriptomes spanning five shark species: *Stegostoma tigrinum*, *Chiloscyllium punctatum*, *Somniosus microcephalus*, *Scyliorhinus torazame*, and *Scyliorhinus canicula* (Table S2; see methods). Across every species OLFX expression was restricted to the olfactory epithelium, corresponding to a 47- to 444-fold enrichment compared to non-olfactory samples (Fig. 4a; Fig. S8c). This expression spanned across nearly all OLFX subfamilies present in a species, showing that olfactory expression is not limited to specific subfamilies (Fig. S8a). Even small subfamilies (1–5 intact copies per genome) were actively expressed across olfactory transcriptomes, with a per-copy median expression comparable to that of the largest clades (Fig. S8b). OLFX expression dominates over canonical vertebrate olfactory receptors in olfactory samples, accounting for 97–99% of all chemosensory receptor activity (Fig. 4b), highlighting that OLFX represents the primary chondrichthyan olfactory receptor. Across all samples, OLFX expression co-varied with microvillous olfactory neuron markers (*gng8*, *gnao1*, *trpc2b*), rather than ciliated olfactory neurons (*gnal*) (Fig. 4b). This is consistent with histological studies which showed that cartilaginous fish olfactory organs lack ciliated neurons and rely instead on microvillous neurons (refs).

**Figure 4.**
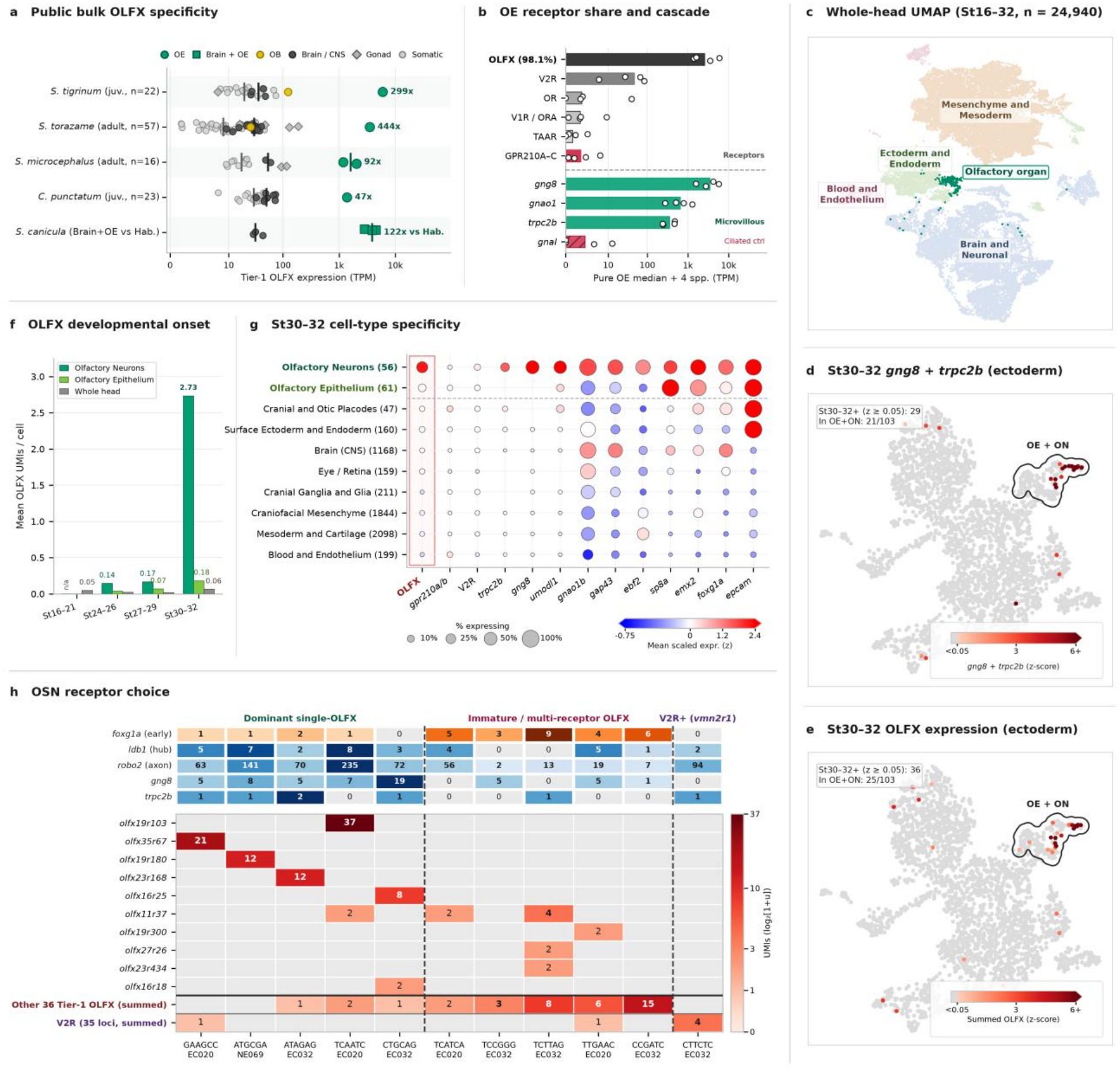
| Olfactory epithelium specificity and developmental single-cell maturation of OLFX expression. a, Summed intact OLFX expression (transcripts per million, TPM) across 124 public bulk RNA-seq libraries from five shark species (*Stegostoma tigrinum*, *Scyliorhinus torazame*, *Somniosus microcephalus*, *Chiloscyllium punctatum* and *Scyliorhinus canicula*). Points represent individual libraries coloured by tissue (OE, olfactory epithelium; OB, olfactory bulb; CNS, central nervous system), black vertical bars indicate non-olfactory medians, and values on the right show olfactory fold enrichment (versus habenula, Hab., in *S. canicula*). **b,** Cross-species median TPM across the four species with pure OE datasets (open circles, individual species medians) for OLFX, canonical olfactory receptor families and GPR210A–C (top), alongside microvillous (*gng8*, *gnao1* and *trpc2b*) and ciliated (*gnal*) transduction markers (bottom). **c,** Whole-head single-cell UMAP of developing *S. canicula* across Ballard stages St16–32 (*n* = 24,940 cells), highlighting the olfactory organ within the ectodermal compartment. **d, e,** St30–32 ectodermal UMAP coloured by scaled expression (*z*-score) of *gng8* + *trpc2b* (**d**) and summed intact OLFX transcripts (**e**); black outlines mark the olfactory epithelium and olfactory neuron (OE + ON) cluster. **f,** Mean OLFX UMIs per cell across developmental stages (St16–21 to St30–32) in olfactory neurons, olfactory epithelium and the whole head. **g,** Dot plot of OLFX and marker expression across St30–32 head cell populations (cell counts in parentheses; dot size, percentage of expressing cells; colour, mean scaled expression). **h,** Receptor-choice profiles of representative St30–32 olfactory sensory neurons comparing mature neurons with a single dominant OLFX receptor, immature multi-receptor OLFX progenitors and a V2R+ (*vmn2r1*) neuron. Top rows show raw UMI counts for progenitor (*foxg1a*) and maturation (*ldb1*, *robo2*, *gng8* and *trpc2b*) markers; the lower heatmap shows UMI counts (log2[1 + *u*] colour scale, raw counts overlaid) across individual OLFX genes, remaining expressed intact OLFX genes summed, and V2R loci summed.

To resolve the cellular identity and the developmental timing of OLFX expression we performed single-cell sequencing on the developing *S. canicula* head spanning Ballard stages St16 to St32 (24,940 cells, sample St30–32, 6,003 cells), creating a developmental atlas of the shark head (Fig. 4c). Because the catshark reference omits the majority of OLFX sequences (missing 87.2%), we quantified their expression directly against our v1.0.0 OLFX gene models. Within the St30–32 sample, OLFX transcripts mapped specifically to *gng8*+ and *trpc2b*+ olfactory microvillous neurons (Fig. 4d, e, g). Across development OLFX expression remained near zero throughout the early stages, up until St30–32, where expression increased 16-fold (Fig. 4f).

Examining individual OLFX-expressing olfactory neurons revealed a two-stage maturation pattern of olfactory receptor choice (Fig. 4h). Immature *foxg1a*-high progenitors lacking mature markers (*ldb1*, *robo2*, *gng8* and *trpc2b*) expressed low levels (1–4 UMIs) of multiple OLFX genes distributed across up to ten chromosomes per cell. In contrast, mature *foxg1a*-low neurons with higher expression of mature markers converged on high expression of single dominant OLFX receptors (Fig. 4h), with a segregation of V2R+ neurons.

### Hypervariable OLFX binding pockets evolve under differential selective regimes to target polar marine metabolites

The co-option of an ancestral GPR210D-like receptor for olfaction in chondrichthyans involved a transition from a putative endogenous ligand sensor to one of the largest vertebrate chemosensory receptor families. This transition prompted us to investigate how the ancestral receptor architecture was remodelled during the OLFX radiation, how this remodelling affected ligand recognition, and what patterns are present in its structural diversification. Despite their extensive duplication, OLFX receptors retain a conserved transmembrane scaffold, characterized by a combination of polar residues within the receptor activation core (N5.58, T3.43 and S6.41, conserved in 99.5%, 98.6% and 92.6% of OLFX, respectively), a feature they share with their close GPR139/142/210 cousins (Fig. S9a). At the location of the canonical class A GPCR NPxxY motif, OLFX replaces the GPR210 hydrophobic residue with a polar threonine (T7.50, NTxxY 96.6% in basal OLFX and 90.7% across OLFX; Fig. S9a). Within the ligand-binding pocket OLFX retains a highly conserved W6.48 (95.2%), whereas the positively charged residue directly above at 6.51 is replaced and this location becomes a hypervariable hotspot in derived OLFX subfamilies (OLFX8–OLFX35, 96.8%) (Fig. 2b, 5a; Fig. S9a).

To determine locations of high variability and diversification we mapped Shannon entropy and site-specific evolutionary rates onto predicted 3D OLFX structures (Fig. 5a, b; Fig. S9b, c; Fig. S10). This revealed a striking pattern of diversity: nearly all hotspots in both metrics were located in the extracellular half of the receptor. In extracellular loop 2 (ECL2), the residues forming a conserved disulphide bond (C3.25 and C45.50) are extreme low-variability cold spots, immediately followed by the two most variable positions in OLFX (45.51 and 45.52; Fig. 5a; Fig. S10a, b). Individual OLFX subfamilies display family-specific rate shifts: for example, independent loss of the aforementioned disulphide bridge in OLFX2, OLFX7 and OLFX17 turned both positions into variation hotspots. Different diversification patterns are also evident in the largest expanded clades, with some actively diversifying pocket walls (e.g. OLFX19 and OLFX20), and others displaying rapid evolution at ECL2 or ECL3 (OLFX13 and OLFX23; Fig. S11).

**Figure 5.**
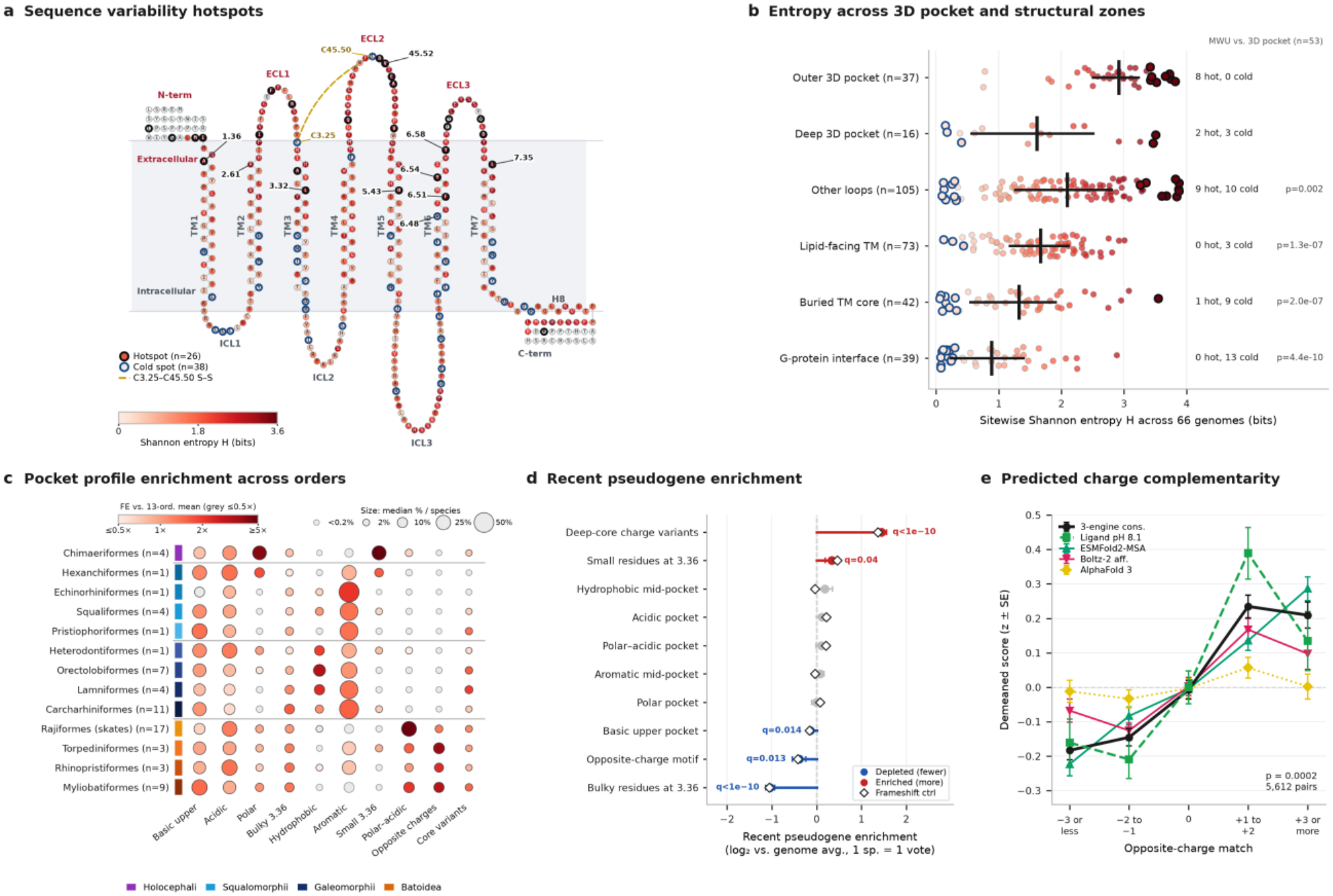
| Structural variability hotspots, binding-pocket profiles, pseudogene turnover and predicted charge complementarity. a, Two-dimensional snake plot of the OLFX consensus sequence coloured by sitewise sequence variability (species-weighted Shannon entropy *H* across *n* = 66 reference genomes). Bold black outlines mark variation hotspots (*n* = 26, labelled with Ballesteros–Weinstein indices), blue outlines mark conserved cold spots (*n* = 38), and the dashed gold line indicates the C3.25–C45.50 disulphide bond. **b,** Sitewise Shannon entropy across outer (*n* = 37) and deep (*n* = 16) 3D binding-pocket positions compared with non-pocket structural zones. Crosshairs show medians and interquartile ranges; *p*-values compare each non-pocket zone against all 53 3D pocket positions (Mann–Whitney *U* test). **c,** Distribution of the ten physicochemical OLFX binding-pocket profiles across 13 chondrichthyan orders (*n* = 66 reference genomes; superorders indicated on the left). Circle size indicates median repertoire share per species within each order, and colour shows fold enrichment (FE) relative to the 13-order mean. **d,** Species-weighted recent pseudogene enrichment across the ten pocket profiles (mean log_2_ ratio ± s.e. relative to each species’ genome-wide average across *n* = 66 species, weighting each species equally). Red and blue points indicate significant pseudogene enrichment and depletion (Benjamini–Hochberg *q* < 0.05, Wilcoxon signed-rank test); open diamonds show simulated single-frameshift controls. **e,** Demeaned co-folding scores (mean *z* ± s.e.) across net opposite-charge match bins between receptor binding pockets and candidate ligands (5,612 pairs; permutation test *p* = 0.0002), shown for individual structure-prediction methods, the three-method consensus using neutral ligands (3-engine cons.), and consensus scores evaluated with pH 8.1 ligand protonation states (Ligand pH 8.1).

To investigate how sequence diversity translates into differences in pocket chemistry, we grouped 115,078 OLFX receptors into 14 clusters, condensed to 10 physicochemical binding pocket profiles (Fig. S12; Fig. S13a, b; Fig. S14). Interestingly, differences in pocket chemistry were sometimes accompanied by changes in highly conserved activation motifs. Within the hydrophobic mid-pocket group nearly half of the receptors had acquired the canonical class A GPCR NPxxY motif (Fig. S13b; Fig. S14a). The relative abundance of pocket profiles varied considerably across species (Fig. 5c; Fig. S13c). Chimaeras were particularly enriched in polar pockets and receptors with small residues at 3.36, whereas sharks displayed extensive expansion of aromatic mid-pocket receptors. Skates and rays were enriched in polar-acidic and opposite-charge profiles. We also identified differences in pseudogenization, with deep core variants being overrepresented and bulky residues strongly protected (Fig. 5d; Fig. S13d).

Finally, to identify potential ligands, we co-folded 92 representative OLFX receptors with 100 candidate odorants (Table S3) using three independent structure prediction methods. Consistent binding poses were recovered for diverse metabolites, including amines, short peptides and sulphated steroids (Fig. S15a–c). Across 5,612 receptor–ligand combinations, prediction scores were significantly higher when ligands and receptor pockets carried opposite charges (Fig. 5e). Interestingly, *in silico* replacement of the aforementioned residue 6.51 to its ancestral basic residue shifted pose agreement back to L-phenylalanine, an agonist of GPR139 predicted to interact directly with R6.51 (ref) (Fig. S15d, e).

Together these findings suggest that diversification of the OLFX binding pockets generated a broad range of receptors compatible with the recognition of diverse waterborne metabolites.

## Discussion

The discovery of OLFX fundamentally changes our understanding of olfaction in cartilaginous fishes, and neatly resolves the discrepancy between elaborate olfactory anatomy and exceptionally few canonical vertebrate receptors. Contrary to long-held beliefs, cartilaginous fishes actually possess some of the largest known vertebrate chemosensory repertoires. The existence of OLFX also warrants a reassessment of the relation between olfactory receptor repertoire size and the number of olfactory glomeruli in cartilaginous fishes (Discepoli et al., 2026). Our findings indicate that this repertoire evolved through co-option of an ancestral GPR210D-like receptor, in a manner comparable to the independent olfactory recruitment of TAARs and TARLs (Liberles & Buck, 2006; Hussain et al., 2009; Guo et al., 2022). This new example highlights that the recruitment of non-olfactory GPCRs into an olfactory chemosensing role is a repeated evolutionary phenomenon. The ubiquitous promoter shift and mosaic retention of ancestral characteristics in early-diverging OLFX clades suggest that olfactory recruitment preceded extensive diversification of ligand recognition. This raises the possibility that the earliest OLFX receptors initially retained or recognized similar targets as their non-olfactory ancestor. Following its dispersal into genomic regions susceptible to tandem duplication, OLFX underwent an extraordinary expansion. The scale of its radiation and pseudogenization strongly mirrors the birth-and-death evolution of canonical olfactory receptor families (Nei et al., 2008; Policarpo et al., 2024). To facilitate comparative studies of this novel and rapidly evolving receptor family, we developed a nomenclature framework based on 35 phylogenetically robust subfamilies.

The absence of ciliated olfactory neurons in sharks, combined with an almost complete loss of OR and TAAR expression, and the small V2R receptor expansion, previously led to the interpretation of the shark nose as a de facto vomeronasal organ (Theisen et al., 1986; Sharma et al., 2019; Syed et al., 2023). Interestingly, despite being a class A receptor, OLFX appears to have been recruited to the microvillous sensory neurons, traditionally associated with vomeronasal receptors. The apparent segregation of OLFX and V2R expression in the more mature OSNs in the developing catshark olfactory epithelium suggests that these form distinct populations of microvillous neurons. Perhaps the most striking parallel between the canonical vertebrate olfactory receptors and OLFX is the developmental establishment of receptor choice. In mice, early olfactory neurons transiently express low levels of multiple OR genes spread across several chromosomes, before eventually converging onto a single receptor upon maturation (Hanchate et al., 2015; Tan et al., 2015). We observe a remarkably similar pattern in the single-cell transcriptomic data of the developing catshark, with immature olfactory neurons expressing numerous OLFX genes spread across the genome at single-digit UMIs, whereas maturing microvillous neurons predominantly express a single OLFX receptor. This similarity is particularly interesting given the independent evolutionary origins of these receptor families and their expression in entirely different olfactory sensory neuron types. This raises the possibility that the regulation of this singular olfactory receptor choice predates gnathostomes. Alternatively, this might represent a convergent solution to the expansion of chemosensory receptor repertoires.

The massive diversification of OLFX receptors raised the question of how a single ancestral receptor gave rise to such a large repertoire. Interestingly, despite different evolutionary origins, canonical vertebrate odorant receptors and OLFX share a similar distribution of sequence variability, with extensive variation of the extracellular ligand-binding pocket coupled with highly conserved intracellular signalling machinery (Pilpel & Lancet, 1999; Billesbølle et al., 2023). Notable was the widespread loss of the ancestral basic residue at 6.51, previously implicated in aromatic amino-acid recognition in GPR139 (Ísberg et al., 2014; Zhou et al., 2022). Its replacement likely relaxed ancestral constraints on ligand recognition and facilitated the diversification of the OLFX ligand-binding pocket. Our observation that restoring this residue to an ancestral basic residue (arginine) resulted in the recovery of a concordant binding pose for L-phenylalanine supports this idea. The great diversity in pocket chemistry, together with the predicted electrostatic interactions between receptors and candidate ligands, suggests that OLFX contributes to the detection of a broad range of water-soluble metabolites. However, the ligands of OLFX remain to be experimentally validated.

The fact that one of the largest vertebrate chemosensory receptor families remained overlooked despite the availability of numerous chondrichthyan genomes highlights the limitations of current genome annotation pipelines, particularly in evolutionarily distant vertebrate lineages. It also raises the possibility that additional lineage-specific chemosensory receptor families remain undiscovered. With over 115,000 intact described receptor sequences, OLFX presents a major expansion to the known sequence space of class A GPCRs, providing an excellent opportunity to advance our understanding of the evolutionary constraints on ligand recognition, receptor activation and conformational dynamics, as well as providing a valuable resource for the development of protein structure and receptor–ligand interaction prediction models. More broadly, the discovery of OLFX reveals how cartilaginous and bony fish independently evolved extensive olfactory receptor repertoires from different ancestral GPCRs. The parallels in their genomic organisation, structural variation and developmental establishment of receptor choice suggest that common constraints have shaped the evolution of vertebrate olfaction.

## Methods

### Catshark embryo collection, single-cell dissociation and sequencing

All animal husbandry and embryology procedures complied with European Directive 2010/63/EU, the German Animal Welfare Act (Tierschutzgesetz), and institutional guidelines, with short-term egg housing approved by the local veterinary office (Veterinäramt Kreis Plön), as described previously (Escamilla-Vega et al., 2026). Fertilized eggs of the small-spotted catshark (*Scyliorhinus canicula*) were collected from breeding groups housed in recirculating artificial seawater at Ozeaneum (Deutsches Meeresmuseum, Stralsund, Germany) and Sea Life Berlin (Berlin, Germany), transferred to the Max Planck Institute for Evolutionary Biology (Plön, Germany), and maintained in oxygenated artificial seawater at 17–18 °C until reaching target developmental stages according to Ballard et al. (1993).

Our youngest developmental head sample (St16–21) was generated and reported in Escamilla-Vega et al. (2026). Using the same dissection, dissociation, and library preparation protocol, we generated three additional pooled embryonic head samples spanning Ballard stages St24–26, St27–29, and St30–32 to cover craniofacial and olfactory organ development from St16 to St32. Briefly, embryos were removed from their egg cases into seawater, anesthetized on ice for staging under a stereomicroscope, and dissected in ice-cold seawater by excising the head region at the level of the otic capsule. Pooled heads were washed in ice-cold phosphate-buffered saline (PBS) and dissociated in pre-warmed 0.05% trypsin and 0.02% EDTA at 37 °C for 10 min with gentle agitation and pipetting. Digestion was quenched with fetal bovine serum, and cells were washed in ice-cold PBS containing RNase inhibitor, passed through a 35 µm cell strainer, and assessed for concentration and viability by Trypan Blue staining. Single-cell libraries were prepared using the 10x Genomics Chromium Next GEM Single Cell 3′ Reagent Kit v3.1 according to the manufacturer’s instructions and sequenced on an Illumina NovaSeq 6000 platform.

### Single-cell RNA-seq processing, cluster annotation and OLFX quantification

Raw reads from all four developmental head libraries (St16–21, St24–26, St27–29, and St30–32) were demultiplexed and aligned using 10x Genomics Cell Ranger (intronic reads included) against a custom *S. canicula* reference combining the NCBI RefSeq sScyCan1.2 annotation with Ensembl gene models. Downstream processing was performed in Scanpy (Wolf et al., 2018). Low-quality cells and predicted doublets were removed based on UMI counts, detected genes, mitochondrial and ribosomal transcript fractions, and Scrublet scores (Wolock et al., 2019), yielding 24,940 non-immune head cells across development (6,003 cells at St30–32). Counts were library-size normalized and log-transformed for expression visualization and marker scoring, whereas dataset integration was performed in scVI (Lopez et al., 2018; Gayoso et al., 2022) using raw UMI counts across highly variable genes (after excluding mitochondrial, ribosomal, cell-cycle, and animal-variable genes) with developmental library as the batch covariate. Uniform Manifold Approximation and Projection (UMAP) embeddings and Leiden clusters were computed from the 30-dimensional scVI latent representation, and the ectodermal compartment was subclustered to resolve the olfactory epithelium and differentiating olfactory sensory neurons. Broad head compartments and general cluster names in the UMAP and dot plot were assigned based on canonical marker genes.

Because most catshark OLFX genes are absent from standard genome annotations and 10x 3′ reads frequently map to unannotated 3′ untranslated regions downstream of the stop codon, sense-strand cell- and UMI-deduplicated reads were quantified directly from the aligned BAM files across all catalogued *S. canicula* OLFX v1.0 intact coding exons, splice junctions, and non-overlapping 2.5 kb downstream 3′ windows (excluding host-gene overlaps, antisense reads, and an unspliced chondrogenic read-through transcript overlapping *olfx19r254*). The same 3′ window recovery was applied to *gng8*, *trpc2b*, and mined catshark V2R genes. Within St30–32 olfactory epithelial and neuronal cells expressing at least three clean OLFX UMIs (or at least three V2R UMIs), cells in which a single OLFX locus accounted for at least 70% of total OLFX UMIs were classified as single-dominant and cells below 70% as multi-receptor; these states were compared alongside neuronal maturation markers (*foxg1a*, *ldb1*, *robo2*, *gng8*, and *trpc2b*), and chromosomal or tandem-array clustering of co-expressed loci in multi-receptor cells was tested with 10,000 random locus permutations.

### Public multi-organ bulk RNA-seq quantification

Public bulk RNA-seq datasets were compiled and quality-filtered to assemble 124 organ transcriptomes across five shark species (Table S2): *Stegostoma tigrinum* (Yamaguchi et al., 2023), *Scyliorhinus torazame* and *Chiloscyllium punctatum* (Hara et al., 2018), *Somniosus microcephalus* (Sahm et al., 2024), and *Scyliorhinus canicula* (Lanoizelet et al., 2024; Mayeur et al., 2024). Whole-embryo libraries and misdissected or tissue-contaminated samples were excluded during quality control (Table S2). Transcript abundance was quantified in transcripts per million (TPM) per species using Salmon (Patro et al., 2017) against a reference transcriptome combining host protein-coding transcripts with intact OLFX v1.0 coding sequences, GPR210A–C, GPR139, GPR142, and canonical olfactory receptor families (OR, TAAR, V1R/ORA, and V2R).

### Genome assemblies, DNA-level OLFX mining and locus quality tiers

Genome assemblies for 99 chondrichthyans (spanning all 14 extant orders) and 71 jawless and bony vertebrate outgroups were retrieved from NCBI RefSeq, GenBank, and Ensembl (Table S1). To recover unannotated tandem copies, each assembly was scanned at the DNA level using representative OLFX and GPR210 protein queries with tblastn in BLAST+ (Camacho et al., 2009). Candidate genomic intervals were refined into spliced two-exon gene models with miniprot (Li, 2023), extended to complete open reading frames, and screened for the presence of a rhodopsin-like GPCR domain using HMMER3 against the Pfam 7tm_1 profile (PF00001) (Eddy, 2011; Mistry et al., 2021).

Single-copy ancestral GPR210A–D, GPR139, and GPR142 orthologs were separated from expanded OLFX loci, and OLFX calls were grouped into mutually exclusive quality tiers: complete start-to-stop seven-transmembrane open reading frames without disabling mutations (Tier 1, intact receptors), mutation-free partial or contig-edge-truncated sequences (Tiers 2 and 3, fragments, suffix f), and loci carrying frameshifts, premature stop codons, or large internal deletions (Tier 4, pseudogenes, suffix p).

To assess assembly contiguity independently of scaffolding, assemblies were split at runs of unresolved bases and contig N50 was recalculated. We applied a minimum contig N50 threshold of 45 kb for quantitative repertoire comparisons, yielding 66 contiguous chondrichthyan reference genomes (115,078 intact OLFX genes; Fig. S1c), whereas more fragmented draft assemblies were restricted to qualitative clade-presence surveys or excluded.

### Phylogenetic inference and topology stability tests

Representative intact protein sequences spanning chondrichthyan OLFX clades, vertebrate GPR210A–D, GPR139, GPR142, and class A GPCR outgroups (745 tips) were aligned to a 360-position receptor profile HMM using HMMER3 and trimmed of low-occupancy distal N- and C-terminal tails (plus one gappy ECL1 position) to retain 322 columns spanning TM1–TM7, the intracellular and extracellular loops (ICL1–ICL3 and ECL1–ECL3), helix 8, and proximal juxtamembrane termini, alongside a 252-column alignment stripped of all 70 ligand-pocket and activation-motif positions. Maximum-likelihood phylogenies were inferred in IQ-TREE 2 (Minh et al., 2020) under the site-heterogeneous LG+C60+F+G4 posterior mean site frequency (PMSF) mixture model (Wang et al., 2018) and evaluated with SH-aLRT, approximate Bayes, ultrafast bootstrap (UFBoot), and site concordance support metrics. Candidate placements of GPR210D relative to OLFX and GPR210A–C were tested using approximately unbiased (AU) topology tests in IQ-TREE 2, and clade stability was assessed across 139 perturbation trees holding out individual subfamilies, superorders, or tandem arrays (Fig. S3).

### Comparative synteny and core promoter analysis

Conserved syntenic loci (SL001–SL168) were defined across 28 contiguous annotated chondrichthyan genomes and bony vertebrate outgroups using orthologous flanking non-OLFX anchor genes, while OLFX genes located within 1 Mb on the same contig or scaffold in the 66 reference genomes were grouped into physical tandem arrays (Fig. S2b, c). Deletion of *gpr210d* and its immediate osteichthyan neighbours (*prkg3* and *cgref1*) was verified by comparative synteny, six-frame raw-DNA translation across 86 chondrichthyan species, and BLAST searches against de novo assembled *S. canicula* transcripts; chromosomal proximity of OLFX loci to the *gpr210d* deletion flanks was evaluated by permutation testing against *gpr210a–c* and *gpr139*/*gpr142* control regions (Fig. S5). Background non-OLFX tandem-duplicate density and repeat-family enrichments within 3 Mb flanks of major OLFX arrays were compared against random 3 Mb genomic windows in chromosome-level shark and bony-vertebrate genomes (Fig. S6).

Core promoter regions ([−500, 0) bp upstream of verified transcription start sites or exon 1 start codons) were analysed across 5,922 promoters from ancestral outgroups, OLFX subfamilies, canonical olfactory receptors, and background controls (Fig. S4a–c). Promoters were scored for GC content, CpG islands, TATA-box and Sp1 elements, vertebrate olfactory transcription factor motifs from JASPAR 2024 (Rauluseviciute et al., 2024), and recurring OLFX promoter motifs enriched relative to dinucleotide-shuffled controls.

### OLFX v1.0 nomenclature framework and 51-profile HMM classifier

Fixed mammalian odorant-receptor identity cutoffs (40% family and 60% subfamily thresholds; Glusman et al., 2000) were benchmarked across intact OLFX receptors under single-linkage and centroid clustering (Fig. S7a). Because fixed identity thresholds failed to partition clades cleanly, 35 monophyletic subfamilies (OLFX1–OLFX35) were defined clockwise around the frozen 745-tip reference phylogeny starting from the basal clade, with OLFX0 reserved for unassigned sequences. Following vertebrate gene and chemoreceptor nomenclature conventions (Glusman et al., 2000; Saraiva & Korsching, 2007; Bruford et al., 2020; Olender et al., 2020), cross-species gene symbols combine a four-letter lowercase species prefix, the Olfx subfamily root, a sequential genomic-coordinate number, and optional p (pseudogene) or f (fragment) suffixes (for example, *scanOlfx23r10*, shortened within a species to *olfx23r10*, with proteins formatted in roman type as scanOlfx23r10 or Olfx23r10). Every catalogued locus received a permanent accession (OLFXL00000001– OLFXL00367279).

To assign sequences in new assemblies without phylogenetic tree building, we constructed a 51-profile HMMER3 classifier covering OLFX1–OLFX35 (including lineage-specific elasmobranch and chimaera profiles) and outgroup GPR210A–D, GPR139, and GPR142 receptors. Subfamily assignment uses a relative bit-score margin gate over the runner-up subfamily, routing ambiguous calls to OLFX0, and was validated by leave-one-species-out and leave-one-order-out cross-validation as well as outgroup vertebrate proteome screens (Fig. 3b; Fig. S7b, c).

### Structure prediction, evolutionary rates, 3D binding-pocket profiles and recent pseudogene enrichment

Monomer 3D structures were predicted for representative OLFX and GPR210 receptors using ESMFold (Lin et al., 2023) and indexed with Ballesteros–Weinstein class A GPCR numbering (Ballesteros & Weinstein, 1995) to define orthosteric 3D binding-pocket positions and non-pocket structural zones (Fig. S9b, c). Sequence variability across all 115,078 intact OLFX receptors in the 66 reference genomes was measured by sitewise Shannon entropy, and phylogenetic site-specific substitution rates were estimated using empirical Bayes in IQ-TREE 2 across a balanced 12,000-tip repertoire tree and within individual subfamilies containing at least 50 intact copies (Fig. S10; Fig. S11).

Physicochemical binding-pocket variation across the 115,078 intact receptors was summarized from pocket charge, polarity, hydrogen-bonding, volume, and aromaticity descriptors, weighted equally per species and clustered by spherical k-means into 14 groups condensed to 10 physicochemical pocket profiles (Fig. 5c; Fig. S12; Fig. S13a–c). Relative enrichment or depletion of recent pseudogenes across pocket profiles was quantified by projecting 48,466 quality-controlled recent pseudogenes (and 24,427 frameshift-only controls lacking premature stop codons) onto the intact pocket-profile centres and comparing within-species pseudogene-to-intact log_2_ odds ratios across the 66 reference species using Wilcoxon signed-rank tests with Benjamini–Hochberg false discovery rate correction (Fig. 5d; Fig. S13d).

### Multi-engine receptor–ligand co-folding and computational mutagenesis

Pose recovery and agonist discrimination were first benchmarked across 1,888 positive- and negative-control complexes spanning 31 experimentally characterized chemosensory and non-olfactory GPCRs and four cryo-EM structures (Fig. S15a). In the primary screen, 92 representative intact OLFX receptors and six ancestral GPR210 comparators were co-folded across a 100-ligand panel spanning 13 water-soluble marine metabolite classes (alongside hydrophobic airborne volatile controls tested on representative OLFX and mammalian OR receptors; Table S3) using neutral input SMILES across three independent structure-prediction methods: AlphaFold 3 (Abramson et al., 2024), Boltz-2 (Passaro et al., 2025), and ESMFold2 (Candido et al., 2026), defining three-engine consensus poses by pairwise ligand heavy-atom root-mean-square deviations of 2.0 Å or less after transmembrane-scaffold alignment (Fig. S15b). Across the 5,612 primary-screen pairings between the 92 OLFX receptors and 61 ligands carrying a non-zero formal charge at marine pH 8.1, prediction scores were two-way demeaned by receptor and ligand and tested for opposite-charge complementarity against 5,000 permutations shuffling receptor and ligand charges (Fig. 5e).

Separately from the primary neutral-SMILES screen, targeted follow-up control, protonation-state, and mutagenesis experiments were conducted using physiological marine pH 8.1 formal ligand protonation states (specifying input ligand ionization rather than an explicit solvent or receptor side-chain pKa simulation): targeted subsets of OLFX and GPR210 receptor–ligand pairs and non-olfactory GPCR negative-control decoys (drerRho and hsapCXCR4) were re-evaluated at pH 8.1 to compare pose agreement across ionization states (Fig. S15c), and a panel of wild-type and computational point-mutant complexes was co-folded at pH 8.1 to test ancestral basic versus derived uncharged substitutions at pocket position 6.51 (Zhou et al., 2022; including scanGpr210br1, hperOlfx11r124, and hperOlfx11r124 T246R) alongside within-pocket and outside-pocket charge-swap controls (Fig. S15d, e).

### Data and code availability

The OLFX v1.0.0 reference dataset is publicly available on Zenodo (<u>10.5281/zenodo.25593799</u>). This release includes genomic annotations, nucleotide and protein sequences, the complete locus catalogue and nomenclature framework, reference phylogenies and associated multiple sequence alignments, and a standalone 51-profile hidden Markov model classifier for the identification and classification of OLFX receptors. Accession numbers for publicly available genome assemblies and bulk RNA-seq datasets used in this study are provided in Supplementary Tables S1 and S2, respectively. All additional data generated in this study, including the single-cell RNA-seq data, predicted receptor structures and custom analysis scripts, are available from the corresponding author upon reasonable request.

### Research chronology

To document the independent development of this research, we have deposited a selection of dated analyses, research notes and correspondence documenting the identification and early characterisation of OLFX prior to the public release of Yoon et al. (2026) on 17 December 2026 (Zenodo, 10.5281/zenodo.25593676).

## Acknowledgements

The authors thank the Max Planck Society for their support. The authors gratefully acknowledge the sequencing consortia, sample providers, and research groups that generated and publicly released genome assemblies included in our cross-species OLFX and GPR210 comparative analysis (accessions, BioProjects, and sample-provider credits listed in Supplementary Table S1), including the Vertebrate Genomes Project (VGP) and Rockefeller University Vertebrate Genome Laboratory, the Darwin Tree of Life Project and Wellcome Sanger Institute, CGEn and the Canadian BioGenome Project, the Australian Fish Genomics Initiative, Bioplatforms Australia, and the University of Tasmania, Iridian Genomes, and individual submitting research teams. We acknowledge funding and support of Minderoo Foundation and Minderoo OceanOmics Centre at UWA in this work and its mission to protect and restore natural ecosystems for future generations (including sample contributors Karissa Lear, Murdoch University; Macquarie University; Madalyn Cooper, Colin Simpfendorfer, Michelle Heupel, Andrew Chin, Diane Barton, Madi Green, and Will White; and Shannon Corrigan, UWA / Minderoo). For the three ATLASea assemblies (CEA Genoscope), the ATLASea Consortium is supported by the French State, managed by the National Research Agency (ANR) under the France 2030 investment plan, with the following references: ANR-22-EXAT-0001, ANR-22-EXAT-0002, ANR-22-EXAT-0003, ANR-22-EXAT-0004

## Notes

### Competing Interest Statement

The authors have declared no competing interest.

