## Supplementary Figures for "Hidden receptor family OLFX redefines our understanding of olfaction in sharks, rays and chimaeras"

### Supplementary Figures S1–S15

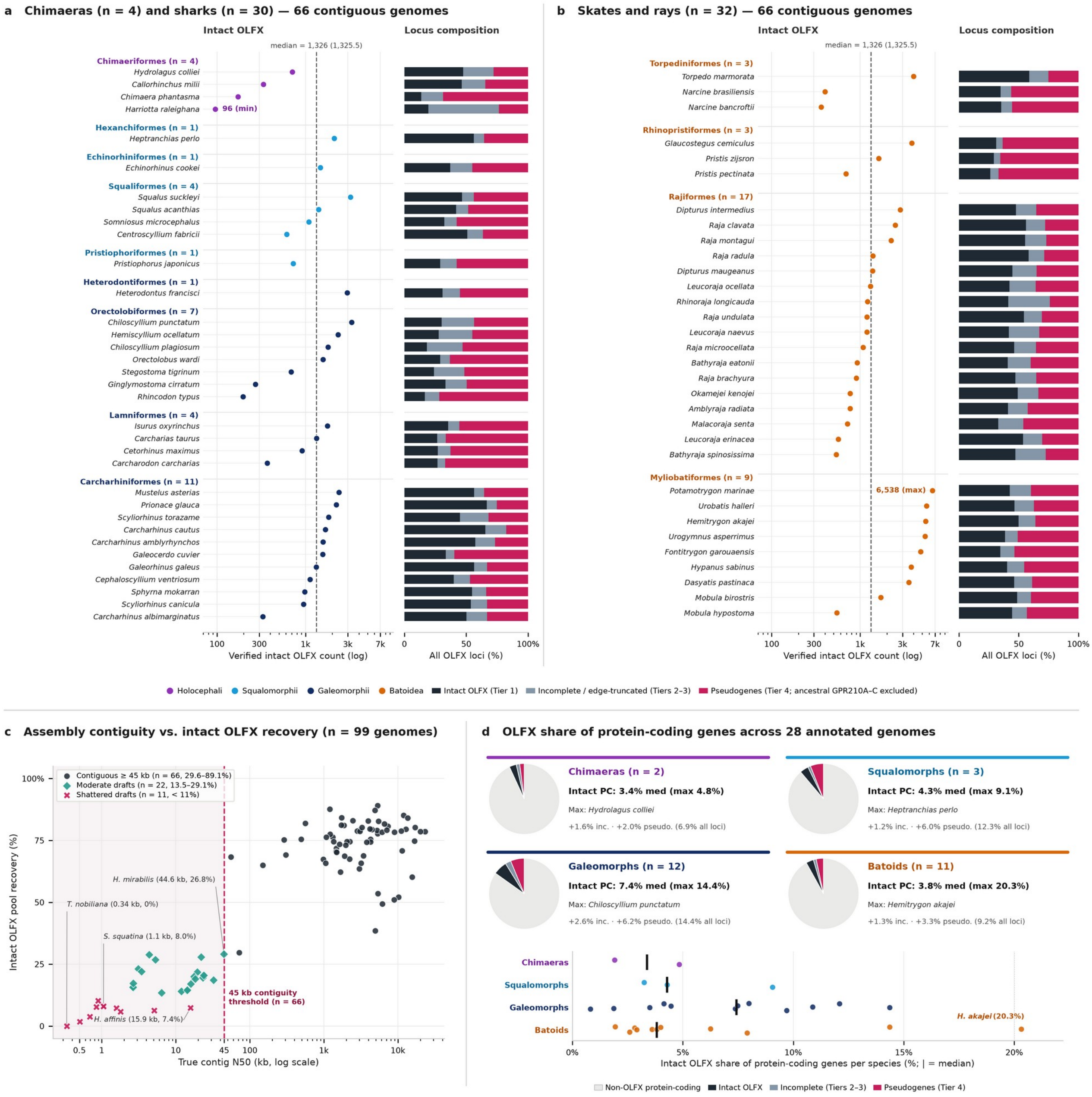


**Figure S1 | Per-species intact OLFX repertoire census, assembly contiguity threshold, and share of nuclear protein-coding genes across chondrichthyan genomes.** OLFX (*olfactory paradox*) denotes the expanded chondrichthyan two-exon Class A G protein-coupled receptor (GPCR) family identified in this study.

**a,** Verified intact OLFX receptor gene counts and genomic locus composition across chimaeras ($n$ = 4 species in Chimaeriformes) and sharks ($n$ = 30 species across eight orders) from the primary cohort of 66 contiguous chondrichthyan reference genomes, each with a true contig N50 of at least 45 kilobases (kb). In the left track ("Intact OLFX"), circles plot the number of full-length intact OLFX genes per species on a base-10 logarithmic axis, colored by superorder (purple, Holocephali; light blue, Squalomorphii; dark navy, Galeomorphii; orange, Batoidea). The vertical dashed line marks the 66-species median intact repertoire (1,325.5 genes, rounded to 1,326 on the plot), and the cohort minimum is labeled at the longnose chimaera *Harriotta raleighana* (96 intact OLFX genes). In the right track ("Locus composition"), 100% stacked bars partition all detected OLFX genomic loci in each species into full-length intact coding genes (Tier 1, dark charcoal), incomplete single-exon calls or contig-edge-truncated fragments without disabling mutations (Tiers 2–3, slate grey), and pseudogenes carrying frameshifts, premature stop codons, or internal deletions (Tier 4, magenta). Single-copy ancestral paralogs (GPR210A–C) are excluded from all OLFX locus counts.

**b,** Verified intact OLFX gene counts and locus composition across skates and rays (superorder Batoidea, $n = 32$ species across four orders) from the same 66 contiguous reference genomes, plotted on identical logarithmic count and percentage axes. The vertical dashed line repeats the 66-species median (1,325.5 intact genes), and the cohort maximum is labeled at the freshwater stingray *Potamotrygon marinae* (6,538 intact OLFX genes).

**c,** Genome assembly contiguity versus intact OLFX recovery across all 99 screened chondrichthyan genome assemblies. The horizontal axis shows true contig N50 in kb on a logarithmic scale, computed after splitting scaffolds at runs of unresolved N bases; contig N50 is the contig length at which half of the assembled genome lies in contigs of that length or longer. The vertical axis shows intact OLFX pool recovery (%), calculated as full-length Tier 1 intact genes divided by all non-pseudogene OLFX coding sequences (Tier 1 plus Tiers 2–3). The vertical dashed crimson line at 45 kb true contig N50 and pale pink shading to its left separate the 66 contiguous primary analysis genomes (dark circles, 29.6–89.1% recovery) from 22 moderate draft assemblies retained only for qualitative clade-presence checks (teal diamonds, 13.5–29.1% recovery) and 11 highly fragmented draft assemblies excluded from quantitative repertoire comparisons (magenta crosses, below 11% recovery). Four assemblies near or below the threshold are labeled individually: electric ray *Tetronarce nobiliana*, angelshark *Squatina squatina*, and chimaeras *Hydrolagus affinis* and *Hydrolagus mirabilis*.

**d,** Share of nuclear protein-coding (PC) genes occupied by OLFX across the 28 contiguous chondrichthyan genomes carrying official National Center for Biotechnology Information (NCBI) Reference Sequence (RefSeq) or Ensembl gene annotations. In the upper grid, pie charts summarize per-superorder median shares across non-OLFX protein-coding genes (light grey), intact Tier 1 OLFX genes (dark charcoal), incomplete Tiers 2–3 OLFX fragments (slate grey, labeled inc.), and Tier 4 OLFX pseudogenes (magenta, labeled pseudo.), listing the superorder median and species maximum intact share above the additional incomplete and pseudogene shares across all loci. In the lower strip plot, colored circles show individual species values for intact OLFX as a percentage of all nuclear protein-coding genes (intact OLFX divided by non-OLFX protein-coding genes plus intact OLFX), and vertical black bars mark superorder medians.

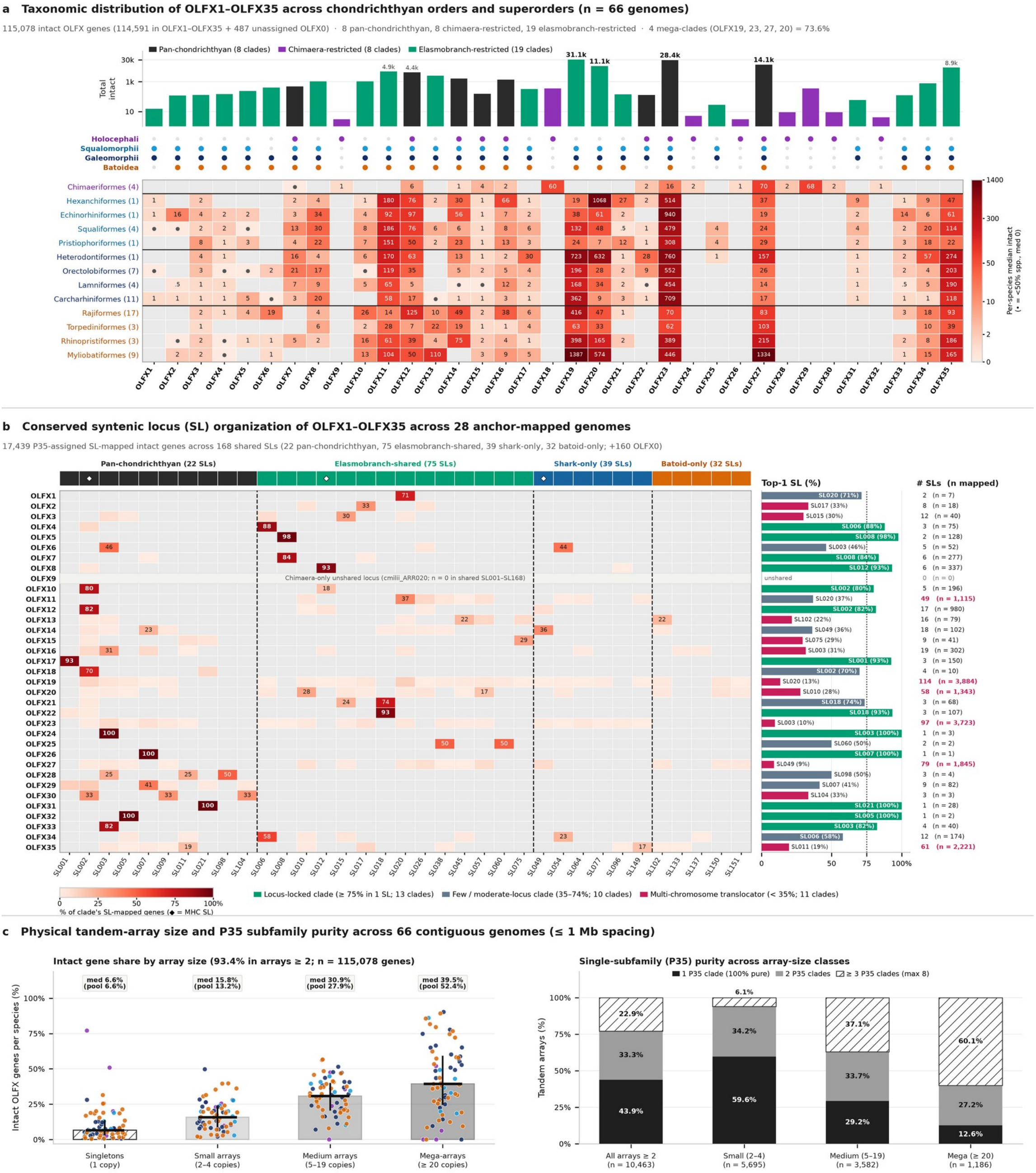


**Figure S2 | Taxonomic distribution, conserved syntenic locus organization, and physical tandem-array purity of the 35 OLFX subfamilies.** OLFX1–OLFX35 denote the 35 monophyletic OLFX receptor subfamilies ordered clockwise around the reference phylogeny (referred to on panel titles as the P35 partition), whereas OLFX0 denotes intact receptors not assigned to a numbered subfamily.

**a,** Taxonomic distribution of OLFX1–OLFX35 across the 66 contiguous chondrichthyan reference genomes (115,078 intact OLFX genes in total: 114,591 in OLFX1–OLFX35 and 487 in OLFX0). Upper bars plot the pooled intact gene count per subfamily on a logarithmic scale and are colored by taxonomic breadth: dark charcoal for pan-chondrichthyan subfamilies shared between chimaeras and elasmobranchs (8 clades), purple for chimaera-restricted subfamilies (8 clades), and emerald green for elasmobranch-restricted subfamilies found only in sharks, skates, and rays (19 clades). Together, the four largest subfamilies (OLFX19, OLFX23, OLFX27, and OLFX20) account for 73.6% of all intact OLFX genes. Middle colored dots mark presence of at least one intact gene in each superorder (Holocephali, Squalomorphii, Galeomorphii, and Batoidea). The lower heatmap reports the per-species median intact gene count within each of the 13 represented chondrichthyan orders (number of contiguous genomes per order in parentheses), shaded on a white-to-red scale with a light-grey zero floor. Integers are printed where the order median is at least 1, whereas small black dots mark orders in which a subfamily is present in fewer than half of the sampled species, yielding an order median of 0 despite sporadic occurrence.

**b,** Distribution of OLFX1–OLFX35 across conserved syntenic loci (SLs, genomic neighborhoods defined by orthologous flanking non-OLFX anchor genes) in the 28 anchor-mapped chondrichthyan genomes. Across these 28 genomes, 17,439 subfamily-assigned intact OLFX genes and 160 OLFX0 genes map to 168 shared SLs, comprising 22 pan-chondrichthyan, 75 elasmobranch-shared, 39 shark-only, and 32 batoid-only loci. The left heatmap crosses the 35 subfamilies (rows) against the 35 major shared SLs displayed as columns (spanning SL001–SL151 across the four evolutionary age strata), with cell shading and printed values (shown for $\geq$ 15%) reporting the percentage of each subfamily's mapped intact genes located in that SL. White diamonds in the top stratum bar mark SLs embedded within major histocompatibility complex (MHC) paralogon regions (SL002, SL007, SL012, and SL049). Chimaera-restricted OLFX9 resides in a single unshared locus in *Callorhinchus milii* (cmili_ARR020) and therefore has zero copies in shared SL001–SL168. Horizontal bars on the right ("Top-1 SL (%)") show the percentage of each subfamily's mapped genes concentrated in its single most populated SL (vertical dotted line at 75%), distinguishing locus-locked clades ($\geq$ 75% in one SL, emerald green; 13 clades), moderate-locus clades (35–74% in one SL, slate blue-grey; 10 clades), and multi-chromosome translocators ($<$ 35% in any single SL, crimson; 11 clades), alongside the total number of occupied SLs (# SLs) and mapped intact genes ($n$ mapped).

**c,** Physical tandem-array size and single-subfamily purity across all 66 contiguous genomes (115,078 intact OLFX genes), grouping adjacent OLFX loci separated by 1 megabase (Mb) or less on the same contig or scaffold into a single physical array (93.4% of intact genes reside in arrays of at least 2 copies). Left: percentage of intact OLFX genes per species located in singletons (1 copy), small arrays (2–4 copies), medium arrays (5–19 copies), and mega-arrays ($\geq$ 20 copies). Grey bars and black horizontal crossbars show 66-species medians with vertical interquartile-range whiskers (25th–75th percentiles); overlaid circles represent individual species colored by superorder, and pooled 66-genome shares (labeled pool) are listed above each bar. Right: percentage of multi-gene tandem arrays ($n$ = 10,463 arrays of $\geq$ 2 copies, subdivided by array size) composed strictly of a single OLFX1–OLFX35 subfamily (100% pure, black), two subfamilies (grey), or three to eight subfamilies (diagonal-hatched white).

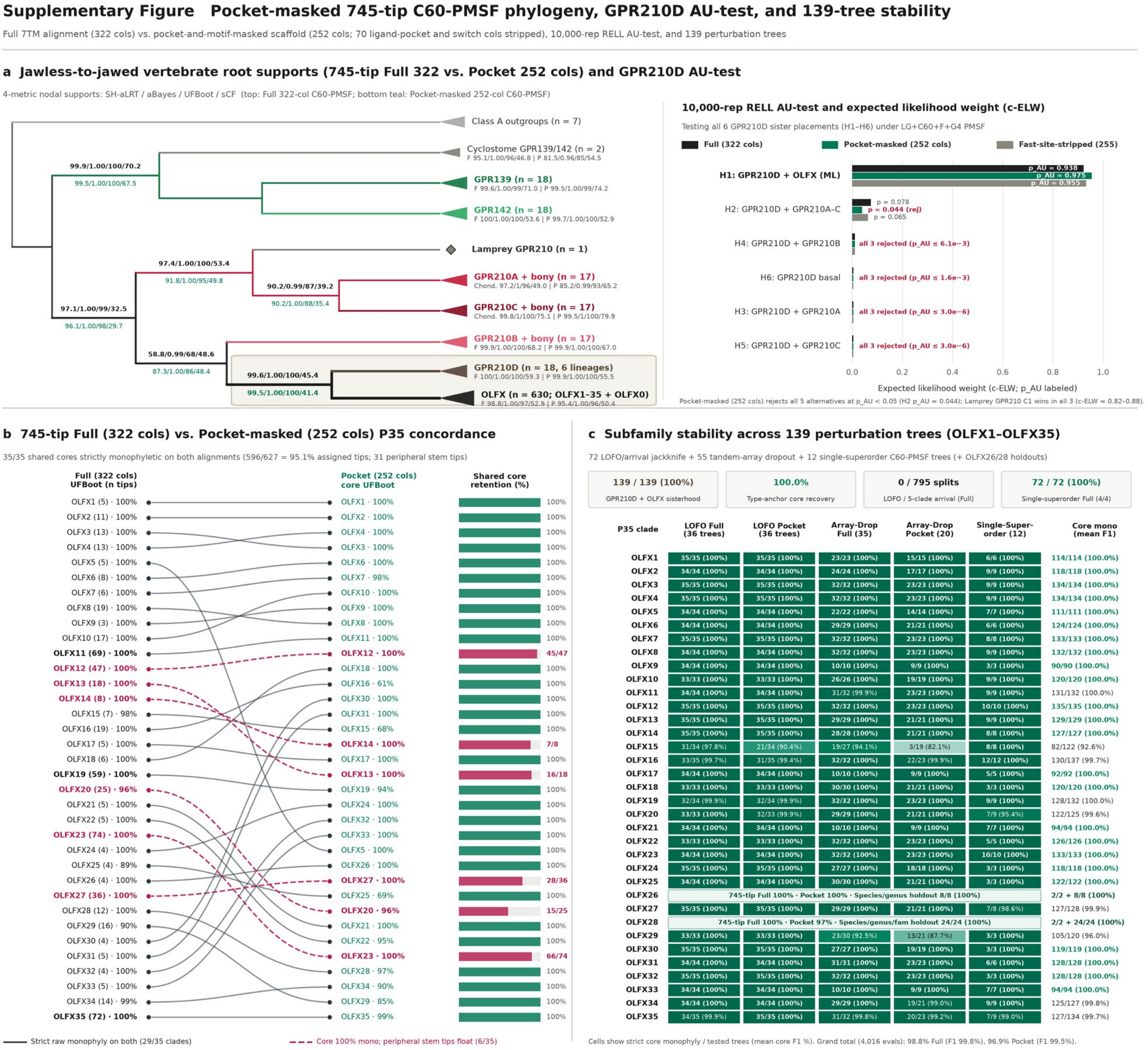


| Full (322 cols) UFBoot (n tips) | Pocket (252 cols) core UFBoot | Shared core retention (%) |
| --- | --- | --- |
| OLFX1 (5) · 100% | OLFX1 · 100% | 100% |
| OLFX2 (11) · 100% | OLFX2 · 100% | 100% |
| OLFX3 (13) · 100% | OLFX4 · 100% | 100% |
| OLFX4 (13) · 100% | OLFX3 · 100% | 100% |
| OLFX5 (5) · 100% | OLFX6 · 100% | 100% |
| OLFX6 (8) · 100% | OLFX7 · 98% | 100% |
| OLFX7 (6) · 100% | OLFX10 · 100% | 100% |
| OLFX8 (19) · 100% | OLFX9 · 100% | 100% |
| OLFX9 (3) · 100% | OLFX8 · 100% | 100% |
| OLFX10 (17) · 100% | OLFX11 · 100% | 100% |
| **OLFX11 (69) · 100%** | **OLFX12 · 100%** | **45/47** |
| **OLFX12 (47) · 100%** | OLFX18 · 100% | 100% |
| **OLFX13 (18) · 100%** | OLFX16 · 61% | 100% |
| **OLFX14 (8) · 100%** | OLFX30 · 100% | 100% |
| OLFX15 (7) · 98% | OLFX31 · 100% | 100% |
| OLFX16 (19) · 100% | OLFX15 · 68% | 100% |
| OLFX17 (5) · 100% | **OLFX14 · 100%** | **7/8** |
| OLFX18 (6) · 100% | OLFX17 · 100% | 100% |
| **OLFX19 (59) · 100%** | **OLFX13 · 100%** | **16/18** |
| **OLFX20 (25) · 96%** | OLFX19 · 94% | 100% |
| OLFX21 (5) · 100% | OLFX24 · 100% | 100% |
| OLFX22 (5) · 100% | OLFX32 · 100% | 100% |
| **OLFX23 (74) · 100%** | OLFX33 · 100% | 100% |
| OLFX24 (4) · 100% | OLFX5 · 100% | 100% |
| OLFX25 (4) · 89% | OLFX26 · 100% | 100% |
| OLFX26 (4) · 100% | **OLFX27 · 100%** | **28/36** |
| **OLFX27 (36) · 100%** | OLFX25 · 69% | 100% |
| OLFX28 (12) · 100% | **OLFX20 · 96%** | **15/25** |
| OLFX29 (16) · 90% | OLFX21 · 100% | 100% |
| OLFX30 (4) · 100% | OLFX22 · 95% | 100% |
| OLFX31 (5) · 100% | **OLFX23 · 100%** | **66/74** |
| OLFX32 (4) · 100% | OLFX28 · 97% | 100% |
| OLFX33 (5) · 100% | OLFX34 · 90% | 100% |
| OLFX34 (14) · 99% | OLFX29 · 85% | 100% |
| **OLFX35 (72) · 100%** | OLFX35 · 99% | 100% |



| P35 clade | LOFO Full (36 trees) | LOFO Pocket (36 trees) | Array-Drop Full (35) | Array-Drop Pocket (20) | Single-Super-order (12) | Core mono (mean F1) |
| --- | --- | --- | --- | --- | --- | --- |
| OLFX1 | 35/35 (100%) | 35/35 (100%) | 23/23 (100%) | 15/15 (100%) | 6/6 (100%) | 114/114 (100.0%) |
| OLFX2 | 34/34 (100%) | 34/34 (100%) | 24/24 (100%) | 17/17 (100%) | 9/9 (100%) | 118/118 (100.0%) |
| OLFX3 | 35/35 (100%) | 35/35 (100%) | 32/32 (100%) | 23/23 (100%) | 9/9 (100%) | 134/134 (100.0%) |
| OLFX4 | 35/35 (100%) | 35/35 (100%) | 32/32 (100%) | 23/23 (100%) | 9/9 (100%) | 134/134 (100.0%) |
| OLFX5 | 34/34 (100%) | 34/34 (100%) | 22/22 (100%) | 14/14 (100%) | 7/7 (100%) | 111/111 (100.0%) |
| OLFX6 | 34/34 (100%) | 34/34 (100%) | 29/29 (100%) | 21/21 (100%) | 6/6 (100%) | 124/124 (100.0%) |
| OLFX7 | 35/35 (100%) | 35/35 (100%) | 32/32 (100%) | 23/23 (100%) | 8/8 (100%) | 133/133 (100.0%) |
| OLFX8 | 34/34 (100%) | 34/34 (100%) | 32/32 (100%) | 23/23 (100%) | 9/9 (100%) | 132/132 (100.0%) |
| OLFX9 | 34/34 (100%) | 34/34 (100%) | 10/10 (100%) | 9/9 (100%) | 3/3 (100%) | 90/90 (100.0%) |
| OLFX10 | 33/33 (100%) | 33/33 (100%) | 26/26 (100%) | 19/19 (100%) | 9/9 (100%) | 120/120 (100.0%) |
| OLFX11 | 34/34 (100%) | 34/34 (100%) | 31/32 (99.9%) | 23/23 (100%) | 9/9 (100%) | 131/132 (100.0%) |
| OLFX12 | 35/35 (100%) | 35/35 (100%) | 32/32 (100%) | 23/23 (100%) | 10/10 (100%) | 135/135 (100.0%) |
| OLFX13 | 35/35 (100%) | 35/35 (100%) | 29/29 (100%) | 21/21 (100%) | 9/9 (100%) | 129/129 (100.0%) |
| OLFX14 | 35/35 (100%) | 35/35 (100%) | 28/28 (100%) | 21/21 (100%) | 8/8 (100%) | 127/127 (100.0%) |
| OLFX15 | 31/34 (97.8%) | 21/34 (90.4%) | 19/27 (94.1%) | 3/19 (82.1%) | 8/8 (100%) | 82/122 (92.6%) |
| OLFX16 | 33/35 (99.7%) | 31/35 (99.4%) | 32/32 (100%) | 22/23 (99.9%) | 12/12 (100%) | 130/137 (99.7%) |
| OLFX17 | 34/34 (100%) | 34/34 (100%) | 10/10 (100%) | 9/9 (100%) | 5/5 (100%) | 92/92 (100.0%) |
| OLFX18 | 33/33 (100%) | 33/33 (100%) | 30/30 (100%) | 21/21 (100%) | 3/3 (100%) | 120/120 (100.0%) |
| OLFX19 | 32/34 (99.9%) | 32/34 (99.9%) | 32/32 (100%) | 23/23 (100%) | 9/9 (100%) | 128/132 (100.0%) |
| OLFX20 | 33/33 (100%) | 32/33 (99.9%) | 29/29 (100%) | 21/21 (100%) | 7/9 (95.4%) | 122/125 (99.6%) |
| OLFX21 | 34/34 (100%) | 34/34 (100%) | 10/10 (100%) | 9/9 (100%) | 7/7 (100%) | 94/94 (100.0%) |
| OLFX22 | 33/33 (100%) | 33/33 (100%) | 32/32 (100%) | 23/23 (100%) | 5/5 (100%) | 126/126 (100.0%) |
| OLFX23 | 34/34 (100%) | 34/34 (100%) | 32/32 (100%) | 23/23 (100%) | 10/10 (100%) | 133/133 (100.0%) |
| OLFX24 | 35/35 (100%) | 35/35 (100%) | 27/27 (100%) | 18/18 (100%) | 3/3 (100%) | 118/118 (100.0%) |
| OLFX25 | 34/34 (100%) | 34/34 (100%) | 30/30 (100%) | 21/21 (100%) | 3/3 (100%) | 122/122 (100.0%) |
| OLFX26 | 745-tip Full 100% · Pocket 100% · Species/genus holdout 8/8 (100%) | | | | | 2/2 + 8/8 (100%) |
| OLFX27 | 35/35 (100%) | 35/35 (100%) | 29/29 (100%) | 21/21 (100%) | 7/8 (98.6%) | 127/128 (99.9%) |
| OLFX28 | 745-tip Full 100% · Pocket 97% · Species/genus/fam holdout 24/24 (100%) | | | | | 2/2 + 24/24 (100%) |
| OLFX29 | 33/33 (100%) | 33/33 (100%) | 23/30 (92.5%) | 13/21 (87.7%) | 3/3 (100%) | 105/120 (96.0%) |
| OLFX30 | 35/35 (100%) | 35/35 (100%) | 27/27 (100%) | 19/19 (100%) | 3/3 (100%) | 119/119 (100.0%) |
| OLFX31 | 34/34 (100%) | 34/34 (100%) | 31/31 (100%) | 23/23 (100%) | 6/6 (100%) | 128/128 (100.0%) |
| OLFX32 | 35/35 (100%) | 35/35 (100%) | 32/32 (100%) | 23/23 (100%) | 3/3 (100%) | 128/128 (100.0%) |
| OLFX33 | 34/34 (100%) | 34/34 (100%) | 10/10 (100%) | 9/9 (100%) | 7/7 (100%) | 94/94 (100.0%) |
| OLFX34 | 34/34 (100%) | 34/34 (100%) | 29/29 (100%) | 19/21 (99.0%) | 9/9 (100%) | 125/127 (99.8%) |
| OLFX35 | 34/35 (99.9%) | 35/35 (100%) | 31/32 (99.8%) | 20/23 (99.2%) | 7/9 (99.0%) | 127/134 (99.7%) |



**Figure S3 | Pocket-masked 745-tip C60-PMSF phylogeny, topological tests of GPR210D placement, and 139-tree subfamily stability.**

**a,** Root branch support across jawless (cyclostome) and jawed (gnathostome) vertebrates and topological tests of GPR210D sisterhood on the 745-tip maximum-likelihood (ML) reference phylogeny inferred under the site-heterogeneous LG+C60+F+G4 posterior mean site frequency (PMSF) mixture model. This substitution model combines the Le–Gascuel amino-acid matrix (LG), a 60-component empirical site-profile mixture (C60), empirical amino-acid frequencies (+F), and four discrete gamma rate categories (+G4). The left cladogram compares four branch-support metrics between the full seven-transmembrane (7TM) alignment (322 alignment columns, labeled F beside collapsed clade triangles; top black numbers) and the pocket-and-motif-masked scaffold alignment (252 columns after removing all 70 ligand-binding-pocket and activation-switch columns, labeled P beside collapsed triangles; bottom teal numbers). Support values are reported as SH-aLRT / aBayes / UFBoot / sCF, corresponding to the Shimodaira–Hasegawa approximate likelihood-ratio test (%), approximate Bayes posterior probability, 1,000-replicate ultrafast bootstrap (%), and site concordance factor (%). Collapsed triangles summarize Class A G protein-coupled receptor (GPCR) outgroups ($n = 7$), cyclostome GPR139/142 ($n = 2$), gnathostome GPR139 ($n = 18$) and GPR142 ($n = 18$), sea lamprey GPR210 ($n = 1$, grey diamond), chondrichthyan (Chond.) plus bony-vertebrate GPR210A, GPR210C, and GPR210B ($n = 17$ each), bony-vertebrate GPR210D ($n = 18$ tips across 6 lineages), and chondrichthyan OLFX ($n = 630$ tips across OLFX1–OLFX35 and unassigned OLFX0), with the shaded tan box highlighting the GPR210D + OLFX sister node. The right bar chart plots expected likelihood weights (c-ELW, horizontal axis) and 10,000-replicate resampling of estimated log-likelihoods (RELL) approximately unbiased test $p$-values ($p_{AU}$) evaluating all six candidate GPR210D placements (H1–H6) on the full (black), pocket-masked (emerald green), and fastevolving-site-stripped (255 columns, warm grey) alignments. The unconstrained ML placement H1 (GPR210D + OLFX) is supported across all three alignments ($p_{AU}$ = 0.938–0.975), whereas the pocket-masked scaffold alignment rejects all five alternative placements at $p_{AU} < 0.05$, including H2 (GPR210D grouped with GPR210A–C, $p_{AU} = 0.044$).

**b,** Subfamily concordance across the 35 OLFX subfamilies (P35; 627 assigned crown OLFX tips plus 3 unassigned OLFX0 tips) between the full 322-column tree (left, listing tip count $n$ and UFBoot %) and the pocket-masked 252-column tree (middle, listing pocket-masked core UFBoot %). Solid dark lines connect the 29 subfamilies that remain strictly monophyletic across every tip on both trees. Dashed crimson lines connect the 6 large subfamilies (OLFX12, OLFX13, OLFX14, OLFX20, OLFX23, and OLFX27) whose core clades remain monophyletic while 31 deep-stem peripheral tips in total shift among basal branches when pocket columns are stripped. Right horizontal bars ("Shared core retention (%)") report the proportion of full-tree tips retained within each strict pocket-masked core (596 of 627 assigned tips, 95.1% overall; retained/total counts are printed in crimson for the 6 clades with floating stem tips).

**c,** Subfamily monophyly across 139 perturbation LG+C60+F+G4 PMSF phylogenies, comprising 72 leave-one-family-out (LOFO) and clade-arrival-order jackknife trees (36 full, 36 pocket-masked), 55 physical tandem-array dropout trees (Array-Drop: 35 full, 20 pocket-masked, each removing entire multi-gene tandem arrays to control for local gene conversion), and 12 single-superorder trees, supplemented by species-, genus-, and family-holdout trees for the small multi-species clades OLFX26 and OLFX28. Top summary cards report recovery of GPR210D + OLFX sisterhood (139/139 trees), type-anchor core recovery (100.0%), zero artificial clade splits (0/795), and single-superorder full-alignment recovery (72/72). Matrix cells report strict core monophyly counts over all perturbation trees containing that clade, followed in parentheses by the mean core F1 score (harmonic mean of tip-membership precision and recall, %). Across all 4,016 clade evaluations, strict core monophyly reaches 98.8% (mean F1 = 99.8%) on full alignments and 96.9% (mean F1 = 99.5%) on pocket-masked alignments.

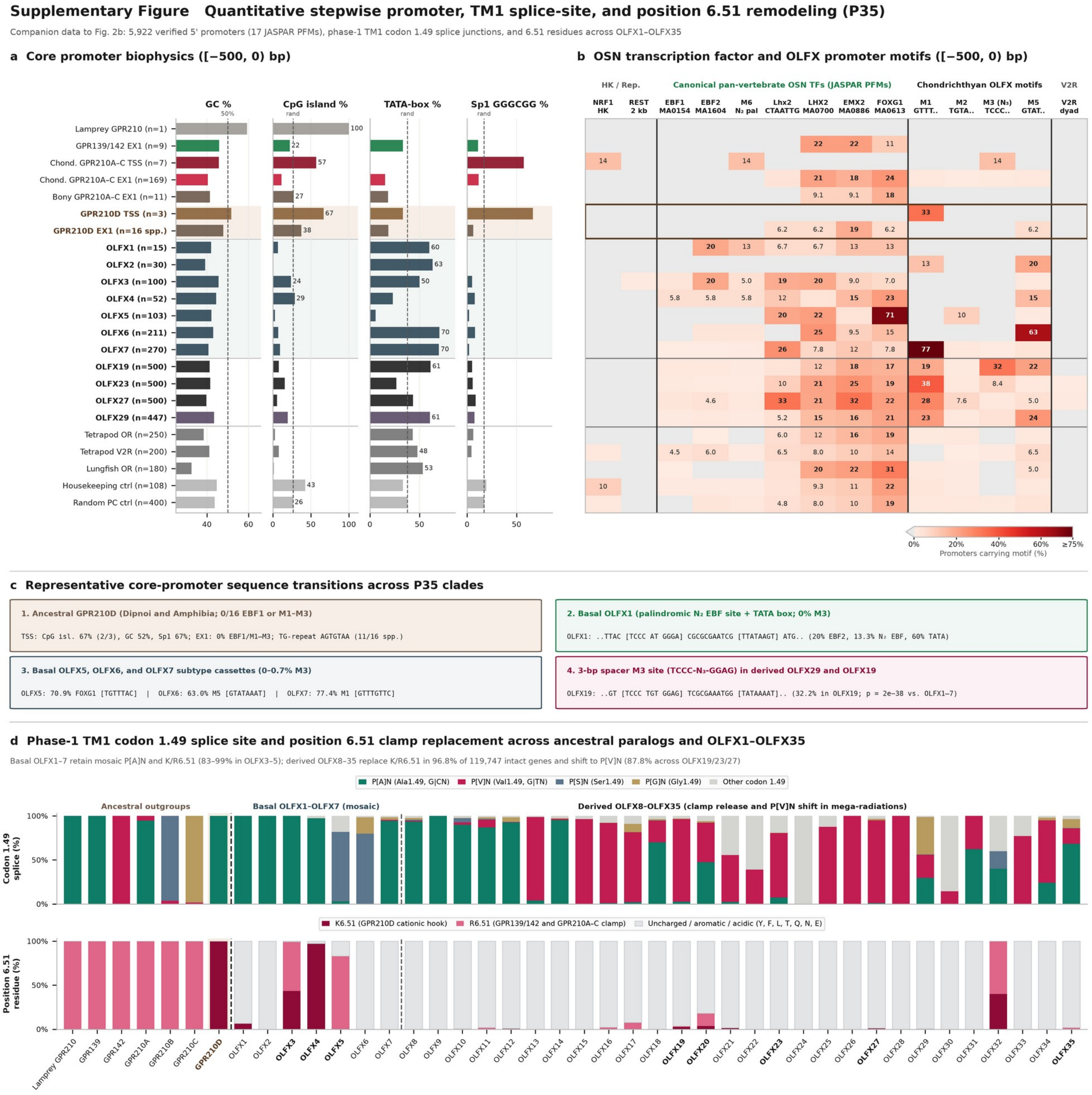



**Figure S4 | Stepwise remodeling of core promoters, phase-1 TM1 codon 1.49 splice junctions, and binding-pocket position 6.51 across GPR210D and OLFX1–OLFX35.**

**a,** Core promoter sequence composition across the 500 base pairs ([−500, 0) bp) upstream of verified 5' transcription start sites (TSS) or coding exon 1 (EX1) translation start codons across 5,922 promoters spanning 22 receptor and control cohorts ($n$ gives verified loci or species). Rows progress from sea lamprey GPR210, vertebrate GPR139/142, chondrichthyan (Chond.) and bony-vertebrate (Bony) GPR210A–C, and lobe-finned fish and amphibian (sarcopterygian) GPR210D (tan band) into basal OLFX1–OLFX7 (pale blue-grey band), derived expanded subfamilies OLFX19, OLFX23, OLFX27, and chimaera OLFX29 (from the 35-subfamily P35 partition), tetrapod odorant receptors (OR) and type-2 vomeronasal receptors (V2R), lungfish OR, housekeeping controls (Housekeeping ctrl), and random protein-coding controls (Random PC ctrl). Columns display mean guanine-cytosine content (GC %, dashed vertical line at 50%), cytosine-phosphate-guanine dinucleotide island prevalence (CpG island %), canonical TATA-box prevalence (TATA-box %), and Sp1 GC-box (GGGCGG) prevalence; vertical dashed lines labeled rand mark the random protein-coding baseline.

**b,** Percentage of [−500, 0) bp promoters carrying transcription factor (TF) binding motifs across the same 22 cohorts (white-to-red heatmap; integer percentages printed for major enrichments, with the two GPR210D cohorts outlined in brown). Columns are organized into four groups. First, housekeeping and neuronal repressor controls ("HK / Rep.") evaluate nuclear respiratory factor 1 (NRF1, housekeeping control HK) and RE1-silencing transcription factor (REST, scanned across 2 kilobases). Second, canonical vertebrate olfactory sensory neuron (OSN) TFs are scored with JASPAR position frequency matrices (JASPAR PFMs, labeled with JASPAR accession codes): early B-cell factors EBF1 (MA0154) and EBF2 (MA1604), the palindromic 2-bp-spacer EBF dimer motif M6 ($N_2$ pal), LIM-homeodomain factors Lhx2 (CTAATTG), LHX2 (MA0700), and EMX2 (MA0886), and forkhead factor FOXG1 (MA0613). Third, *de novo* discovered chondrichthyan OLFX promoter motifs include M1, M2, the 3-bp-spacer EBF-like motif M3 (TCCC-$N_3$-GGAG), and the extended TATA motif M5. The final column evaluates a V2R promoter dyad control.

**c,** Representative core-promoter sequence architectures across four evolutionary transitions: (1) ancestral sarcopterygian GPR210D in lungfish (Dipnoi) and amphibians (Amphibia), featuring CpG-island-rich GC/Sp1 promoters lacking EBF1 and M1–M3 motifs (0/16) and carrying a conserved TG-repeat AGTGTAA (11/16 species); (2) basal OLFX1, acquiring a palindromic 2-bp-spacer ($N_2$) EBF site paired with a canonical TATA box upstream of the ATG start codon (0% M3); (3) basal OLFX5, OLFX6, and OLFX7 subtype promoter cassettes enriched for FOXG1, M5, and M1 motifs (0–0.7% M3); and (4) emergence of the derived 3-bp-spacer M3 motif (TCCC-$N_3$-GGAG) in chimaera OLFX29 and elasmobranch OLFX19 (present in 32.2% of OLFX19 promoters; two-sided Fisher's exact test $p = 2 \times 10^{-38}$ versus basal OLFX1–OLFX7).

**d,** Stacked percentages across ancestral outgroups (lamprey GPR210, GPR139, GPR142, GPR210A–C, and GPR210D), basal OLFX1–OLFX7, and derived OLFX8–OLFX35 ($n = 119,747$ intact OLFX genes across screened assemblies) for two coupled coding-sequence transitions, indexed using Ballesteros–Weinstein Class A GPCR numbering (where the first number denotes transmembrane helix TM1–TM7 and .50 marks its most conserved reference residue). The upper plot ("Codon 1.49 splice (%)") tracks the encoded amino acid and phase-1 splice site splitting codon 1.49 after its first nucleotide in TM1: ancestral P[A]N (Ala1.49, G|CN splice junction, teal), derived P[V]N (Val1.49, G|TN, crimson; reaching 87.8% across OLFX19, OLFX23, and OLFX27), P[S]N (Ser1.49, slate blue-grey), P[G]N (Gly1.49, warm sand), and other codon 1.49 residues (light grey). The lower plot ("Position 6.51 residue (%)") tracks retention versus replacement of the ancestral basic residue in the upper TM6 binding pocket: K6.51 lysine (deep maroon, labeled GPR210D cationic hook), R6.51 arginine (rose pink, labeled GPR139/142 and GPR210A–C clamp for its carboxylate-coordinating side chain), and uncharged, aromatic, or acidic replacements (Y, F, L, T, Q, N, or E; light grey, reaching 96.8% across derived OLFX8–OLFX35).

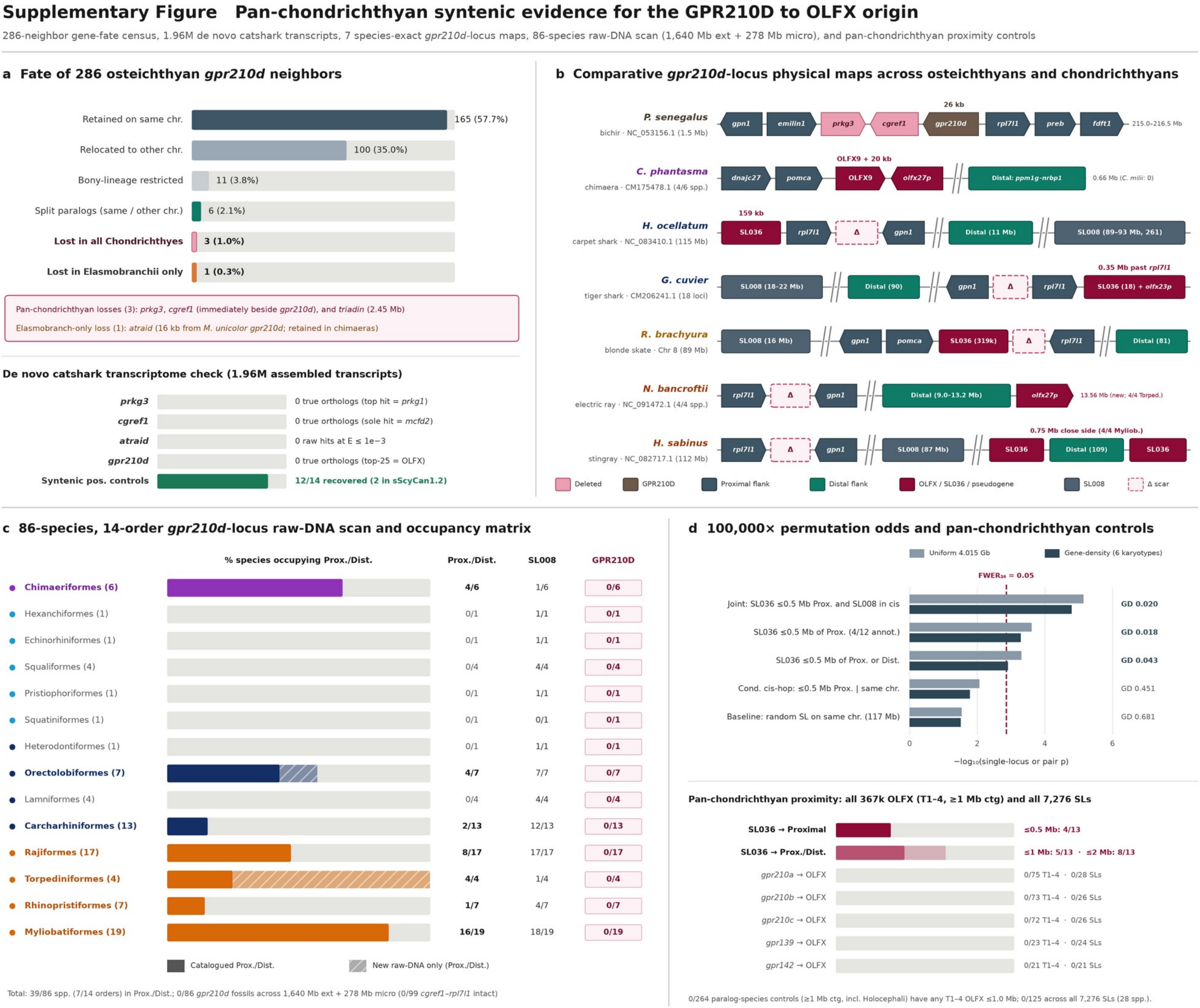


**Figure S5 | Pan-chondrichthyan syntenic, transcriptomic, and raw-DNA evidence for the origin of OLFX at the ancestral *gpr210d* locus.**

**a,** Evolutionary fate of all 286 bony-vertebrate (osteichthyan) protein-coding neighbor genes syntenic with *gpr210d* on the ancestral jawed-vertebrate chromosome, paired with an independent catshark transcriptome check. Upper horizontal bars classify all 286 neighbor orthogroups across chondrichthyan genomes into genes retained on the homologous chromosome, relocated to other chromosomes, restricted to bony vertebrates, split across chromosomes, lost in all Chondrichthyes (3 genes), or lost specifically in Elasmobranchii (sharks, skates, and rays) while retained in chimaeras (1 gene). As summarized in the pink callout box, two of the three pan-chondrichthyan losses (*prkg3* and *cgref1*) sit immediately adjacent to *gpr210d* in bony vertebrates alongside *triadin* 2.45 megabases (Mb) away, and the single elasmobranch-specific loss (*atraid*) lies 16 kilobases (kb) from *gpr210d* in the caecilian amphibian *Microcaecilia unicolor*. Lower bars ("De novo catshark transcriptome check") search 1.96 million *de novo* assembled multi-tissue transcripts from small-spotted catshark (*Scyliorhinus canicula*) using the Basic Local Alignment Search Tool (BLAST) to test whether these genes persist in unsequenced assembly gaps: zero true orthologs are detected for *prkg3* (top hit is paralog *prkg1*), *cgref1* (sole hit is *mcfd2*), *atraid* (zero raw hits at expectation threshold $E \leq 1 \times 10^{-3}$), or *gpr210d* (all top 25 hits are crown OLFX transcripts), whereas 12 of 14 flanking syntenic positive-control genes are recovered in the transcriptome and the remaining 2 are present in reference genome assembly sScyCan1.2.

**b,** Comparative schematic maps of the *gpr210d* chromosomal neighborhood in a basal bony fish, the bichir *Polypterus senegalus*, and six cartilaginous fishes: chimaera *Chimaera phantasma* (shared by 4 of 6 chimaera species, with 0 local copies in *Callorhinchus milii*), carpet shark *Hemiscyllium ocellatum*, tiger shark *Galeocerdo cuvier*, blonde skate *Raja brachyura*, electric ray *Narcine bancroftii* (shared by 4 of 4 Torpediniformes), and Atlantic stingray *Hypanus sabinus* (shared by 4 of 4 Myliobatiformes). Double slashes (//) denote long intrachromosomal intervals not drawn to scale, with physical distances and intervening gene counts indicated. Colored blocks distinguish bony-fish *gpr210d* (GPR210D, brown), deleted immediate neighbors *prkg3* and *cgref1* (pink), the elasmobranch micro-deletion scar (Δ scar, dashed pink box between conserved proximal flanking markers *gpn1* and *rpl7l1*, dark slate-blue, shown alongside markers *emilin1*, *preb*, *fdft1*, *dnajc27*, and *pomca*), the conserved distal syntenic block (Distal flank, emerald green, such as *ppm1g–nrbp1*), local OLFX loci including conserved syntenic locus SL036, clade OLFX9, and pseudogenes *olfx27p* and *olfx23p* (deep crimson), and cis-linked syntenic locus SL008 on the same chromosome (grey-blue).

**c,** Six-frame translated raw-DNA scan across 86 chondrichthyan species spanning all 14 taxonomic orders, covering 1,640 Mb of extended chromosomal windows (ext) and 278 Mb of immediate micro-syntenic windows (micro), with all 99 screened assemblies lacking an intact *cgref1–rpl7l1* interval (0/99). Horizontal bars colored by superorder report the percentage of species per order carrying OLFX genes or pseudogenes adjacent to the proximal or distal *gpr210d* flanking anchors (Prox./Dist.), separating previously catalogued loci (solid fill) from additional degraded remnants detected only by raw-DNA translation (diagonal hatching; 39/86 species across 7/14 orders overall). Columns on the right list per-order species fractions for Prox./Dist. OLFX occupancy, cis-linked SL008 occupancy, and *gpr210d* coding or pseudogene remnants (GPR210D, 0/86 across every order).

**d,** Upper bar chart: 100,000-iteration chromosomal permutation tests ($-\log_{10} p$ on the horizontal axis) evaluating whether proximity of OLFX syntenic locus SL036 and cis-linked SL008 to the *gpr210d* deletion scar could arise by chance under a uniform 4.015-gigabase (Gb) genome null (light grey-blue bars) or an empirical gene-density (GD) null across six chromosome-level chondrichthyan karyotypes (dark slate bars). The vertical dashed crimson line marks the family-wise error rate cutoff ($\text{FWER}_{36} \approx 0.05$) corrected across 36 tested ancestral loci, with $\text{FWER}_{36}$-adjusted GD $p$-values printed at right (annot., annotated species; Cond. cis-hop, conditional probability of landing within 0.5 Mb of the proximal flank given location on the same 117 Mb chromosome). Lower bar chart ("Pan-chondrichthyan proximity"): proximity of SL036 to the *gpr210d* flanks compared against negative-control audits across all 367,279 catalogued OLFX loci (Tiers 1–4, labeled T1–4, on contigs ≥ 1 Mb, labeled ctg) and all 7,276 species-by-syntenic-locus instances (SLs across 28 anchor-mapped species) surrounding the single-copy paralogs *gpr210a*, *gpr210b*, *gpr210c*, *gpr139*, and *gpr142*, none of which carry any OLFX locus within 1.0 Mb (0/264 paralog-species instances).

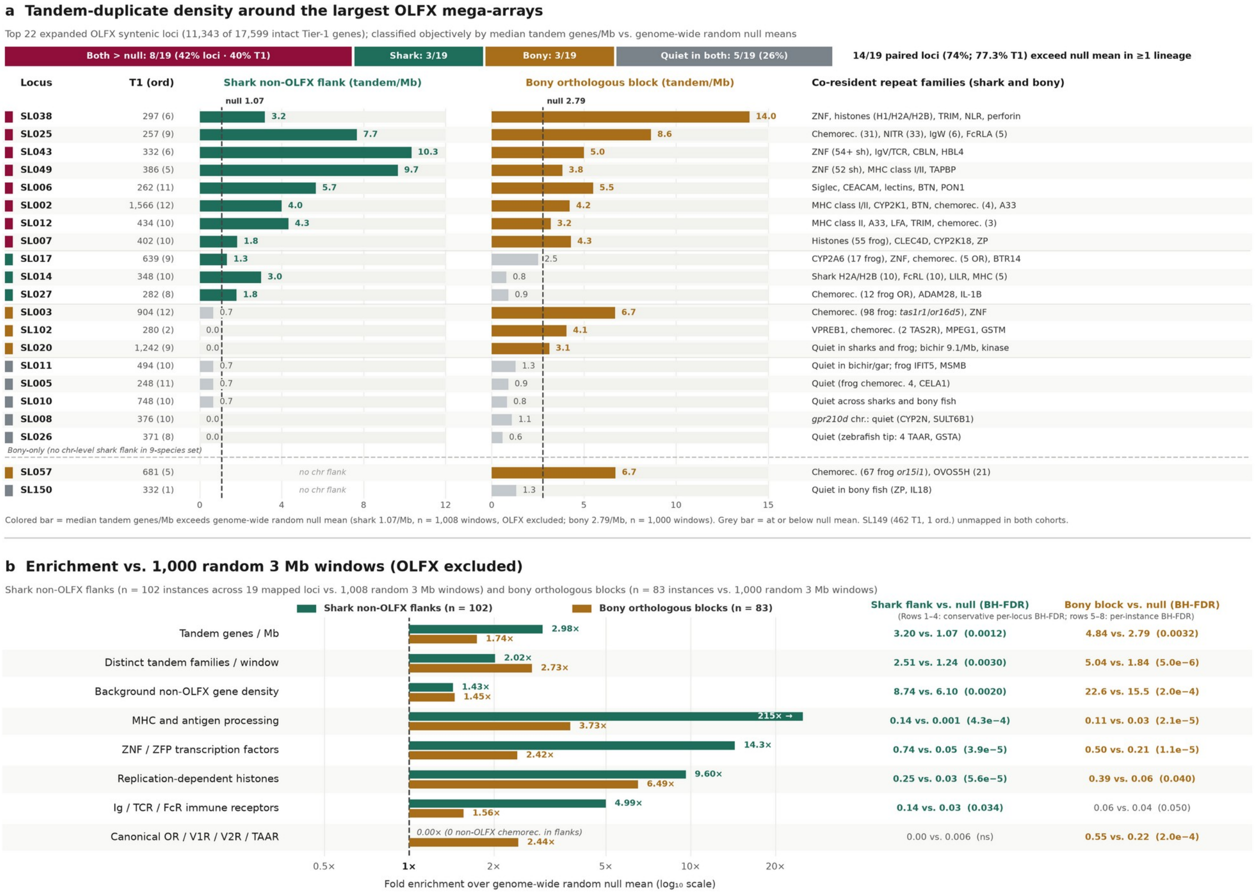


**Figure S6 | Non-OLFX tandem-duplicate density and repeat-family enrichment surrounding the largest OLFX mega-arrays.**

**a,** Local tandem-duplicate density of non-OLFX background genes in 3 megabase (Mb) windows flanking the 22 largest expanded OLFX conserved syntenic loci (SLs), which together house 11,343 of 17,599 SL-mapped Tier 1 (T1) intact OLFX genes; one shark-only locus unmapped in both chromosome cohorts (SL149, 462 intact genes in 1 order) is noted in the footer. For each SL, columns list its mapped intact OLFX gene count and number of occupied chondrichthyan orders ("T1 (ord)"), median non-OLFX tandem-duplicate density in tandem genes per Mb (tandem/Mb) across nine chromosome-level shark genomes ("Shark non-OLFX flank", vertical dashed line at the random null mean of 1.07 tandem/Mb across 1,008 random 3 Mb windows excluding OLFX), median tandem-duplicate density across the orthologous bony-vertebrate syntenic blocks in bichir, spotted gar, zebrafish, and *Xenopus* frog ("Bony orthologous block", vertical dashed line at the random null mean of 2.79 tandem/Mb across 1,000 random 3 Mb windows), and co-resident tandem-duplicated gene families (sh denotes shark copies). Colored bars exceed the lineage random null mean, whereas light-grey bars lie at or below the null mean ("no chr flank" marks batoid-restricted loci SL057 and SL150, which have no occupied flank in the nine-shark cohort). The top summary ribbon and left color tags classify the 19 paired shark-and-bony loci into conserved pan-vertebrate tandem-duplication hotspots exceeding the null in both lineages ("Both > null", 8/19 loci, deep crimson), shark-only hotspots (3/19, slate-teal), bony-only hotspots (3/19, bronze-ochre), and quiet neighborhoods in both lineages (5/19, including SL008 on the ancestral *gpr210d* chromosome; grey).

Co-resident gene family abbreviations in **a**: A33, zinc-binding protein A33; ADAM28, disintegrin and metalloproteinase domain-containing protein 28; BTN, butyrophilin; BTR14, bloodthirsty-related TRIM protein 14; CBLN, cerebellin; CEACAM, carcinoembryonic antigen-related cell adhesion molecules; CELA1, chymotrypsin-like elastase 1; Chemorec., non-OLFX chemoreceptors (OR, odorant receptors such as *or16d5* and *or15i1*; TAAR, trace amine-associated receptors; TAS2R and *tas1r1*, taste receptors); CLEC4D, C-type lectin domain family 4 member D; CYP (CYP2K1, CYP2K18, CYP2A6, CYP2N), cytochrome P450 monooxygenases; FcRL and FcRLA, Fc receptor-like proteins; GSTA and GSTM, glutathione S-transferases alpha and mu; H1, H2A, and H2B, histones; HBL4, hexose-binding lectin 4; IFIT5, interferon-induced protein with tetratricopeptide repeats 5; IgV and IgW, immunoglobulin variable and W domains; IL-1B and IL18, interleukins 1 beta and 18; LFA, lymphocyte function-associated antigen; LILR, leukocyte immunoglobulin-like receptors; MHC, major histocompatibility complex; MPEG1, macrophage-expressed gene 1 (perforin-2); MSMB, microseminoprotein beta; NITR, novel immune-type receptors; NLR, nucleotide-binding oligomerization domain-like receptors; OVOS5H, ovostatin homolog; PON1, paraoxonase 1; Siglec, sialic acid-binding immunoglobulin-type lectins; SULT6B1, sulfotransferase family 6B member 1; TAPBP, tapasin (TAP-binding protein); TCR, T-cell receptors; TRIM, tripartite motif proteins; VPREB1, pre-B lymphocyte protein 1; ZNF, zinc-finger proteins; ZP, zona pellucida glycoproteins.

**b,** Fold enrichment (base-10 logarithmic horizontal axis; vertical dashed line at 1× genome-wide random expectation) of non-OLFX genomic features across all 102 shark flanking instances ($n = 102$ across the 19 mapped SLs versus 1,008 random 3 Mb windows, slate-teal bars) and all 83 bony-vertebrate orthologous block instances ($n = 83$ versus 1,000 random 3 Mb windows, bronze-ochre bars). Aligned columns on the right report the observed mean versus random null mean and Benjamini–Hochberg false discovery rate (BH-FDR) adjusted $p$-values in parentheses (conservative per-locus BH-FDR for rows 1–4 and per-instance BH-FDR for gene-family counts in rows 5–8; ns, not significant; right-pointing arrow marks 215× MHC enrichment in shark flanks). Canonical non-OLFX chemoreceptor families (OR, type-1 vomeronasal V1R, type-2 vomeronasal V2R, and TAAR) show 0.00× enrichment (zero genes) in shark OLFX flanks despite 2.44× enrichment in the orthologous bony-vertebrate blocks.

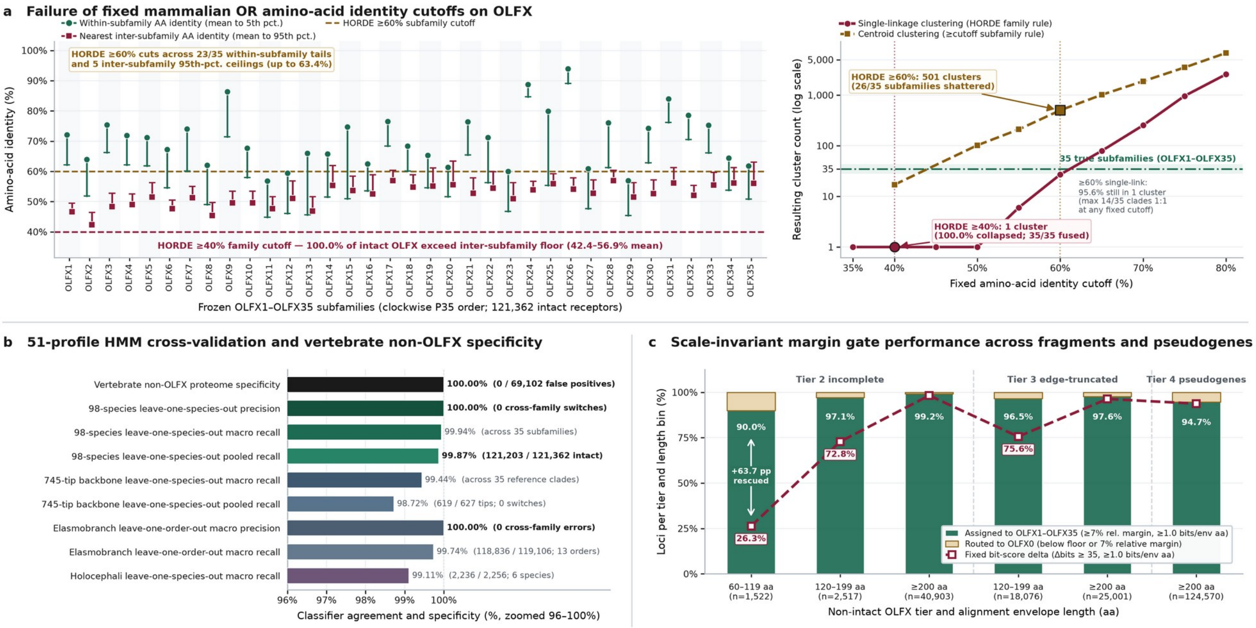


**Figure S7 | Failure of fixed mammalian odorant-receptor identity cutoffs on OLFX and cross-validation benchmarks of the 51-profile HMM nomenclature classifier.**

**a,** Evaluation of fixed amino-acid (AA) sequence-identity cutoffs used in the mammalian Human Olfactory Data Explorer (HORDE: ≥ 40% identity for family assignment and ≥ 60% for subfamily assignment) across all 121,362 intact OLFX receptors from 98 OLFX-bearing chondrichthyan assemblies, measured on the 322-column seven-transmembrane core across the 35 monophyletic subfamilies (OLFX1–OLFX35, in clockwise P35 phylogenetic order). Left: within-subfamily pairwise AA identity (emerald green circles mark the subfamily mean; downward whiskers reach the 5th percentile) plotted beside nearest inter-subfamily AA identity (crimson squares mark the mean identity to the closest sister subfamily; upward whiskers reach the 95th percentile). The HORDE ≥ 60% subfamily cutoff (dashed brown line) cuts through the lower tails of 23 of 35 subfamilies while 5 inter-subfamily 95th-percentile ceilings exceed 60%, and 100.0% of intact OLFX receptors exceed the HORDE ≥ 40% family cutoff (dashed crimson line). Right: resulting cluster count (logarithmic vertical axis) across fixed AA-identity cutoffs from 35% to 80% under single-linkage clustering (HORDE family rule, solid crimson curve, where ≥ 40% fuses all 35 subfamilies into a single cluster) and centroid clustering (≥ cutoff subfamily rule, dashed brown curve, where ≥ 60% fragments 26 of 35 subfamilies into 501 clusters), compared against the 35 true phylogenetic subfamilies (horizontal green dash-dotted reference line).

**b,** Cross-validation agreement and outgroup specificity of the 51-profile hidden Markov model (HMM) OLFX v1.0.0 classifier (horizontal axis zoomed to 96–100%; 51 profile HMMs represent the 35 subfamilies by subdividing deep multi-lineage subfamilies into lineage-specific profiles). Horizontal bars evaluate specificity across 69,102 non-OLFX vertebrate proteins (100.00%, zero false positives) alongside leave-one-species-out and leave-one-order-out cross-validation precision (100.00%, zero cross-subfamily switches) and unweighted macro-average or pooled recall across all 98 chondrichthyan assemblies (99.94% macro and 99.87% pooled recall across 121,362 intact receptors), the 745-tip phylogenetic reference backbone (99.44% macro and 98.72% pooled recall), 13 elasmobranch orders (99.74%), and 6 chimaera species in Holocephali (99.11%).

**c,** Subfamily assignment rates across non-intact OLFX genomic loci stratified by quality tier and HMM alignment envelope (env) length in amino acids (aa): Tier 2 incomplete unlinked single-exon calls (60–119, 120–199, and ≥ 200 aa), Tier 3 contig-edge-truncated fragments (120–199 and ≥ 200 aa), and Tier 4 pseudogenes (≥ 200 aa). Stacked bars show the percentage of loci assigned to OLFX1–OLFX35 under the scale-invariant classifier gate (requiring alignment bit-score density ≥ 1.0 bits/env aa and a ≥ 7% relative bit-score margin over the runner-up subfamily; emerald green) versus routed to unassigned OLFX0 (tan). The overlaid dashed crimson curve with open squares shows assignment rates under a conventional length-dependent fixed bit-score difference (Δbits ≥ 35 with ≥ 1.0 bits/env aa), which drops to 26.3% on short 60–119 aa fragments compared with 90.0% under the relative-margin gate (+63.7 percentage points, labeled pp, rescued).

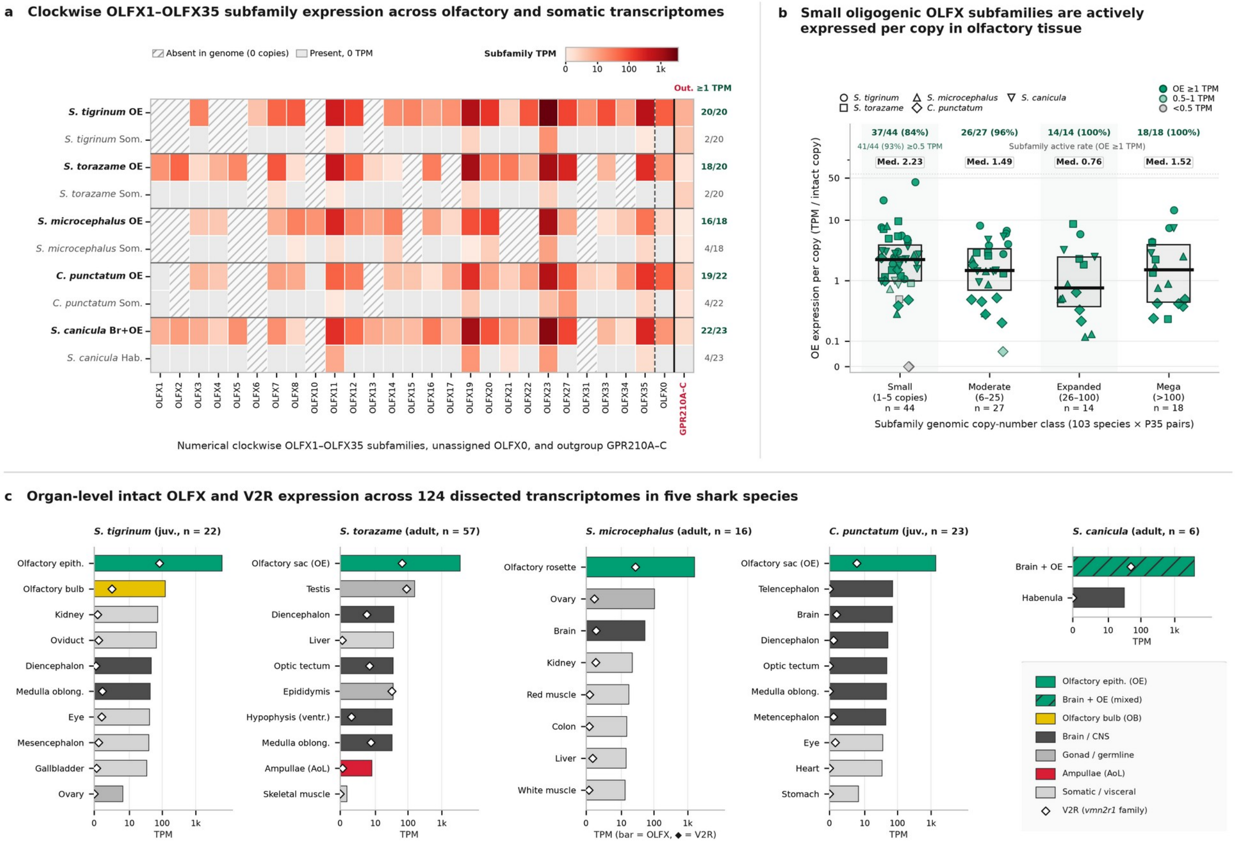


**Figure S8 | Subfamily-wide olfactory expression, per-copy activity of small oligogenic clades, and organ-level OLFX specificity across 124 public shark transcriptomes.**

**a,** Subfamily-level bulk RNA sequencing (RNA-seq) expression across all 26 shark-present subfamilies among OLFX1–OLFX35 (ordered clockwise around the P35 reference phylogeny), unassigned intact OLFX0, and single-copy ancestral outgroup GPR210A–C (Out.) across paired olfactory and non-olfactory baseline transcriptomes in five shark species. Expression is quantified strictly on intact Tier 1 coding receptors in transcripts per million (TPM) and shaded on a logarithmic white-to-red scale from 0 to over 1,000 TPM. Paired rows compare dissected olfactory epithelium (OE: olfactory epithelium, olfactory sac, or olfactory rosette) against median non-olfactory somatic tissues (Som.) in zebra shark *Stegostoma tigrinum*, cloudy catshark *Scyliorhinus torazame*, Greenland shark *Somniosus microcephalus*, and brownbanded bamboo shark *Chiloscyllium punctatum*, and mixed adult brain-plus-olfactory-epithelium (Br+OE) against pure-brain habenula (Hab.) in small-spotted catshark *Scyliorhinus canicula*. Diagonal-hatched cells denote subfamilies absent from that species' genome assembly (0 genomic copies), distinguishing genomic absence from transcriptionally silent present subfamilies (solid light grey, 0 TPM). Fractions at right ($\geq 1$ TPM) report the number of genomically present OLFX1–OLFX35 subfamilies expressed at $\geq 1$ TPM.

**b,** Per-copy olfactory expression (TPM per intact genomic copy, logarithmic vertical axis with zero floor) across all 103 genomically present species-by-subfamily pairs (103 species × P35 pairs across the five shark species), grouped into four genomic copy-number classes: small oligogenic subfamilies (1–5 copies, $n = 44$), moderate (6–25 copies, $n = 27$), expanded (26–100 copies, $n = 14$), and mega-expanded ($> 100$ copies, $n = 18$). Marker shapes denote species and fill colors indicate total subfamily expression in olfactory tissue (emerald green, $\geq 1$ TPM; pale green, 0.5–1 TPM; grey, $< 0.5$ TPM). Shaded boxes and thick horizontal black bars mark the interquartile range (25th–75th percentiles) and class median, with active subfamily fractions printed above each column.

**c,** Organ-level summed intact OLFX expression (horizontal bars, logarithmic TPM scale) and type-2 vomeronasal receptor expression (V2R, *vmn2r1* gene family; overlaid white diamonds) across 124 quality-filtered public dissected transcriptomes in juvenile *S. tigrinum* ($n = 22$ organs), adult *S. torazame* ($n = 57$ organs), adult *S. microcephalus* ($n = 16$ animal-by-organ libraries across 8 organs), juvenile *C. punctatum* ($n = 23$ organs), and adult *S. canicula* ($n = 6$ libraries: 3 Brain + OE and 3 pure Habenula). For species with more than 10 sampled organs, the highest-expressing tissues alongside electroreceptor ampullae of Lorenzini (AoL) and representative low-expressing somatic organs are shown. Bar colors indicate anatomical category: emerald green, pure olfactory epithelium (OE); green-and-charcoal stripes, mixed Brain + OE; gold, olfactory bulb (OB); dark charcoal, brain and central nervous system (CNS, including diencephalon, medulla oblongata, mesencephalon, optic tectum, ventral hypophysis, telencephalon, metencephalon, and habenula); medium grey, gonad and germline; crimson, electroreceptor ampullae (AoL); light grey, somatic and visceral organs.

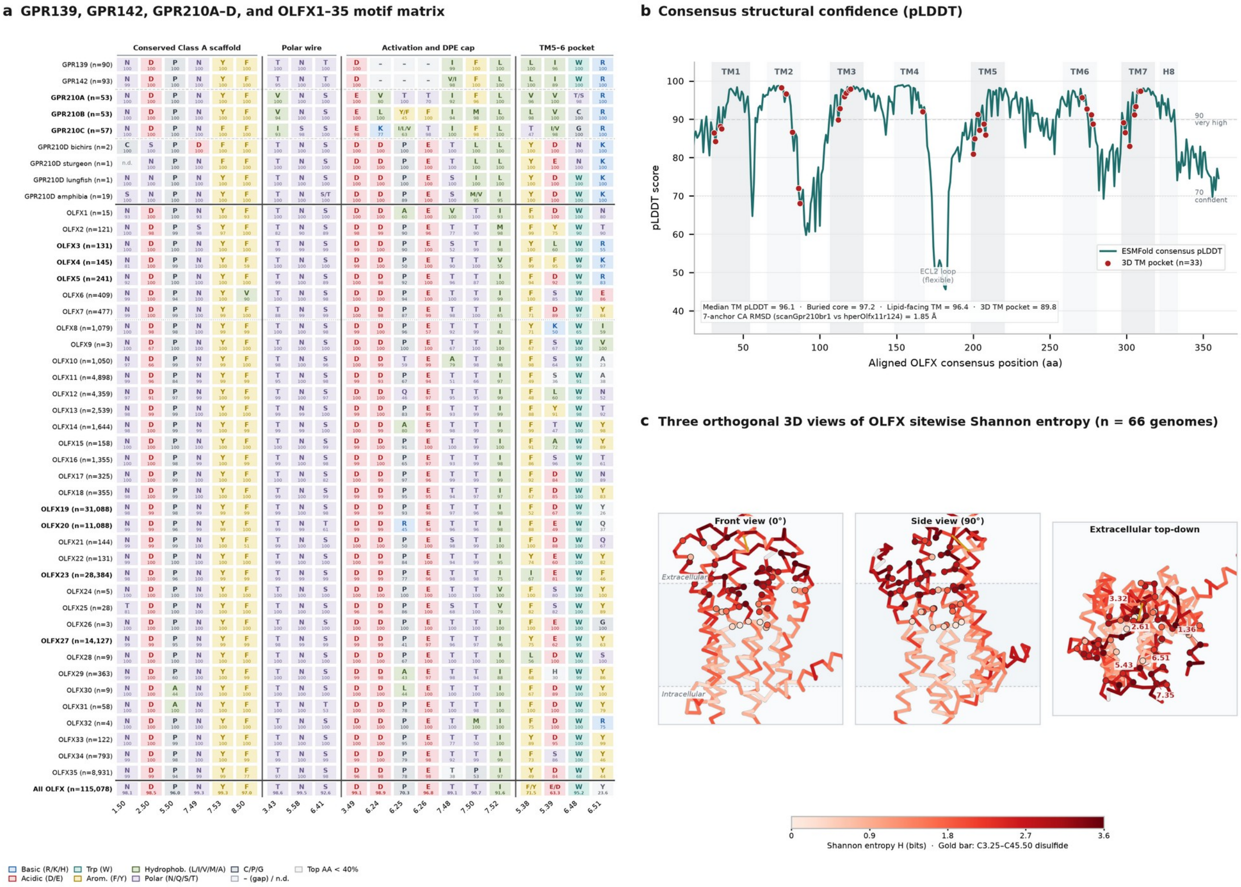



**a GPR139, GPR142, GPR210A–D, and OLFX1–35 motif matrix**

| | Conserved Class A scaffold | | | | | | Polar wire | | | Activation and DPE cap | | | | | | | TM5–6 pocket | | | |
|---|---|---|---|---|---|---|---|---|---|---|---|---|---|---|---|---|---|---|---|---|
| | 1.50 | 2.50 | 5.50 | 7.49 | 7.53 | 8.50 | 3.43 | 5.58 | 6.41 | 3.49 | 6.24 | 6.25 | 6.26 | 7.48 | 7.50 | 7.52 | 5.38 | 5.39 | 6.48 | 6.51 |
| GPR139 (n=90) | N 100 | D 100 | P 100 | N 100 | Y 100 | F 100 | T 100 | N 100 | T 100 | D 100 | – | – | – | I 99 | F 100 | L 100 | L 100 | I 96 | W 100 | R 100 |
| GPR142 (n=93) | N 99 | D 100 | P 100 | N 100 | Y 100 | F 100 | T 95 | N 100 | T 100 | D 100 | – | – | – | V/I 98 | F 100 | L 100 | L 100 | I 89 | W 100 | R 100 |
| **GPR210A (n=53)** | N 100 | D 100 | P 100 | N 100 | Y 100 | F 100 | V 100 | N 100 | S 100 | E 100 | V 80 | T 100 | T 70 | I 92 | F 96 | L 100 | V 96 | V 100 | T/S 98 | R 100 |
| **GPR210B (n=53)** | N 100 | D 100 | P 100 | N 100 | Y 100 | F 100 | V 94 | N 100 | S 100 | E 100 | L 100 | Y/F 45 | F 100 | I 94 | M 98 | L 100 | L 98 | V 100 | C 100 | R 100 |
| **GPR210C (n=57)** | N 100 | D 100 | P 100 | N 100 | F 100 | F 100 | I 93 | S 98 | S 100 | E 98 | K 77 | I/L/V 63 | T 98 | I 100 | F 98 | L 100 | T 47 | I/V 98 | G 100 | R 100 |
| GPR210D bichirs (n=2) | C 100 | S 100 | P 100 | D 100 | F 100 | F 100 | T 100 | N 100 | S 100 | D 100 | D 100 | P 100 | E 100 | T 100 | L 100 | L 100 | Y 100 | D 100 | N 100 | K 100 |
| GPR210D sturgeon (n=1) | n.d. | N 100 | P 100 | N 100 | F 100 | F 100 | T 100 | N 100 | S 100 | D 100 | D 100 | P 100 | E 100 | T 100 | L 100 | L 100 | Y 100 | E 100 | N 100 | K 100 |
| GPR210D lungfish (n=1) | N 100 | N 100 | P 100 | N 100 | Y 100 | F 100 | T 100 | N 100 | S 100 | D 100 | D 100 | P 100 | E 100 | S 100 | I 100 | L 100 | Y 100 | D 100 | W 100 | K 100 |
| GPR210D amphibia (n=19) | S 100 | N 100 | P 100 | N 100 | Y 100 | F 100 | T 100 | N 100 | S/T 100 | D 100 | D 100 | P 89 | E 100 | S 100 | M/V 95 | I 95 | Y 100 | D 100 | W 100 | K 100 |
| OLFX1 (n=15) | N 93 | D 100 | P 100 | N 93 | Y 100 | F 93 | T 100 | N 100 | S 100 | D 100 | D 100 | A 60 | E 100 | V 100 | T 100 | I 93 | F 93 | D 100 | W 100 | N 80 |
| OLFX2 (n=121) | N 100 | D 98 | P 99 | S 98 | Y 97 | F 100 | T 82 | N 90 | S 89 | D 98 | D 99 | P 90 | E 96 | T 77 | T 90 | M 98 | F 99 | Y 75 | W 90 | T 90 |
| **OLFX3 (n=131)** | N 100 | D 100 | P 100 | N 100 | Y 100 | F 100 | T 99 | N 99 | S 99 | D 99 | D 100 | P 90 | E 100 | S 52 | T 99 | I 98 | Y 100 | L 60 | W 100 | R 55 |
| **OLFX4 (n=145)** | N 81 | D 100 | P 99 | N 100 | Y 100 | F 59 | T 100 | N 100 | S 100 | D 99 | D 100 | P 50 | E 100 | T 90 | T 100 | V 55 | F 99 | F 95 | W 99 | K 97 |
| **OLFX5 (n=241)** | N 92 | D 100 | P 100 | N 100 | Y 100 | F 100 | T 99 | N 100 | S 89 | D 100 | D 98 | P 92 | E 100 | T 96 | T 87 | I 100 | F 94 | D 92 | W 99 | R 83 |
| OLFX6 (n=409) | N 99 | D 100 | P 94 | N 100 | Y 100 | V 90 | T 100 | N 100 | S 98 | D 100 | D 100 | P 94 | E 100 | T 100 | T 99 | I 99 | F 100 | S 85 | W 100 | E 86 |
| OLFX7 (n=477) | N 99 | D 100 | P 99 | N 100 | Y 99 | F 100 | T 88 | N 99 | S 99 | D 100 | D 98 | P 87 | E 99 | T 98 | T 100 | I 65 | F 71 | D 89 | W 97 | Y 84 |
| OLFX8 (n=1,079) | N 100 | D 98 | P 98 | N 100 | Y 99 | F 99 | T 100 | N 100 | S 98 | D 99 | D 100 | P 96 | E 57 | T 92 | T 99 | I 82 | Y 71 | K 50 | W 65 | I 59 |
| OLFX9 (n=3) | N 100 | D 67 | P 100 | N 100 | Y 100 | F 100 | T 100 | N 100 | S 100 | D 100 | D 100 | P 100 | E 100 | T 67 | T 100 | I 100 | F 67 | S 67 | W 100 | V 100 |
| OLFX10 (n=1,050) | N 97 | D 66 | P 99 | N 97 | Y 99 | F 100 | T 98 | N 100 | S 96 | D 100 | D 99 | T 59 | E 99 | A 79 | T 98 | I 98 | F 98 | S 64 | W 93 | A 23 |
| OLFX11 (n=4,898) | N 99 | D 96 | P 84 | N 99 | Y 99 | F 99 | T 95 | N 100 | S 98 | D 99 | D 93 | P 67 | E 94 | T 51 | T 66 | I 97 | F 49 | S 36 | W 91 | A 38 |
| OLFX12 (n=4,359) | N 97 | D 91 | P 97 | N 99 | Y 100 | F 99 | T 99 | N 100 | S 97 | D 100 | D 100 | Q 46 | E 97 | T 95 | T 95 | I 99 | F 48 | L 60 | W 99 | N 52 |
| OLFX13 (n=2,539) | N 98 | D 99 | P 99 | N 100 | Y 100 | F 100 | T 99 | N 99 | S 100 | D 99 | D 100 | P 83 | E 99 | T 93 | T 99 | I 99 | F 88 | Y 91 | W 98 | T 92 |
| OLFX14 (n=1,644) | N 98 | D 100 | P 99 | N 99 | Y 100 | F 99 | T 99 | N 99 | S 100 | D 100 | D 99 | A 80 | E 99 | T 98 | T 99 | I 99 | F 99 | T 47 | W 100 | Y 98 |
| OLFX15 (n=158) | N 100 | D 100 | P 100 | N 100 | Y 100 | F 100 | T 100 | N 100 | S 99 | D 99 | D 100 | P 91 | E 100 | T 100 | T 99 | I 100 | F 91 | A 72 | W 99 | Y 89 |
| OLFX16 (n=1,355) | N 100 | D 100 | P 98 | N 99 | Y 100 | F 99 | T 99 | N 100 | S 98 | D 99 | D 100 | P 65 | E 97 | T 93 | T 99 | I 98 | F 86 | S 96 | W 99 | T 61 |
| OLFX17 (n=325) | N 100 | D 100 | P 99 | N 100 | Y 100 | F 100 | T 100 | N 100 | S 82 | D 100 | D 99 | P 97 | E 96 | T 99 | T 99 | I 99 | F 92 | D 84 | W 100 | N 89 |
| OLFX18 (n=355) | N 98 | D 100 | P 99 | N 100 | Y 100 | F 100 | T 99 | N 100 | S 99 | D 99 | D 99 | P 95 | E 95 | T 94 | T 97 | I 97 | F 67 | D 85 | W 100 | Y 83 |
| **OLFX19 (n=31,088)** | N 98 | D 99 | P 98 | N 99 | Y 99 | F 99 | T 99 | N 100 | S 98 | D 99 | D 99 | P 93 | E 98 | T 97 | T 96 | I 98 | F 52 | D 67 | W 99 | Y 26 |
| **OLFX20 (n=11,088)** | N 99 | D 99 | P 96 | N 99 | Y 99 | F 100 | T 99 | N 99 | T 61 | D 99 | D 99 | R 45 | E 94 | T 96 | T 96 | I 98 | F 88 | E 49 | W 98 | Q 37 |
| OLFX21 (n=144) | N 99 | D 99 | P 99 | N 100 | Y 100 | F 51 | T 99 | N 100 | S 100 | D 100 | D 100 | P 50 | E 100 | S 98 | T 99 | I 100 | F 100 | D 88 | W 100 | Q 67 |
| OLFX22 (n=131) | N 99 | D 100 | P 100 | N 100 | Y 100 | F 100 | T 99 | N 100 | S 100 | D 100 | D 99 | P 84 | E 100 | T 94 | T 99 | I 95 | Y 74 | E 60 | W 100 | Y 82 |
| **OLFX23 (n=28,384)** | N 98 | D 100 | P 96 | N 100 | Y 99 | F 99 | T 99 | N 99 | S 99 | D 99 | D 99 | P 77 | E 96 | T 98 | T 98 | I 75 | I 67 | E 81 | W 99 | F 46 |
| OLFX24 (n=5) | N 100 | D 100 | P 100 | N 100 | Y 100 | F 100 | T 100 | N 100 | S 100 | D 100 | D 100 | P 100 | E 100 | T 100 | T 100 | V 100 | F 100 | S 80 | W 100 | Y 100 |
| OLFX25 (n=28) | T 81 | D 100 | P 100 | N 100 | Y 100 | F 100 | T 100 | N 100 | S 100 | D 96 | D 96 | P 86 | E 100 | S 68 | T 100 | V 79 | F 82 | S 82 | W 100 | Y 89 |
| OLFX26 (n=3) | N 100 | D 100 | P 100 | N 100 | Y 100 | F 100 | T 100 | N 100 | S 100 | D 100 | D 100 | P 100 | E 100 | T 100 | T 100 | I 100 | F 100 | E 100 | W 100 | G 100 |
| **OLFX27 (n=14,127)** | N 99 | D 99 | P 95 | N 99 | Y 99 | F 99 | T 98 | N 99 | S 99 | D 99 | D 99 | P 41 | E 97 | T 96 | T 97 | I 96 | Y 75 | E 62 | W 95 | Y 63 |
| OLFX28 (n=9) | N 100 | D 100 | P 100 | N 100 | Y 100 | F 100 | T 100 | N 100 | S 100 | D 100 | D 100 | P 67 | E 100 | T 100 | T 100 | I 100 | L 56 | D 100 | W 100 | S 100 |
| OLFX29 (n=363) | N 99 | D 100 | P 60 | N 100 | Y 100 | F 99 | T 100 | N 100 | S 100 | D 99 | D 98 | A 43 | E 97 | T 98 | T 94 | I 88 | F 68 | H 30 | W 99 | Y 86 |
| OLFX30 (n=9) | N 100 | D 100 | A 44 | N 100 | Y 100 | F 100 | T 100 | N 100 | S 100 | D 100 | D 100 | L 44 | E 100 | T 100 | T 100 | I 100 | F 67 | D 89 | W 100 | Y 100 |
| OLFX31 (n=58) | N 100 | D 100 | A 100 | N 100 | Y 100 | F 100 | T 100 | N 100 | T 53 | D 100 | D 100 | P 78 | E 100 | T 100 | T 98 | I 100 | F 100 | D 100 | W 100 | Y 79 |
| OLFX32 (n=4) | N 100 | D 100 | P 100 | N 100 | Y 100 | F 100 | T 100 | N 100 | S 100 | D 100 | D 100 | P 100 | E 100 | T 100 | M 100 | I 100 | F 75 | D 100 | W 100 | R 75 |
| OLFX33 (n=122) | N 100 | D 100 | P 99 | N 100 | Y 100 | F 100 | T 100 | N 100 | S 100 | D 100 | D 100 | P 95 | E 100 | T 77 | T 50 | I 100 | Y 89 | D 95 | W 100 | Y 99 |
| OLFX34 (n=793) | N 99 | D 100 | P 98 | N 100 | Y 100 | F 99 | T 99 | N 100 | S 99 | D 99 | D 100 | P 79 | E 98 | T 92 | T 99 | I 99 | F 73 | S 86 | W 100 | Y 46 |
| OLFX35 (n=8,931) | N 99 | D 99 | P 94 | N 99 | Y 99 | F 77 | T 97 | N 100 | S 98 | D 96 | D 98 | P 78 | E 98 | T 38 | P 53 | I 97 | Y 49 | D 84 | W 68 | Y 44 |
| **All OLFX (n=115,078)** | N 98.1 | D 98.5 | P 96.0 | N 99.3 | Y 99.3 | F 97.0 | T 98.6 | N 99.5 | S 92.6 | D 99.1 | D 98.9 | P 70.3 | E 96.8 | T 89.1 | T 90.7 | I 91.6 | F/Y 71.5 | E/D 63.3 | W 95.2 | Y 23.6 |

Basic (R/K/H); Acidic (D/E); Trp (W); Arom. (F/Y); Hydrophob. (L/I/V/M/A); Polar (N/Q/S/T); C/P/G; – (gap) / n.d.; Top AA < 40%

**Figure S9 | Class A GPCR motif divergence, consensus structural confidence, and 3D binding-pocket variability across OLFX1–OLFX35.**

**a,** Amino-acid conservation matrix across 20 diagnostic Ballesteros–Weinstein (BW) Class A G protein-coupled receptor (GPCR) positions (columns, where the first number indicates transmembrane helix TM1–TM7 or intracellular helix 8 and .50 denotes its most conserved reference residue). Columns are grouped into Conserved Class A scaffold (1.50, 2.50, 5.50, 7.49, 7.53, and 8.50), trans-core Polar wire (3.43, 5.58, and 6.41), intracellular Activation and DPE cap (3.49, the conserved Asp-Pro-Glu N-terminal cap of TM6 at 6.24–6.26, and 7.48, 7.50, and 7.52), and TM5–6 pocket (5.38, 5.39, 6.48, and 6.51). Rows span vertebrate GPR139 and GPR142, ancestral chondrichthyan GPR210A, GPR210B, and GPR210C, bony-vertebrate GPR210D separated by lineage (bichirs, sturgeon, lungfish, and amphibia), all 35 numbered OLFX subfamilies (OLFX1–OLFX35, with intact receptor counts $n$ from the 66 contiguous genomes), and pooled All OLFX ($n$ = 115,078 intact receptors). Each tile prints the modal single-letter amino acid (AA, or shared-chemistry pair such as F/Y or E/D) above its percentage conservation. Tile colors encode side-chain chemistry: blue, basic (R/K/H); red, acidic (D/E); teal, tryptophan (W); gold, other aromatic (F/Y); olive green, aliphatic hydrophobic (L/I/V/M/A); purple-slate, polar uncharged (N/Q/S/T); dark grey, cysteine, proline, or glycine (C/P/G); dashed border, highly polymorphic sites where no single residue reaches 40% (Top AA < 40%); – or n.d., alignment gap or not determined.

**b,** Consensus three-dimensional (3D) structure-prediction confidence across all 360 aligned OLFX consensus amino-acid (aa) positions, measured by ESMFold predicted local distance difference test (pLDDT) scores on a 0–100 scale (dashed horizontal lines mark 90 for very high confidence and 70 for confident regions). Vertical light-grey bands mark transmembrane helices TM1–TM7 and intracellular amphipathic helix H8 (with flexible extracellular loop 2, ECL2, labeled near positions 175–190), and crimson circles mark the 33 alignment positions lining the transmembrane 3D binding pocket (3D TM pocket). Inset statistics report median pLDDT across all TM residues (96.1), buried TM core (97.2), lipid-facing TM surfaces (96.4), and 3D TM pocket (89.8), together with the seven-helix anchor alpha-carbon (CA) root-mean-square deviation (RMSD = 1.85 Å) between ancestral catshark scanGpr210br1 (*Scyliorhinus canicula*) and crown seven-gill shark hperOlfx11r124 (*Heptranchias perlo*).

**c,** Three orthogonal projections (Front view at 0° and Side view at 90° parallel to the membrane plane with dashed extracellular and intracellular boundaries, plus Extracellular top-down looking directly into the ligand-binding cavity) of the consensus OLFX alpha-carbon 3D trace colored by sitewise alignment Shannon entropy $H$ (in bits, computed with a base-2 logarithm over the 20 standard amino acids across $n = 115,078$ intact receptors from 66 contiguous genomes; white-to-dark-red scale from 0 to 3.6 bits). Outlined circular nodes mark 3D binding-pocket alpha-carbons (key BW positions 1.36, 2.61, 3.32, 5.43, 6.51, and 7.35 are labeled in the top-down view), and the gold bar marks the conserved disulfide bond connecting C3.25 in TM3 to C45.50 in ECL2.

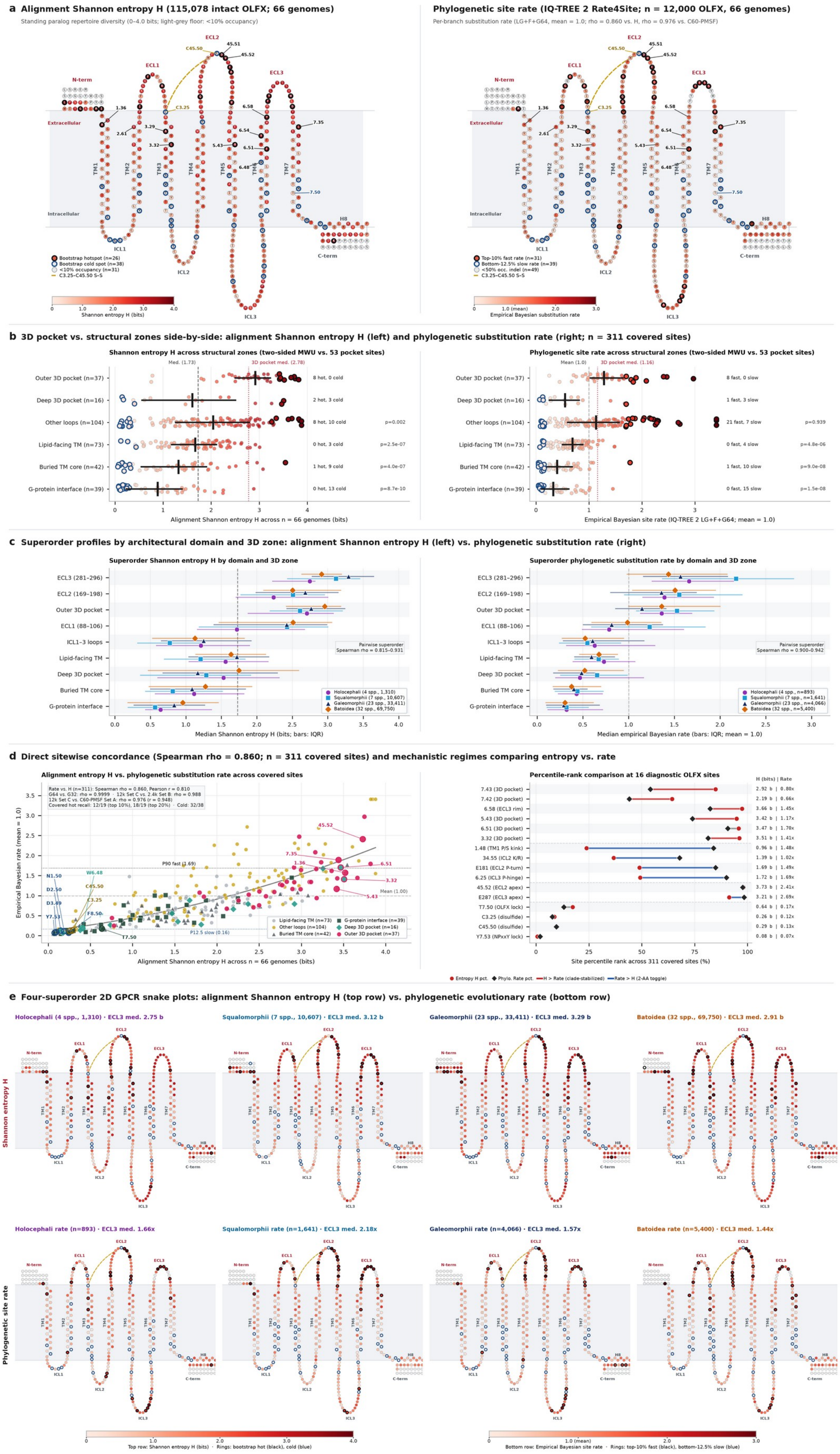


**Figure S10 | Side-by-side comparison of repertoire-wide alignment Shannon entropy and phylogenetic substitution rates across OLFX structural zones and superorders.**

**a,** Repertoire-wide 360-residue two-dimensional (2D) G protein-coupled receptor (GPCR) snake plots comparing standing paralog sequence diversity on the left against per-branch phylogenetic amino-acid substitution rate on the right. The left snake plots sitewise alignment Shannon entropy $H$ (0–4.0 bits) across all 115,078 intact OLFX receptors from the 66 contiguous genomes. The right snake plots empirical Bayesian site substitution rates (0–3.0× mean, normalized to a mean of 1.0) estimated using IQ-TREE 2 Rate4Site under the LG+F+G64 model (Le–Gascuel substitution matrix, empirical frequencies, and 64 discrete gamma rate categories) on a balanced 12,000-tip OLFX phylogeny spanning all 66 genomes. Each snake traces the extracellular N-terminus (N-term, top left), transmembrane helices TM1–TM7 across the shaded membrane band, extracellular loops ECL1–ECL3, intracellular loops ICL1–ICL3, intracellular helix H8, and C-terminus (C-term, bottom right), with the conserved C3.25–C45.50 disulfide bridge (S–S) drawn as a dashed gold arc and key Ballesteros–Weinstein (BW) positions labeled. On the left snake, black rings mark 100-iteration species-bootstrap hypervariable hotspots ($n = 26$), blue rings mark conserved cold spots ($n = 38$), and light-grey circles mark positions with $< 10\%$ alignment occupancy ($n = 31$). On the right snake, black rings mark the top-10% fastest-evolving sites ($n = 31$), blue rings mark the bottom-12.5% slowest-evolving sites ($n = 39$), and light-grey circles mark indel-masked columns with $< 50\%$ occupancy (occ., $n = 49$, leaving $n = 311$ rate-covered sites).

**b,** Sitewise distributions across six mutually exclusive 3D structural zones ($n = 311$ rate-covered sites: Outer 3D pocket, Deep 3D pocket, Other loops, Lipid-facing TM, Buried TM core, and G-protein interface) for Shannon entropy $H$ (left) and phylogenetic substitution rate (right). Black vertical ticks and horizontal bars mark zone medians and interquartile ranges (IQR); grey vertical dashed lines mark the global median (1.73 bits) or mean (1.0), and crimson vertical dotted lines mark the combined 53-site 3D pocket median (2.78 bits for $H$; 1.16 for rate). Counts of hot or fast sites (black-ringed red circles), cold or slow sites (blue-ringed open circles), and two-sided Mann–Whitney $U$ (MWU) test $p$-values comparing each non-pocket zone against the 53 combined 3D pocket sites are printed at right.

**c,** Superorder-stratified medians (colored symbols) and IQR whiskers across nine architectural domains and 3D structural zones (consensus alignment residue ranges in parentheses) for Shannon entropy $H$ (left, across all intact receptors in Holocephali, Squalomorphii, Galeomorphii, and Batoidea) and phylogenetic substitution rate (right, across superorder-specific phylogenies), with pairwise superorder Spearman rank correlation ranges (Spearman rho) noted inset.

**d,** Left: sitewise scatter of alignment Shannon entropy $H$ versus empirical Bayesian substitution rate across all $n = 311$ covered sites (Spearman rho = 0.860, Pearson $r = 0.810$; solid grey linear-regression line), with points colored and shaped by the six 3D structural zones and horizontal dotted lines marking the 90th-percentile fast rate cutoff (P90 = 1.69) and 12.5th-percentile slow rate cutoff (P12.5 = 0.16). Inset correlations verify consistency across gamma rate discretizations (G64 versus G32) and tree sizes (comparing the 12,000-tip tree, labeled 12k Set C, against a 2,400-tip tree, labeled 2.4k Set B, and against the 745-tip C60-PMSF backbone, labeled C60-PMSF Set A). Right: site percentile-rank comparison across 16 diagnostic OLFX positions (red circles, entropy $H$ percentile; black diamonds, phylogenetic rate percentile; $H$ in bits and relative rate printed at right). Red leftward arrows ($H >$ Rate) highlight clade-stabilized positions that diverged early among subfamilies and subsequently stabilized within clades (such as deep-pocket positions 7.43, 7.42, and W6.48), whereas blue rightward arrows (Rate $> H$) highlight constrained two-amino-acid (2-AA) toggles that switch repeatedly along terminal branches between just two residues (such as the TM1 1.48 Pro/Ser kink, ICL2 34.55 Lys/Arg, and ICL3 6.25 Pro-hinge).

**e,** Four-superorder 2D GPCR snake plots comparing superorder alignment Shannon entropy $H$ in the top row (0–4.0 bits; black rings mark bootstrap hotspots and blue rings mark cold spots) against superorder phylogenetic substitution rate in the bottom row (0–3.0× superorder mean; black rings mark top-10% fast sites and blue rings mark bottom-12.5% slow sites), listing ECL3 median values in bits (b) or fold over mean rate (x) in each header.

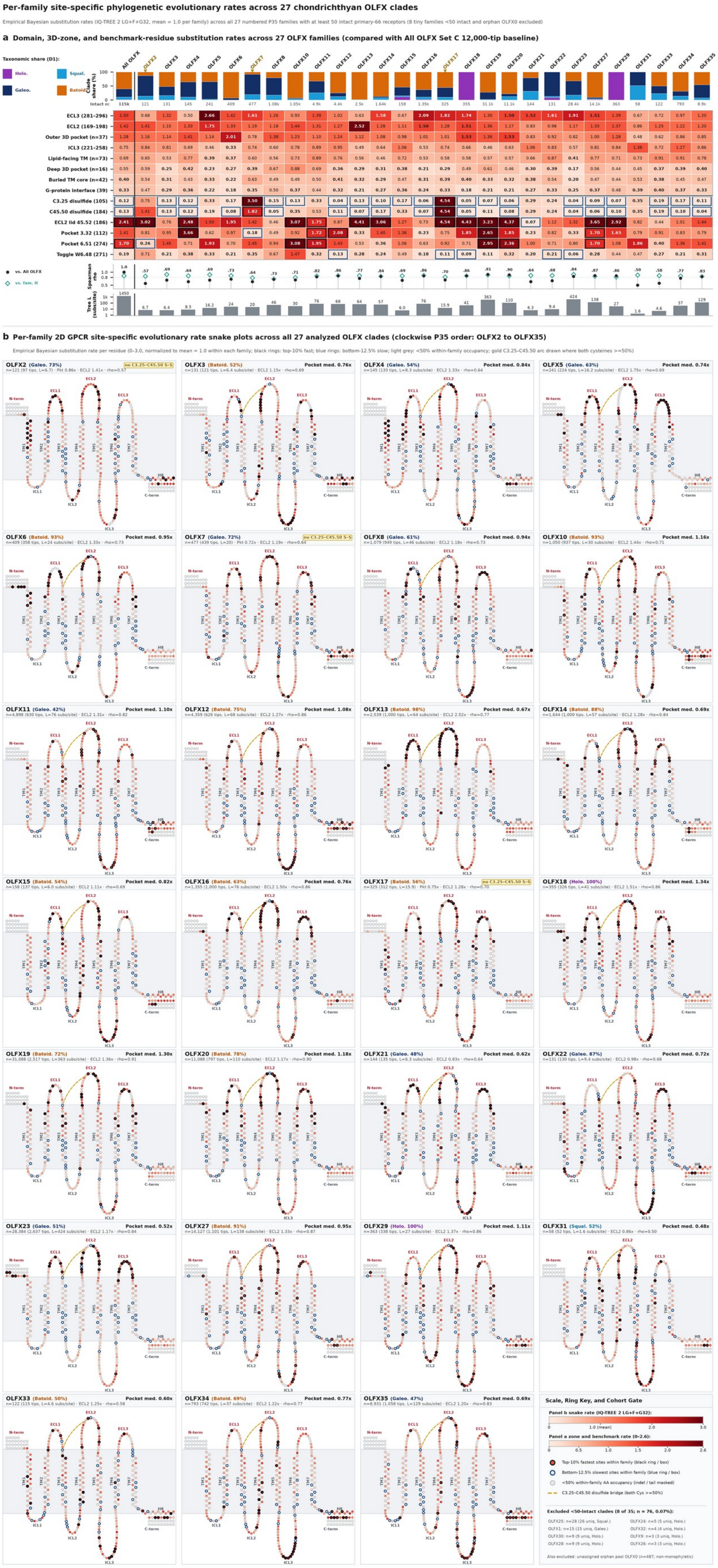



**Figure S11 | Per-subfamily site-specific phylogenetic evolutionary rates across 27 chondrichthyan OLFX clades.**

**a,** Domain, three-dimensional (3D) structural-zone, and benchmark-residue substitution-rate summary comparing the 12,000-tip repertoire baseline (All OLFX, left column; labeled Set C in the panel header) against all 27 numbered OLFX subfamilies (among OLFX1–OLFX35 in clockwise P35 phylogenetic order) with at least 50 intact receptors in the 66 contiguous reference genomes. Within each subfamily, empirical Bayesian per-residue substitution rates were estimated in IQ-TREE 2 under LG+F+G32 (Le–Gascuel substitution matrix, empirical frequencies, and 32 discrete gamma rate categories) and normalized to a within-subfamily mean of 1.0. Eight small subfamilies with fewer than 50 intact copies (OLFX1, OLFX9, OLFX24, OLFX25, OLFX26, OLFX28, OLFX30, and OLFX32; $n = 76$ receptors combined) and non-monophyletic unassigned OLFX0 ($n = 487$) were excluded from per-clade rate fitting and are listed in the bottom-right key. Top stacked bars ("Clade share %") show four-superorder taxonomic composition ("Taxonomic share (D1)" in the legend, where purple is Holo. for Holocephali, light blue is Squal. for Squalomorphii, dark navy is Galeo. for Galeomorphii, and orange is Batoid. for Batoidea) above total intact receptor counts ("Intact n"); downward gold triangles mark the three subfamilies (OLFX2, OLFX7, and OLFX17) that independently lost the canonical C3.25–C45.50 disulfide bond (< 50% cysteine conservation). The 14-row heatmap (0–2.6× white-to-dark-red scale) displays median substitution rates across eight architectural domains and 3D zones (extracellular loops ECL3 and ECL2, Outer 3D pocket, intracellular loop ICL3, Lipid-facing transmembrane helices, Deep 3D pocket, Buried TM core, and G-protein interface) and six single-residue benchmarks (consensus alignment column in parentheses and Ballesteros–Weinstein designations). Black and blue outlines on single-residue cells mark top-10% fastest and bottom-12.5% slowest positions within that subfamily. Bottom tracks plot sitewise Spearman rank correlation (Spearman rho) comparing each subfamily's rate profile against All OLFX rates (solid black circles) and against within-subfamily Shannon entropy $H$ (vs. fam. $H$, open teal diamonds), above total maximum-likelihood tree length (Tree $L$, in amino-acid substitutions per site, subs/site).

**b,** Twenty-seven 360-residue two-dimensional (2D) G protein-coupled receptor (GPCR) site-specific evolutionary rate snake plots (OLFX2 through OLFX35, 0–3.0× within-subfamily mean rate; TM1–TM7, transmembrane helices; ECL1–ECL3, extracellular loops; ICL1–ICL3, intracellular loops; H8, intracellular helix 8; N-term and C-term, termini). Sub-headers list the dominant superorder share, intact receptor count $n$, non-redundant tree tip count (uniq. in the bottom-right key) and tree length $L$, ECL2 and 3D pocket (Pkt / Pocket med.) median rates, Spearman rho versus All OLFX, and yellow badges ("no C3.25–C45.50 S–S") on the three disulfide-loss subfamilies. Black rings denote top-10% fastest sites within the subfamily, blue rings denote bottom-12.5% slowest sites, light-grey circles denote < 50% within-subfamily amino-acid (AA) occupancy (indel or terminal tail masked), and gold dashed arcs indicate retention of the C3.25–C45.50 disulfide bridge (both cysteines, Cys, ≥ 50%).

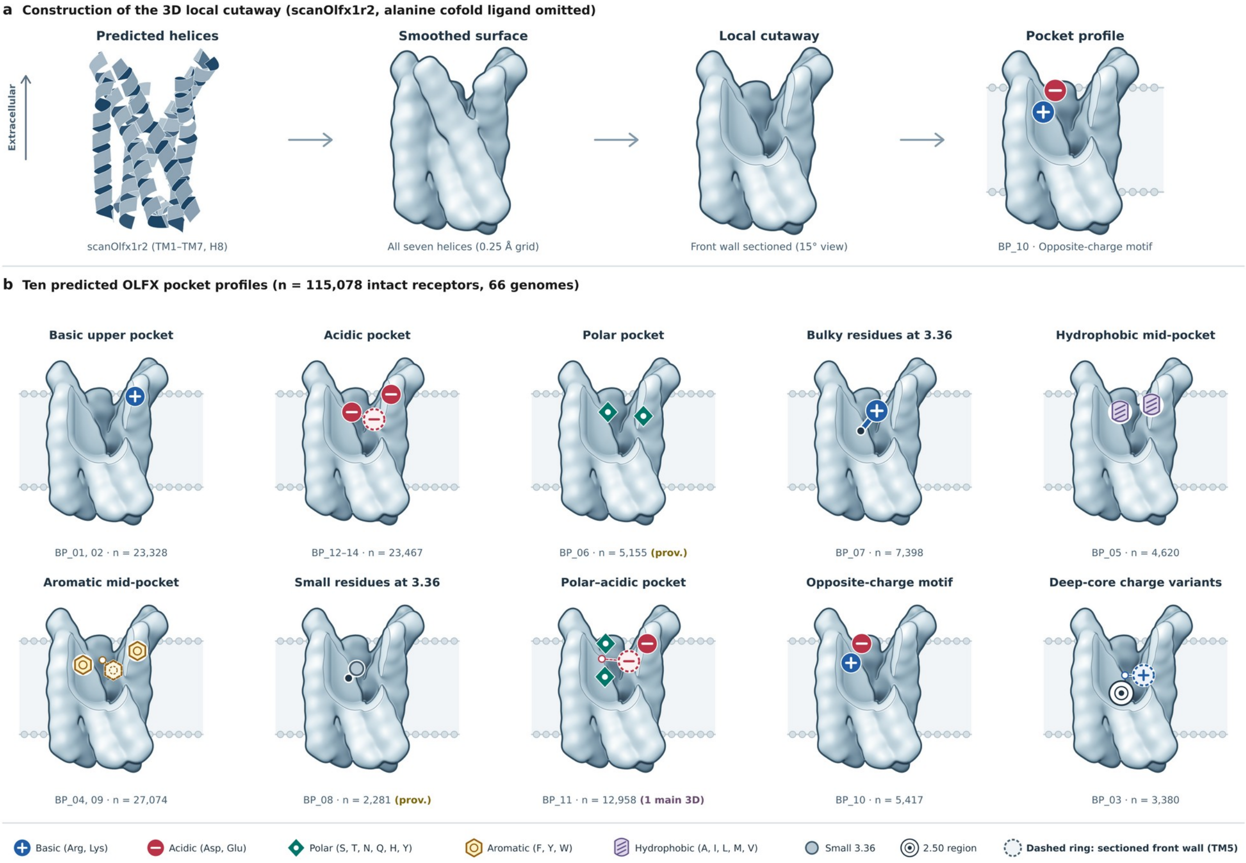


**Figure S12 | Construction of the 3D local cutaway and schematic overview of the ten predicted OLFX physicochemical pocket profiles.**

**a,** Four-step construction of the standardized three-dimensional (3D) local cutaway on the predicted seven-transmembrane-helix bundle (TM1–TM7 plus intracellular helix H8; extracellular face oriented upward) of catshark receptor scanOlfx1r2 (*Scyliorhinus canicula*, OLFX1, assigned to binding-pocket cluster BP_10; AlphaFold 3 structure co-folded with L-alanine, shown with the ligand omitted after rigid alignment onto the 35-structure consensus pocket coordinate frame). From left to right: (1) "Predicted helices" ribbon representation, (2) "Smoothed surface" meshed on a 0.25 Å grid from a Gaussian atomic density envelope, (3) "Local cutaway" created by a 15° foreground window cut through the front TM5 wall to expose the central binding cavity without deleting an entire helix, and (4) "Pocket profile" schematic placing standardized chemical-property markers inside the membrane-embedded cutaway (illustrated for BP_10, Opposite-charge motif).

**b,** Schematic overview of the ten predicted OLFX physicochemical binding-pocket profiles summarizing 14 species-equal-weighted clustering partitions (BP_01–BP_14, printed beneath each receptor alongside its intact receptor count $n$ across the 66 contiguous reference genomes, $n$ = 115,078 intact receptors total). All ten panels use the identical smoothed scanOlfx1r2 cutaway surface, lighting, camera angle, and grey lipid-bilayer backdrop so visual differences reflect solely characteristic sequence-derived side-chain enrichments mapped onto aligned 3D pocket coordinates (referenced where applicable by Ballesteros–Weinstein numbering, such as TM3 position 3.36 and deep-core TM2 position 2.50). Beneath the panels, prov. on Polar pocket (BP_06) and Small residues at 3.36 (BP_08) marks provisional cluster boundaries with lower stability across alternate random clustering seeds, and "1 main 3D" on Polar–acidic pocket (BP_11) notes that a single representative receptor from this profile was included in the primary 92-receptor 3D co-folding panel. In the bottom symbol key, blue circles with + denote basic side chains (Arg, arginine; Lys, lysine), red circles with − denote acidic side chains (Asp, aspartate; Glu, glutamate), teal diamonds denote polar uncharged side chains (S, T, N, Q, H, Y: serine, threonine, asparagine, glutamine, histidine, tyrosine), gold benzene hexagons denote aromatic side chains (F, Y, W: phenylalanine, tyrosine, tryptophan), purple striped hexagons denote aliphatic hydrophobic side chains (A, I, L, M, V: alanine, isoleucine, leucine, methionine, valine), the small grey circle on a short stem denotes small side chains (Ala, Ser, Gly) at position 3.36 (contrasted with the longer stem for bulky Arg at 3.36 in BP_07), the concentric target marks the deep core around position 2.50, and dashed outer rings mark major defining enrichments located on the sectioned front TM5 wall (connected by a thin dashed leader to their exact alpha-carbon position where offset for clarity). Symbol count indicates spatial location of defining features rather than numerical stoichiometry, and the foreground cut is illustrative rather than a physical cavity boundary.

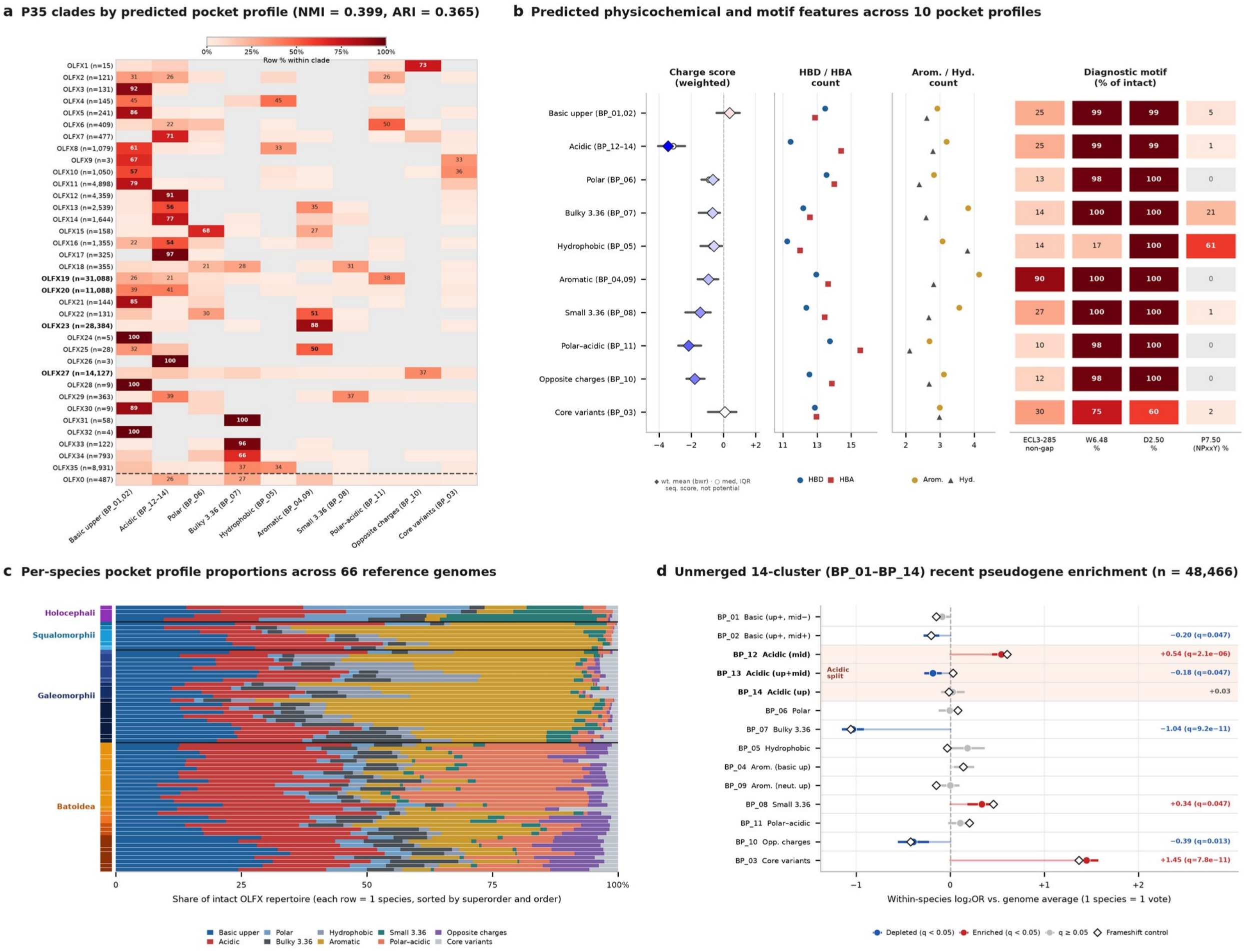



**Figure S13 | Correspondence of OLFX1–OLFX35 subfamilies with predicted pocket profiles, physicochemical summaries, 66-species repertoires, and 14-cluster pseudogene turnover.**

**a,** Row-normalized percentage heatmap (0–100% white-to-red scale; integer percentages printed for cells ≥ 20%) showing the distribution of each of the 35 phylogenetic OLFX subfamilies (OLFX1–OLFX35 in clockwise P35 order, plus unassigned OLFX0 below the dashed line; intact receptor counts $n$ across the 66 contiguous genomes listed at left, with the four largest subfamilies in bold) across the ten predicted physicochemical binding-pocket profiles (constituent BP_01–BP_14 cluster codes in parentheses). Header metrics report overall correspondence between the 35 phylogenetic subfamilies and 10 physicochemical pocket profiles by normalized mutual information (NMI = 0.399) and adjusted Rand index (ARI = 0.365).

**b,** Sequence-derived physicochemical properties and diagnostic motif frequencies across the ten pocket profiles ($n$ = 115,078 intact receptors). From left to right: (1) "Charge score (weighted)" plots the species-equal-weighted net pocket formal-charge score ("wt. mean (bwr)", filled diamonds colored on a blue-white-red diverging scale from negative to positive, representing sequence-derived side-chain charge balance rather than continuum electrostatic potential) overlaid on unweighted receptor medians and interquartile ranges (med, IQR; open circles and horizontal whiskers); (2) "HBD / HBA count" plots mean pocket hydrogen-bond donor (HBD, blue circles) and hydrogen-bond acceptor (HBA, crimson squares) side-chain counts; (3) "Arom. / Hyd. count" plots mean pocket aromatic (Arom., gold circles) and aliphatic hydrophobic (Hyd., dark triangles) residue counts; and (4) "Diagnostic motif (% of intact)" reports the percentage of intact receptors in each profile carrying a non-gap residue at extracellular loop 3 reference alignment column 285 (ECL3-285 non-gap), pocket-floor tryptophan W6.48, transmembrane-core aspartate D2.50, and canonical Class A NPxxY-motif proline P7.50 in transmembrane helix 7 (in Ballesteros–Weinstein GPCR numbering; most OLFX receptors carry threonine T7.50 forming an NTxxY motif, whereas Hydrophobic mid-pocket BP_05 reaches 61% P7.50).

**c,** Per-species pocket-profile repertoire proportions (0–100% stacked horizontal bars) across all 66 contiguous reference genomes (each row represents one species, ordered taxonomically by superorder and order along the left color strip: purple, Holocephali; light blue, Squalomorphii; dark navy, Galeomorphii; orange and brown shades, Batoidea orders).

**d,** Within-species recent-pseudogene enrichment across all 14 unmerged binding-pocket clusters (BP_01–BP_14, ordered to match the ten profiles, with up and mid in row labels denoting upper- and mid-pocket charge sub-partitions; $n = 48,466$ quality-controlled recent Tier 4a pseudogenes carrying one or two frameshifts or premature stop codons across the 66 genomes, projected onto the frozen intact cluster centers). The horizontal axis plots the species-equal-weighted mean base-2 logarithm of the within-species statistical odds ratio (labeled $\log_2 \mathrm{OR}$ on the axis, where OR here denotes odds ratio rather than odorant receptor; 1 species = 1 vote, with horizontal whiskers indicating ± 1 standard error) comparing each cluster's share of recent pseudogenes with its share of intact OLFX genes in the same genome (vertical dashed line at 0 marks genome-average turnover). Blue circles mark clusters significantly depleted of recent pseudogenes ($q < 0.05$, Benjamini–Hochberg false discovery rate from two-sided Wilcoxon signed-rank tests across 66 species), crimson circles mark clusters significantly enriched in recent pseudogenes ($q < 0.05$), grey circles mark neutral clusters ($q \geq 0.05$), and open white diamonds show frameshift-only controls ($n = 24,427$ pseudogenes lacking premature stop codons). The shaded pink band ("Acidic split") shows how separating the combined Acidic pocket (BP_12–14) resolves internal heterogeneity between pseudogene-enriched mid-acidic BP_12, mildly depleted BP_13, and neutral upper-acidic BP_14.

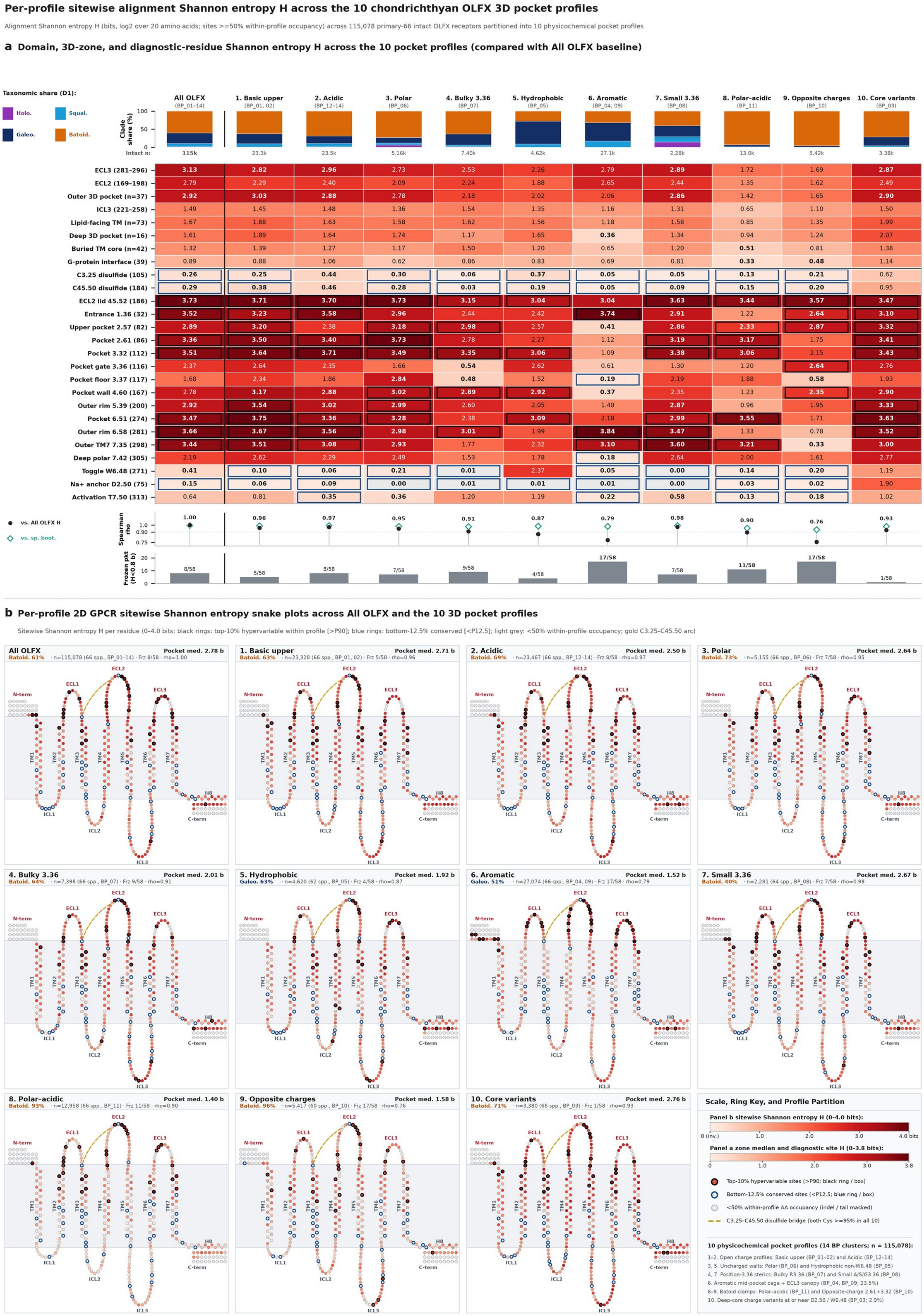


**Figure S14 | Per-profile sitewise alignment Shannon entropy across the ten chondrichthyan OLFX 3D pocket profiles.**

**a,** Eleven-column comparison of sitewise alignment Shannon entropy $H$ (in bits, computed with a base-2 logarithm over the 20 standard amino acids across positions with $\geq 50\%$ occupancy within a profile) across the pooled repertoire baseline (All OLFX, BP_01–14, $n$ = 115,078 intact receptors from 66 contiguous genomes) and each of the ten physicochemical three-dimensional (3D) binding-pocket profiles (1. Basic upper, BP_01, 02, through 10. Core variants, BP_03). Top stacked bars ("Clade share %") display four-superorder taxonomic composition ("Taxonomic share (D1)" in the legend, where purple is Holo. for Holocephali, light blue is Squal. for Squalomorphii, dark navy is Galeo. for Galeomorphii, and orange is Batoid. for Batoidea) above total intact receptor counts ("Intact n"). The 26-row heatmap (0–3.8 bits white-to-dark-red scale) reports median sitewise Shannon entropy $H$ across eight architectural domains and 3D structural zones (extracellular loops ECL3 and ECL2, Outer 3D pocket, intracellular loop ICL3, Lipid-facing transmembrane helices, Deep 3D pocket, Buried TM core, and G-protein interface) followed by 18 diagnostic disulfide, pocket-lining, and activation-switch positions (Ballesteros–Weinstein designation and consensus alignment column in parentheses, including allosteric sodium-pocket anchor Na+ anchor D2.50 at column 75 and toggle W6.48 at column 271). Black cell outlines mark top-10% hypervariable sites within each profile (> P90, above the 90th percentile), and blue cell outlines mark bottom-12.5% conserved sites (< P12.5, below the 12.5th percentile). Bottom tracks plot sitewise Spearman rank correlation (Spearman rho) comparing each profile's 360-site entropy vector against pooled All OLFX $H$ (solid black circles) and against a 100-iteration equal-species bootstrap entropy control (vs. sp. boot., open teal diamonds), above bars counting low-variability "frozen" 3D pocket positions ("Frozen pkt (H < 0.8 b)", number of positions with $H$ < 0.80 bits out of all 58 3D pocket sites).

**b,** Eleven 360-residue two-dimensional (2D) G protein-coupled receptor (GPCR) sitewise Shannon-entropy snake plots (All OLFX plus Profiles 1–10, 0–4.0 bits white-to-dark-red scale, where "0 (inv.)" on the colorbar denotes invariant residues; TM1–TM7, transmembrane helices; ECL1–ECL3, extracellular loops; ICL1–ICL3, intracellular loops; H8, intracellular helix 8; N-term and C-term, termini). Sub-headers list the dominant superorder share, intact receptor count $n$, represented species count out of 66 and BP cluster codes, frozen pocket-site count out of 58 (Frz /58), Spearman rho versus All OLFX, and median 3D pocket entropy ("Pocket med." in bits, b). Black rings mark top-10% hypervariable sites (> P90), blue rings mark bottom-12.5% conserved sites (< P12.5), light-grey circles mark < 50% within-profile amino-acid (AA) occupancy (indel or terminal tail masked), and gold dashed arcs indicate retention of the C3.25–C45.50 disulfide bridge (both cysteines, Cys, ≥ 95% in all 10 profiles; the bottom-right card summarizes the mapping between the 10 profiles and 14 BP clusters).

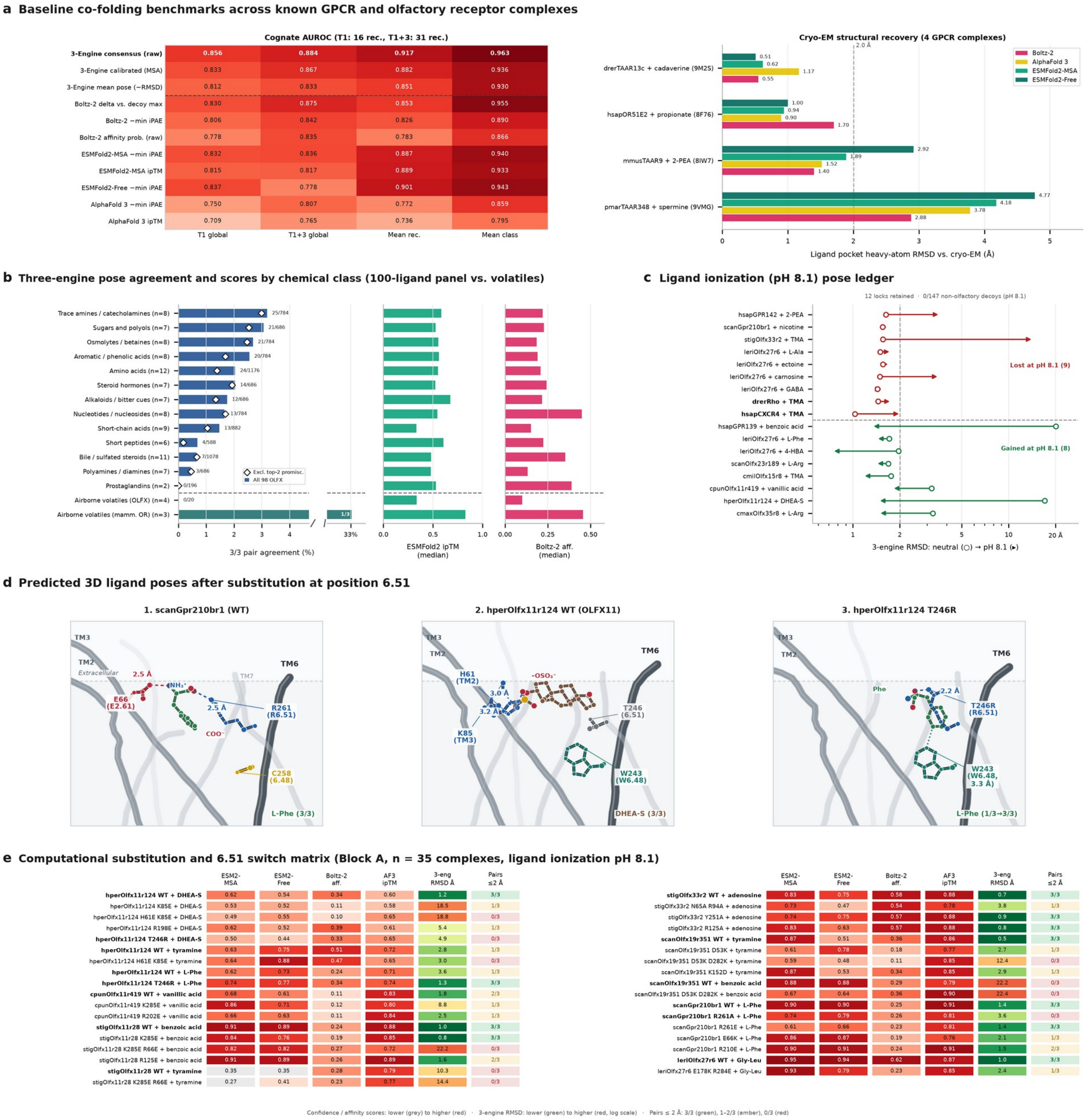

**a Baseline co-folding benchmarks across known GPCR and olfactory receptor complexes**

**Cognate AUROC (T1: 16 rec., T1+3: 31 rec.)**

| | T1 global | T1+3 global | Mean rec. | Mean class |
|---|---|---|---|---|
| **3-Engine consensus (raw)** | **0.856** | **0.884** | **0.917** | **0.963** |
| 3-Engine calibrated (MSA) | 0.833 | 0.867 | 0.882 | 0.936 |
| 3-Engine mean pose (−RMSD) | 0.812 | 0.833 | 0.851 | 0.930 |
| Boltz-2 delta vs. decoy max | 0.830 | 0.875 | 0.853 | 0.955 |
| Boltz-2 −min iPAE | 0.806 | 0.842 | 0.826 | 0.890 |
| Boltz-2 affinity prob. (raw) | 0.778 | 0.835 | 0.783 | 0.866 |
| ESMFold2-MSA −min iPAE | 0.832 | 0.836 | 0.887 | 0.940 |
| ESMFold2-MSA ipTM | 0.815 | 0.817 | 0.889 | 0.933 |
| ESMFold2-Free −min iPAE | 0.837 | 0.778 | 0.901 | 0.943 |
| AlphaFold 3 −min iPAE | 0.750 | 0.807 | 0.772 | 0.859 |
| AlphaFold 3 ipTM | 0.709 | 0.765 | 0.736 | 0.795 |



**e Computational substitution and 6.51 switch matrix (Block A, n = 35 complexes, ligand ionization pH 8.1)**

| | ESM2-MSA | ESM2-Free | Boltz-2 aff. | AF3 ipTM | 3-eng RMSD Å | Pairs ≤2 Å |
|---|---|---|---|---|---|---|
| **hperOlfx11r124 WT + DHEA-S** | 0.62 | 0.54 | 0.34 | 0.60 | 1.2 | **3/3** |
| hperOlfx11r124 K85E + DHEA-S | 0.53 | 0.52 | 0.11 | 0.58 | 18.5 | 1/3 |
| hperOlfx11r124 H61E K85E + DHEA-S | 0.49 | 0.55 | 0.10 | 0.65 | 18.8 | 0/3 |
| hperOlfx11r124 R198E + DHEA-S | 0.62 | 0.52 | 0.39 | 0.61 | 5.4 | 1/3 |
| **hperOlfx11r124 T246R + DHEA-S** | 0.50 | 0.44 | 0.33 | 0.65 | 4.9 | 0/3 |
| **hperOlfx11r124 WT + tyramine** | 0.63 | 0.75 | 0.51 | 0.72 | 2.8 | 1/3 |
| hperOlfx11r124 H61E K85E + tyramine | 0.64 | 0.88 | 0.47 | 0.65 | 3.0 | 0/3 |
| **hperOlfx11r124 WT + L-Phe** | 0.62 | 0.73 | 0.24 | 0.71 | 3.6 | 1/3 |
| **hperOlfx11r124 T246R + L-Phe** | 0.74 | 0.77 | 0.34 | 0.74 | 1.3 | **3/3** |
| **cpunOlfx11r419 WT + vanillic acid** | 0.68 | 0.61 | 0.11 | 0.83 | 1.8 | 2/3 |
| cpunOlfx11r419 K285E + vanillic acid | 0.86 | 0.71 | 0.12 | 0.80 | 8.8 | 1/3 |
| cpunOlfx11r419 R202E + vanillic acid | 0.66 | 0.63 | 0.11 | 0.84 | 2.5 | 1/3 |
| **stigOlfx11r28 WT + benzoic acid** | 0.91 | 0.89 | 0.24 | 0.88 | 1.0 | **3/3** |
| stigOlfx11r28 K285E + benzoic acid | 0.84 | 0.76 | 0.19 | 0.85 | 0.8 | **3/3** |
| stigOlfx11r28 K285E R66E + benzoic acid | 0.82 | 0.82 | 0.27 | 0.72 | 22.2 | 0/3 |
| stigOlfx11r28 R125E + benzoic acid | 0.91 | 0.89 | 0.26 | 0.89 | 1.6 | 2/3 |
| **stigOlfx11r28 WT + tyramine** | 0.35 | 0.35 | 0.28 | 0.79 | 10.3 | 0/3 |
| stigOlfx11r28 K285E R66E + tyramine | 0.27 | 0.41 | 0.23 | 0.77 | 14.4 | 0/3 |

| | ESM2-MSA | ESM2-Free | Boltz-2 aff. | AF3 ipTM | 3-eng RMSD Å | Pairs ≤2 Å |
|---|---|---|---|---|---|---|
| **stigOlfx33r2 WT + adenosine** | 0.83 | 0.75 | 0.58 | 0.88 | 0.7 | **3/3** |
| stigOlfx33r2 N65A R94A + adenosine | 0.73 | 0.47 | 0.54 | 0.78 | 3.8 | 1/3 |
| stigOlfx33r2 Y251A + adenosine | 0.74 | 0.75 | 0.57 | 0.88 | 0.9 | **3/3** |
| stigOlfx33r2 R125A + adenosine | 0.83 | 0.63 | 0.57 | 0.88 | 0.8 | **3/3** |
| **scanOlfx19r351 WT + tyramine** | 0.87 | 0.51 | 0.36 | 0.86 | 0.5 | **3/3** |
| scanOlfx19r351 D53K + tyramine | 0.61 | 0.78 | 0.18 | 0.77 | 2.7 | 1/3 |
| scanOlfx19r351 D53K D282K + tyramine | 0.59 | 0.48 | 0.11 | 0.85 | 12.4 | 0/3 |
| scanOlfx19r351 K152D + tyramine | 0.87 | 0.53 | 0.34 | 0.85 | 2.9 | 1/3 |
| **scanOlfx19r351 WT + benzoic acid** | 0.88 | 0.88 | 0.29 | 0.79 | 22.2 | 0/3 |
| scanOlfx19r351 D53K D282K + benzoic acid | 0.67 | 0.64 | 0.36 | 0.90 | 22.4 | 0/3 |
| **scanGpr210br1 WT + L-Phe** | 0.90 | 0.90 | 0.25 | 0.91 | 1.4 | **3/3** |
| **scanGpr210br1 R261A + L-Phe** | 0.74 | 0.79 | 0.26 | 0.81 | 3.6 | 0/3 |
| scanGpr210br1 R261E + L-Phe | 0.61 | 0.66 | 0.23 | 0.81 | 1.4 | **3/3** |
| scanGpr210br1 E66K + L-Phe | 0.86 | 0.87 | 0.19 | 0.76 | 2.1 | 1/3 |
| scanGpr210br1 R210E + L-Phe | 0.90 | 0.91 | 0.24 | 0.91 | 1.5 | 2/3 |
| **leriOlfx27r6 WT + Gly-Leu** | 0.95 | 0.94 | 0.62 | 0.87 | 1.0 | **3/3** |
| leriOlfx27r6 E178K R284E + Gly-Leu | 0.93 | 0.79 | 0.23 | 0.85 | 2.4 | 1/3 |

Confidence / affinity scores: lower (grey) to higher (red) · 3-engine RMSD: lower (green) to higher (red, log scale) · Pairs ≤ 2 Å: 3/3 (green), 1–2/3 (amber), 0/3 (red)

**Figure S15 | Baseline GPCR co-folding benchmarks, marine-metabolite chemical-class pose agreement, pH 8.1 ligand-ionization ledger, and position-6.51 computational substitution matrix.**

**a,** Positive- and negative-control co-folding benchmarks across experimentally characterized G protein-coupled receptor (GPCR) and olfactory receptor complexes comparing three structure-prediction methods: Boltz-2, AlphaFold 3 (AF3), and ESMFold2 run either with multiple sequence alignments (ESMFold2-MSA) or from single sequences (ESMFold2-Free). Left ("Cognate AUROC"): area under the receiver operating characteristic curve (AUROC) for distinguishing verified cognate agonists from non-cognate decoy ligands across 1,888 benchmark complexes. Three multi-engine consensus scores appear above the horizontal dashed line and eight single-engine scores appear below, where −RMSD is the negated mean pairwise three-engine ligand heavy-atom pocket root-mean-square deviation, Boltz-2 delta vs. decoy max is the Boltz-2 score margin over the highest-scoring negative-control decoy, −min iPAE is the negated minimum interface predicted aligned error, affinity prob. (raw) is the raw Boltz-2 predicted binding probability, and ipTM is the interface predicted template modeling score. Columns evaluate T1 global (pooled AUROC across Benchmark Set T1: 16 rec., 16 experimentally deorphanized vertebrate olfactory and chemosensory receptors), T1+3 global (pooled AUROC across 31 rec., adding 15 non-olfactory GPCR cognate and decoy control receptors), Mean rec. (unweighted mean per-receptor AUROC across the 16 T1 receptors), and Mean class (mean chemical-class AUROC across the 16 T1 receptors). Right ("Cryo-EM structural recovery"): predicted ligand heavy-atom pocket RMSD in ångströms (Å, vertical dashed line at 2.0 Å) relative to four experimental cryogenic electron microscopy (cryo-EM) structures (Protein Data Bank accession codes in parentheses): zebrafish trace amine-associated receptor drerTAAR13c with cadaverine (9M2S; *Danio rerio*), human odorant receptor hsapOR51E2 with propionate (8F76; *Homo sapiens*), mouse mmusTAAR9 with 2-phenylethylamine (2-PEA, 8IW7; *Mus musculus*), and sea lamprey pmarTAAR348 with spermine (9VMG; *Petromyzon marinus*).

**b,** Three-engine pose agreement and median confidence and affinity scores across 13 water-soluble marine metabolite classes from the 100-ligand screening panel evaluated across 98 chondrichthyan receptors (92 crown OLFX receptors plus 6 ancestral GPR210 comparators, labeled "All 98 OLFX" in the legend; $n$ gives ligands per class). Below the horizontal dashed divider, results are compared against hydrophobic airborne odorant volatiles tested on OLFX ($n = 4$ ligands, 0/20 pairs) and on positive-control mammalian odorant receptors (mamm. OR, $n = 3$, 1/3 pairs, 33%, plotted across the broken horizontal axis). Left bars report the percentage and fraction of receptor-ligand pairs reaching strict 3/3 pairwise pose agreement (all three pairwise ligand heavy-atom RMSDs ≤ 2.0 Å among AlphaFold 3, Boltz-2, and ESMFold2-MSA), with open white diamonds showing agreement rates after excluding the two most broadly permissive receptors ("Excl. top-2 promisc."); middle green and right magenta bars report class-median ESMFold2-MSA ipTM and Boltz-2 affinity probability (Boltz-2 aff.).

**c,** Ligand-ionization (pH 8.1) transition ledger comparing mean pairwise three-engine ligand RMSD (Å, logarithmic horizontal axis; vertical dashed line at 2.0 Å) between neutral un-ionized ligand inputs (open circles) and physiological seawater/extracellular pH 8.1 formal ligand protonation states (arrowheads; pH 8.1 specifies the formal ionization state of the input ligand rather than explicit solvent or receptor side-chain acid-dissociation simulation). Of 21 three-engine ≤ 2.0 Å pose agreements ("locks") obtained with neutral inputs, 12 persist at pH 8.1 ("12 locks retained"), 9 shift above 2.0 Å ("Lost at pH 8.1 (9)", crimson arrows above the dashed divider), and 8 new ≤ 2.0 Å agreements emerge ("Gained at pH 8.1 (8)", green arrows below), whereas non-olfactory GPCR decoys (drerRho, zebrafish rhodopsin, and hsapCXCR4, human C-X-C chemokine receptor 4; bold rows) yield 0/147 three-engine agreements at pH 8.1.

Ligand and species-prefix abbreviations in **c**: 2-PEA, 2-phenylethylamine; 4-HBA, 4-hydroxybenzoic acid; DHEA-S, dehydroepiandrosterone sulfate; GABA, gamma-aminobutyric acid; L-Ala, L-alanine; L-Arg, L-arginine; L-Phe, L-phenylalanine; TMA, trimethylamine; cmax, *Cetorhinus maximus*; cmil, *Callorhinchus milii*; cpun, *Chiloscyllium punctatum*; drer, *Danio rerio*; hper, *Heptranchias perlo*; hsap, *Homo sapiens*; leri, *Leucoraja erinacea*; scan, *Scyliorhinus canicula*; stig, *Stegostoma tigrinum*.

**d,** Predicted three-dimensional (3D) ligand poses from ESMFold2-MSA viewed through transmembrane helices TM2, TM3, TM6, and TM7 (dashed horizontal line marks the extracellular membrane boundary; dashed colored segments report 3D interatomic distances in Å) comparing wild-type (WT) and point-substituted receptors at Ballesteros–Weinstein position 6.51: (1) wild-type ancestral catshark scanGpr210br1, where E66 (E2.61) and R261 (R6.51) above C258 (6.48) coordinate the ammonium ($-NH_3^+$) and carboxylate ($-COO^-$) groups of zwitterionic L-Phe at 2.5 Å (3/3 engine agreement); (2) wild-type seven-gill shark hperOlfx11r124 (OLFX11), which carries uncharged T246 at 6.51 above W243 (W6.48) and coordinates the sulfate ($-OSO_3^-$) group of DHEA-S against H61 on TM2 (3.0 Å) and K85 on TM3 (3.2 Å) (3/3 agreement); and (3) single-point revertant mutant hperOlfx11r124 T246R, in which restoring arginine at 6.51 recovers 2.2 Å carboxylate coordination and 3.3 Å aromatic stacking over W243 (W6.48) for L-Phe, shifting engine agreement from 1/3 to 3/3.

**e,** Computational point-substitution and position-6.51 switch matrix (labeled Block A, denoting the targeted validation set of $n = 35$ wild-type and *in silico* mutant receptor-ligand complexes modeled under pH 8.1 ligand ionization, including zwitterionic dipeptide Gly-Leu, glycyl-L-leucine, in little skate leriOlfx27r6; bold row labels mark reference wild-type baselines or 6.51-revertant pairs). Columns report ESMFold2-MSA ipTM (ESM2-MSA), ESMFold2-Free ipTM (ESM2-Free), Boltz-2 affinity probability (Boltz-2 aff.), and AlphaFold 3 ipTM (AF3 ipTM, shaded grey to red with increasing score), mean pairwise three-engine ligand heavy-atom RMSD (3-eng RMSD Å, shaded on a logarithmic green-to-red scale from tight agreement to divergence), and the number of engine pairs agreeing within ≤ 2.0 Å (Pairs ≤ 2 Å: 3/3 green, 1–2/3 amber, 0/3 red).
